# A structural atlas of catalytic-site organisation across the human papain fold

**DOI:** 10.64898/2026.12.16.773859

**Authors:** Ian Gibbs-Seymour

## Abstract

Human papain-fold proteins catalyse reactions ranging from peptide-bond hydrolysis to protein crosslinking and acyl transfer, yet how a common fold accommodates this functional diversity remains poorly understood. Here, we establish a structural atlas of the human papain fold to examine how catalytic and substrate-contacting residues are organised. Using AlphaFold models and all-against-all structural alignments, we compare 170 human papain-fold domains and assign 164 to 20 structural families. We find that the nucleophile occupies a largely conserved structural position. By contrast, the catalytic histidine occupies one of two backbone positions among the 121 domains in which its placement could be compared. Of these, 115 share one position and the six ATG4 and UFSP domains share the other.

Across 489 comparisons between the two groups, the histidine Cα atoms lie a median of 9.2 Å apart after superposition, yet the imidazole ring centres lie a median of only 2.45 Å apart. In the majority group, the residue immediately following the histidine occupies the gatekeeper position described for deubiquitinases and is aromatic in 85 of 115 domains.

ATG4 and UFSP carry a tryptophan at a second gatekeeper position. The deubiquitinase ZUP1, however, combines the majority histidine position with a tryptophan at this second position. We also show that experimentally active enzymes can fail geometric criteria applied to unliganded predictions. Together, our findings show that histidine placement and gatekeeper configuration can vary separately and that predicted geometry alone cannot establish catalytic inactivity.

## Introduction

The crystal structure of papain revealed two lobes separated by an active-site cleft (Drenth *et al*., 1968; Kamphuis *et al*., 1984). The nucleophilic cysteine lies at the N terminus of an α helix in the predominantly helical lobe, while the opposing β-sheet-containing lobe supplies the catalytic histidine (Kamphuis *et al*., 1984). An asparagine helps position the histidine, completing the canonical catalytic triad of papain (Storer and Ménard, 1994; Rawlings and Barrett, 2013).

The papain fold is shared by several MEROPS clans, which group sequence-defined peptidase families (Rawlings and Barrett, 1993; Rawlings *et al*., 2018). Papain, calpains and ubiquitin-specific peptidases belong to clan CA, Ulp1-like SUMO proteases to CE and DESI peptidases to CP (Barrett and Rawlings, 2001; Rawlings *et al*., 2018). Sequence-profile analyses linked transglutaminases to predicted microbial proteases (Makarova *et al*., 1999) and predicted cysteine protease activity in OTU proteins (Makarova *et al*., 2000), subsequently demonstrated for otubains (Balakirev *et al*., 2003). Related studies linked NlpC/P60 enzymes to papain-like peptidases, transglutaminases and arylamine N-acetyltransferases (Anantharaman and Aravind, 2003), predicted circular permutation in DESI proteins (Iyer *et al*., 2004) and identified transglutaminase-like domains in ciliary proteins (Zhang and Aravind, 2012). Combining remote homology searches with structural modelling, Ozhelvaci and Steczkiewicz (2023) catalogued 192 human papain-fold proteins.

In humans, cathepsins and calpains (Ono and Sorimachi, 2012; Turk *et al*., 2012) share the papain fold with the USP, UCH, OTU, Josephin, MINDY and ZUP1 (previously ZUFSP) families of cysteine-dependent deubiquitinases (Nijman *et al*., 2005; Komander *et al*., 2009; Abdul Rehman *et al*., 2016; Hermanns *et al*., 2018; Kwasna *et al*., 2018; Clague *et al*., 2019). Other deubiquitinases use a JAMM/MPN metalloprotease domain (Cope *et al*., 2002; Maytal-Kivity *et al*., 2002). Members of the SENP family process SUMO or NEDD8, while ATG4 proteases and UFSPs process ATG8-family proteins and UFM1, respectively (Mossessova and Lima, 2000; Sugawara *et al*., 2005; Kunz *et al*., 2018; Millrine *et al*., 2022). DESI1, originally characterised as a SUMO isopeptidase (Shin *et al*., 2012), was recently reported to exhibit deubiquitinase activity, although SUMO cleavage was not detected under the conditions examined (Kaisari *et al*., 2026). ACTMAP and vasohibins remove terminal residues from actin and α-tubulin, respectively (Li *et al*., 2019; Haahr *et al*., 2022). The fold also supports protein crosslinking by transglutaminases and acyl transfer by arylamine N-acetyltransferases and PLAAT/LRAT enzymes (Sinclair *et al*., 2000; Lorand and Graham, 2003; Golczak *et al*., 2015).

How reliably can catalytic activity be inferred from the identity and arrangement of active-site residues? Inactive enzyme homologues can retain non-catalytic functions (Pils and Schultz, 2004; Ribeiro *et al*., 2019). Several human deubiquitinase families include members with catalytic-site substitutions (Walden *et al*., 2018), and OTULINL, calpain-6 and erythrocyte protein 4.2 lack the canonical cysteine (Tonami *et al*., 2013; Ceccarelli *et al*., 2019; Sachslehner *et al*., 2024). Conversely, UFSP1, USP53 and USP54 are experimentally active despite their classification as inactive in a recent survey (Millrine *et al*., 2022; Ozhelvaci and Steczkiewicz, 2023; Wendrich *et al*., 2025). The contribution of the third catalytic residue varies among USPs (Keijzer *et al*., 2024), and substrate engagement can rearrange the catalytic site in USP7 and MINDY1/2 (Hu *et al*., 2002; Abdul Rehman *et al*., 2021).

In many deubiquitinases, an aromatic residue immediately following the catalytic histidine (His+1) has been described as a gatekeeper involved in recognition of the ubiquitin C terminus (Hermanns *et al*., 2020). Interestingly, ZUP1 lacks an aromatic residue at His+1, and a conserved tryptophan elsewhere in the fold has been proposed to fulfil an equivalent role (Hermanns *et al*., 2022). Despite its structural similarity to ATG4 and UFSP, ZUP1 also supplies its catalytic histidine from a different backbone position (Hermanns *et al*., 2018; Kwasna *et al*., 2018). We therefore asked whether histidine placement and gatekeeper configuration are coupled across the human papain fold.

How individual catalytic and substrate-contacting positions correspond across previously defined families (Ozhelvaci and Steczkiewicz, 2023) remains unclear. Large-scale structural comparisons have extended domain classification across proteomes (Barrio-Hernandez *et al*., 2023; Durairaj *et al*., 2023; Lau *et al*., 2024). AlphaFold models of nearly all human proteins (Jumper *et al*., 2021; Varadi *et al*., 2022; Bertoni *et al*., 2026) now allow us to compare these positions even between distant structural relatives (Holm, 2022; Holm *et al*., 2023).

Here, we establish a structural atlas by comparing 170 human papain-fold domains, assigning 164 to 20 structural families. Our search of the predicted human proteome reveals no additional members of the known groups under the criteria used here. The nucleophile occupies a largely conserved structural position. Among domains in which histidine placement could be compared, two distinct backbone positions bring the imidazole ring into a similar region of the catalytic cleft. ZUP1 combines the majority histidine position with a tryptophan at a second gatekeeper position shared with ATG4 and UFSP. Among the orthologues examined, the human nucleophile-position residues of CAPN6, EPB42 and OTULINL occur only in mammals. We also show that experimentally active enzymes can fail geometric criteria applied to unliganded predictions. Finally, C14orf28 (also called DORIP1), previously linked to USPs (Kilinc *et al*., 2023) and proposed to be a deubiquitinase (Ozhelvaci and Steczkiewicz, 2023), has USP-family architecture and corresponding catalytic residues, although its activity and substrate remain unknown. Together, our findings show that catalytic histidine placement and gatekeeper configuration can vary separately within the human papain fold and provide a structural framework for investigating the biochemical consequences of this variation.

## Results 1. The human papain fold

### A structural atlas of human papain-fold domains

To examine how catalytic sites are organised across the human papain fold, we assembled 170 catalytic domains from the 192 human proteins catalogued by Ozhelvaci and Steczkiewicz (2023) (Table S1). We assigned 164 domains to 20 structural families, grouped four as “other” and left ARMC3 and FBXO21 unassigned (Fig. 1, Fig. S1). The 22 omitted entries comprised 20 USP17-like paralogues, represented here by USP17L1, together with USP41 and CTSL3P.

**Figure 1.**
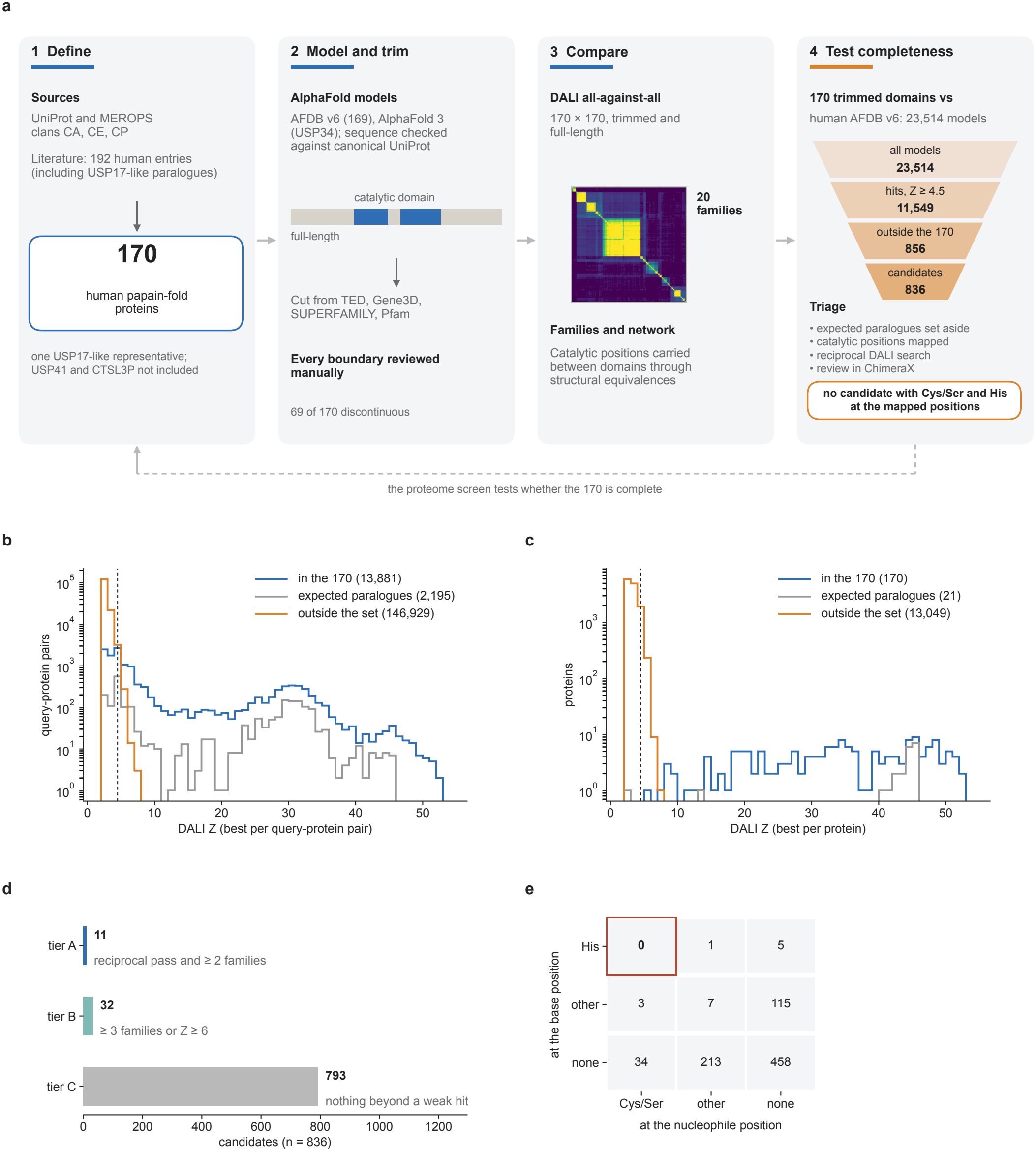
How the human papain-fold set was assembled and assessed. (a) (1) Candidates identified from UniProt, MEROPS clans CA, CE and CP, and Ozhelvaci and Steczkiewicz (2023) (192 human entries, including USP17-like paralogues) were curated to a set of 170 proteins, retaining one USP17-like representative and excluding USP41 and CTSL3P. (2) AlphaFold models (AFDB v6 for 169 proteins and AlphaFold 3 for USP34) were trimmed to their catalytic domains using TED, Gene3D, SUPERFAMILY and Pfam, with every boundary reviewed manually. Sixty-nine domains are discontinuous (Table S2). (3) All-against-all DALI comparisons were performed for the trimmed catalytic domains and for the full-length proteins. The trimmed-domain comparison gives 20 structural families, and catalytic positions were transferred between domains through the structural equivalences. The thumbnail shows trimmed-domain DALI Z-scores in the order used in Fig. 2, with the display capped at Z 30. (4) The 170 trimmed domains were searched against 23,514 models from the AFDB v6 human proteome. The search returned 188,468 hits at Z ≥ 2; the 11,549 at Z ≥ 4.5 cover 1,026 proteins, the 170 and 856 outside the curated set. These comprise 20 omitted USP17-like paralogues and 836 candidates. Candidates were prioritised by catalytic-position mapping and reciprocal structural searches, and the 11 highest-tier candidates were inspected individually. (b) Every query-protein pair (best Z; self hits excluded) and (c) one value per protein (its best Z over all queries), for proteins in the 170, expected paralogues (the omitted USP17-like entries and CTSL3P; USP41 has no model in the proteome set) and proteins outside the set; log scale; dashed line, Z 4.5. (d) Triage of the 836 candidates (criteria beside each bar); every tier A protein reached that tier on the reciprocal criterion alone. (e) Residues at the mapped nucleophile and base positions in the 836 candidates (outlined: Cys or Ser with His). None of the 836 candidates has both Cys or Ser at the mapped nucleophile position and His at the mapped base position; the highest Z any candidate reaches is 7.2 (MED18 against USP18), against 52.2 within the set. The 16 proteins outside the set that carry both residues are all USP17-like paralogues.

To compare the catalytic domains independently of differences in overall protein architecture, we defined their boundaries in the corresponding AlphaFold models. We inspected all 170 domains individually and trimmed each model to retain the catalytic domain, which comprised multiple non-contiguous sequence segments in 69 cases (Table S2).

We compared all pairs of trimmed domains using DALI. In the resulting UPGMA tree, each assigned family occupied a contiguous block, whereas the heterogeneous “other” category did not form a single block (Fig. 2, Figs S2, S3). As structural similarities informed some family assignments, clustering provided a check on the internal consistency of the classification. At Z ≥ 8, the precision and recall for identifying within-family pairs were 0.881 and 0.989, respectively. Raising the threshold to Z ≥ 10 increased precision to 0.968 and reduced recall to 0.970 (Fig. S4b).

**Figure 2.**
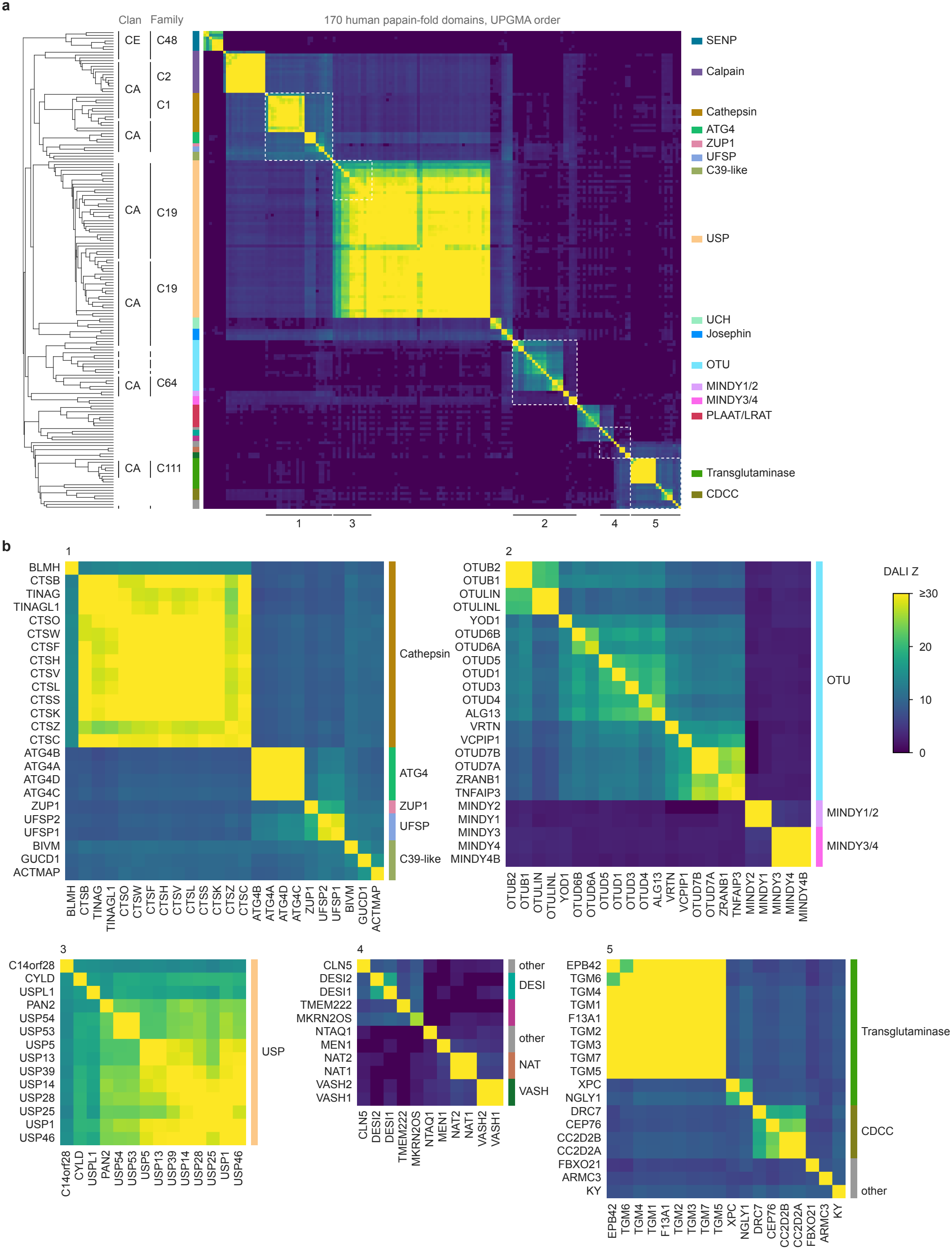
Structural similarity of the 170 human papain-fold domains. (a) Symmetrised DALI Z-scores from the all-against-all comparison of the trimmed catalytic domains, with the display capped at Z 30. Domains are ordered by UPGMA clustering of normalised structural similarity, and the resulting dendrogram is shown. The dendrogram represents structural similarity, not an inferred phylogeny. Brackets on the left indicate MEROPS clans and families where assigned. The coloured bar identifies structural families, most of which are named on the right; the remaining small families lie in region 4 of b. Dashed boxes, numbered below the matrix, mark the regions enlarged in b. (b) Five regions of the matrix with every domain named, using the same order and colour scale, and the structural families marked on the right: (1) the cathepsins with the ATG4, ZUP1, UFSP and C39-like families; (2) the OTU family with the two MINDY families; (3) C14orf28 and the 13 USP-family domains that follow it in the order, from the 56-member USP block; (4) CLN5, the DESI family, TMEM222 and MKRN2OS, NTAQ1, MEN1, and the NAT and VASH families; (5) the transglutaminase and CDCC families with FBXO21, ARMC3 and KY. The same matrix is shown over the full range of Z in Fig. S2 and as normalised similarity in Fig. S3.

### Full-length structural similarities can arise outside the catalytic domain

We next asked how closely structural similarities between full-length proteins reflected those between their catalytic domains. Similar proportions of pairs reached Z ≥ 8 in the trimmed and full-length comparisons (15.90% and 15.77%, respectively), and each assigned family remained grouped in both trees. However, 37.3% of pairwise scores changed by more than 0.5 Z units following trimming (Figs S5, S6).

Among the 4,812 pairs reaching Z ≥ 4.5 in either comparison, scores were generally higher after trimming, with mean and median differences (full-length minus trimmed) of −0.90 and −0.40 Z units, respectively. The effect of trimming varied between families, increasing mean within-family scores for calpains and USPs but decreasing them for transglutaminases and cathepsins. Several cross-family comparisons scored higher at full length. For example, full-length scores were higher by an average of 6.98 Z units for SENP with USP (6 pairs) and 6.56 for OTU with USP (51 pairs). We inspected the three strongest pairs in each of the six cross-family comparisons with the largest mean increases. Only 0 to 21% of the aligned residues in each protein lay within the catalytic domain, usually less than 10%. Thus, in these examples, regions outside the catalytic domains accounted for most of the structural similarity (Fig. S7).

Revising the boundaries of 31 domains changed the inclusion of 17 edges in the network at Z ≥ 8, without altering the membership of any connected component. Individual scores could nevertheless change substantially. Extending MINDY3 from 243 to 312 residues increased its similarity to MINDY4 from Z 31.0 to 38.5 and to MINDY4B from Z 27.9 to 34.9. Excluding comparisons affected by this revision, no pair at Z ≥ 5 changed by 0.5 Z units or more between the two DALI runs examined. Scores below approximately Z 4.5 varied between runs, and we therefore restricted subsequent analyses of residue equivalence to pairs at Z ≥ 4.5.

### Structural relationships between human papain-fold families

At Z ≥ 8, the 170 domains formed 11 connected components. The largest comprised all 56 USP domains, while the second contained 47 domains from eight structural families (Fig. 3).

**Figure 3.**
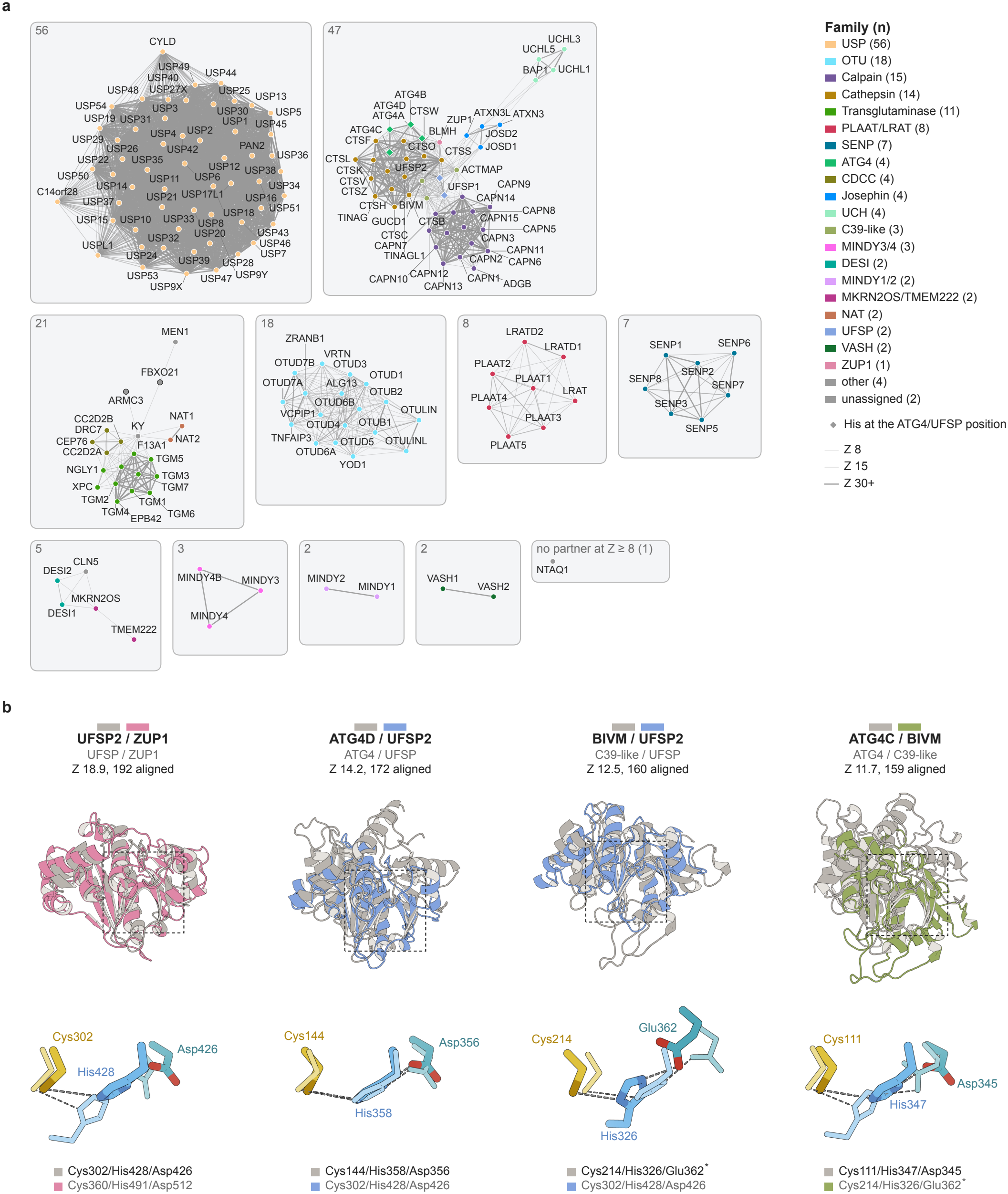
Structural network of the 170 domains at DALI Z ≥ 8, and the highest-scoring similarities between families. (a) Each node represents one trimmed catalytic domain and is coloured by structural family. Diamonds identify the ATG4 and UFSP domains, whose catalytic histidine occupies the alternative backbone position (Fig. 4). An edge connects each pair with a DALI Z-score at or above the threshold (2,284 pairs); edge thickness and shade indicate Z-score. Boxes enclose connected groups, with the number of members indicated. Groups are laid out separately, and distances between boxes have no structural meaning. Every protein is labelled; leader lines connect displaced labels to their nodes. Networks at Z ≥ 6 and Z ≥ 10 are shown in Figs S8 and S9. (b) For each pair of families within the 47-domain group of a, the highest-scoring domain pair was identified. The four highest-scoring pairs are shown in descending order of Z-score; the next four are shown in Fig. S11. Each column shows two domains superposed using their DALI structural equivalences and viewed in the first protein’s catalytic frame. Above, fold views show the first protein in grey and the second in its family colour, at a common scale. Below, catalytic-site views show the first protein’s residues in the position colours and the second protein’s residues paler and thinner, also at a common scale. In each column the first protein’s residues are named in the colours of their positions. Residues are listed as nucleophile/base/third, with the first protein above the second; * indicates a third residue assigned from model geometry only. A square before each line shows that protein’s colour. Dashes connect atom pairs within the triad-rule distances in the model: 4.2 Å between the nucleophile and histidine, and 3.2 Å between histidine and the third residue (Fig. 5). Each dash connects atoms within one structure and does not establish an observed hydrogen bond. Each dashed box is 24 Å across and centred on the first protein’s catalytic residues. Removing any single edge does not disconnect the 47-domain group. All structures are AlphaFold models.

To examine how these families were connected, we varied the threshold for linking domains. At Z ≥ 10, cathepsin, ATG4, UFSP, ZUP1, C39-like, Josephin and calpain domains formed a single component. The calpains were connected through a single comparison between BIVM and CAPN7 (Z 10.7). At Z ≥ 8, the UCH family joined this component, bringing its membership to 47 domains.

The C39-like, UFSP, ZUP1 and ATG4 domains remained connected at Z ≥ 10, Z ≥ 8 and Z ≥ 6. In contrast, OTU, SENP and the two MINDY families remained separate even at Z ≥ 6 (Figs 3, S4a, S8, S9). Human cysteine-dependent deubiquitinase families therefore occurred in several distinct structural components.

At Z ≥ 6, the components largely corresponded to the sequence clusters defined by Ozhelvaci and Steczkiewicz (2023) (Fig. S8). For example, OTU and SENP corresponded to clusters V and VI, respectively, while a single component contained 23 of the 24 human members of cluster III.

The principal difference concerned the USPs, which formed a separate sequence cluster (cluster IV). At Z ≥ 6, the 56 USP domains joined the 47-member component to form a group of 103 domains. Of the 316 connections, 188 linked USPs to ATG4, 124 to Josephin and four to calpains. Of the 224 possible ATG4 and USP pairs, 188 reached Z 6, 37 reached Z 7 and none reached Z 8 (maximum Z 7.8, Fig. S10). These connections describe structural similarity and do not establish evolutionary direction.

At the family level, BIVM, GUCD1 and ACTMAP formed a single C39-like structural family despite their previous assignment to three sequence groups. A relationship between the GUCD1 family and C39 peptidases was previously predicted by fold recognition (Ginalski and Zemojtel, 2004). Conversely, UFSP and ZUP1 shared a sequence group but were assigned to separate structural families.

### Structural similarities are enriched between specific families

Shuffling family labels among domains in 4,000 permutations revealed a non-random distribution of cross-family similarities (p = 2.5 × 10⁻⁴, the minimum attainable). After adjustment for each domain’s mean cross-family Z-score, 21 of the 94 family pairs represented by at least 20 domain pairs showed elevated similarity under the specified permutation model (Benjamini-Hochberg q < 0.05). Because some family boundaries were informed by the same comparisons, this analysis describes the organisation of the adopted classification and does not independently validate it.

At Z ≥ 8, the 47-member component contained 229 cross-family edges spanning 15 family pairs. Removing any single edge left the component connected (Fig. 3b, Fig. S11). By comparison, the strongest match between SENP and another family was SENP3 with ATXN3L at Z 2.7 (Fig. S12).

### Searching the predicted human proteome for additional papain-fold proteins

We searched 23,514 of the 23,586 models in the predicted human proteome with the 170 trimmed domains. The 11,549 hits at Z ≥ 4.5 corresponded to 1,026 proteins, comprising the 170 queries and 856 additional proteins. These included all 20 omitted USP17-like paralogues, leaving 836 candidates. USP41 had no model in this proteome set, while CTSL3P reached only Z 2.7 (Fig. 1).

None of the 836 candidates carried Cys or Ser at the mapped nucleophile position together with His at the mapped base position. The highest candidate score was Z 7.2 for MED18 against USP18. The USP17-like paralogues reached Z 45.5. Within the proteome search, the highest non-self score between atlas members was Z 52.2 for USP15 against USP4.

As several established papain-fold proteins lack canonical catalytic residues, we also assessed candidates by reciprocal structural searches. Of the 836 candidates, 11 were assigned to the highest tier, 32 to the second and 793 to the third. All 11 highest-tier candidates qualified through the reciprocal-search criterion alone. Inspection revealed no convincing papain fold, and each full-length candidate matched a protein outside the atlas more strongly than any atlas member (Table S3). Restricting the search to the aligned regions of eight candidates gave the same result in seven. The regional search for SPT20 was inconclusive, and its exclusion was based on the full-length comparison.

Three highest-tier candidates, GAREM1, THEMIS and THEMIS2, shared the CABIT architecture with GAREM2, a third-tier candidate. These four proteins aligned to one another at Z 10.8 to 26.7, while reaching at most Z 5.6 against any atlas member. In the three inspected candidates, the matches to atlas members involved different, non-overlapping regions and therefore failed to identify a common papain-like region within this architecture (Fig. S13).

Together, these searches identified no additional members of the known structural groups under the criteria used here. The failure to recover CTSL3P, a catalogued entry, illustrates the sensitivity limit of the search.

## Results 2. Alternative arrangements of catalytic and substrate-contacting residues across the human papain fold

### Mapping catalytic positions across the human papain fold

We asked whether catalytic residues occupied equivalent positions across the human papain fold. We transferred catalytic-position assignments between domains using DALI structural equivalences. Our geometric search recovered the UniProt-annotated histidine in all 144 annotated domains. In all 68 cases assessed, the third residue assigned within a domain agreed with that transferred from its highest-scoring structural partner.

We next asked how frequently similar arrangements occurred elsewhere within the same domains. We repeated the search from 5,475 Cys, Ser and Thr residues whose side-chain S or O atom lay at least 10 Å from that of the mapped nucleophile. We retained the same search radii (7.0 and 4.5 Å), residue types and sequence-separation rule. Both distance cut-offs (4.2 Å between the nucleophile and histidine and 3.2 Å between the histidine and third residue) were met at 132 of 157 mapped Cys or Ser positions (84%) and 35 of 5,475 decoy positions (0.64%), representing an approximately 130-fold enrichment. The decoys were not matched for burial or secondary structure, and this geometry alone does not establish catalytic activity.

### Two backbone positions bring the catalytic histidine into a similar region of the catalytic cleft

The mapped nucleophile positions aligned in 4,276 of 4,302 comparisons at Z ≥ 4.5 between domains with an identified histidine. In the remaining 26 comparisons (13 Josephin with UCH pairs, 12 involving CAPN6 and one DESI1 with PLAAT1 pair), the positions were unpaired or one residue out of register. The corresponding Cα atoms lay 0.8 to 5.0 Å apart following superposition.

We observed a different pattern for the catalytic histidine. Among the 121 domains in which its placement could be compared, the histidine occupied two distinct backbone positions. In 115 domains from 10 families (class A), the histidines aligned in all 1,780 cross-family comparisons at Z ≥ 4.5. The six ATG4 and UFSP domains (class E) shared an alternative position, with histidine alignment in all eight comparisons between these families (Fig. 4, diamonds in Figs 3 and 5).

**Figure 4.**
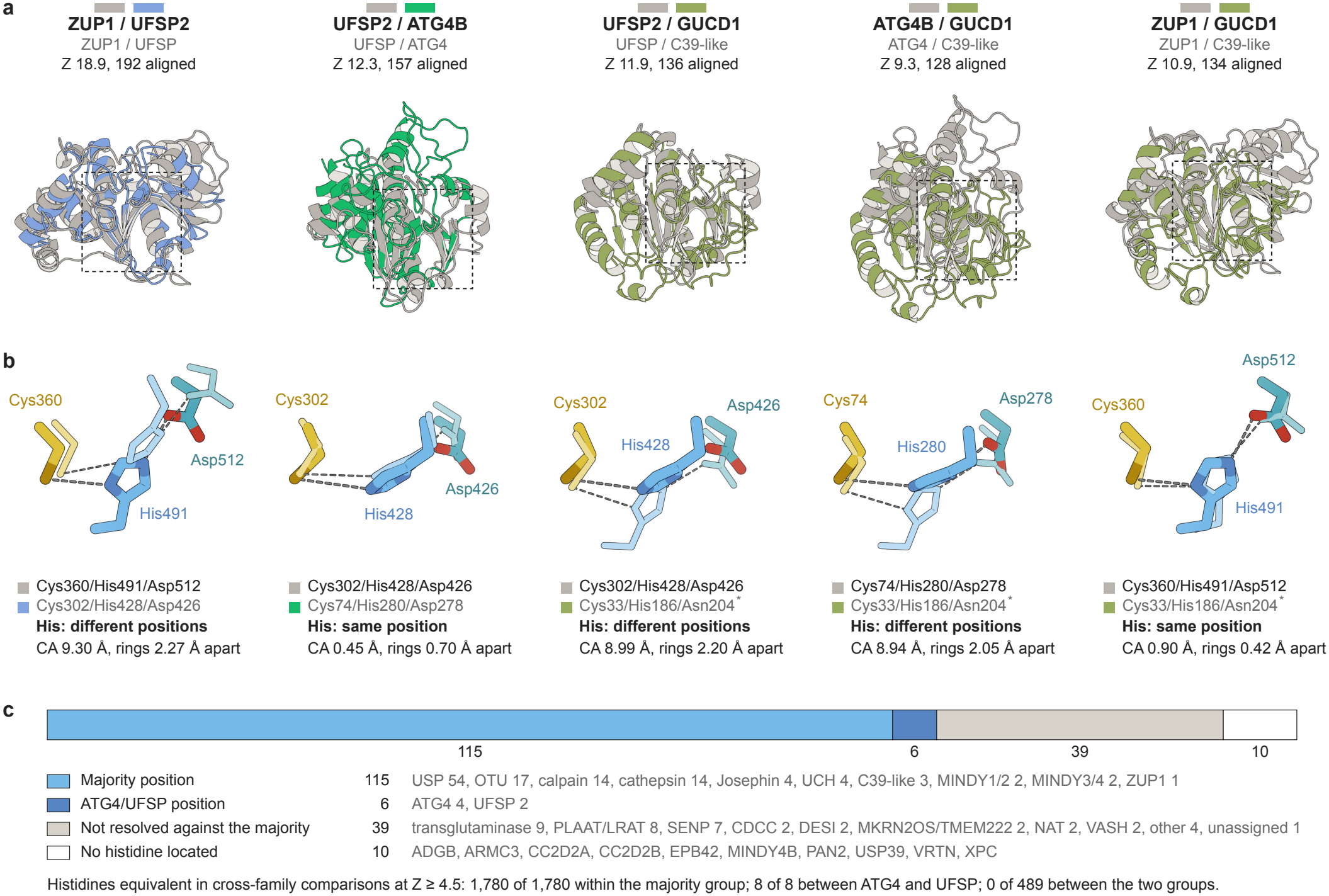
One fold, two backbone positions for the catalytic histidine. Five pairwise comparisons among ZUP1, UFSP2, ATG4B and GUCD1 are shown. Each pair is superposed using its DALI structural equivalences and viewed in the first protein’s catalytic frame. (a) Fold views show the first protein in grey and the second in its family colour. (b) Catalytic-site views show the first protein’s residues in the position colours and the second protein’s residues paler and thinner. The first protein’s residues are named in the colours of their positions. In ZUP1 with UFSP2, UFSP2 with GUCD1, and ATG4B with GUCD1, the histidines occupy non-equivalent backbone positions: their Cα atoms are separated by 8.94 to 9.30 Å after superposition, whereas their imidazole-ring centres are separated by 2.05 to 2.27 Å. In UFSP2 with ATG4B and ZUP1 with GUCD1, the histidine positions are equivalent, with Cα separations of 0.45 to 0.90 Å and ring-centre separations of 0.42 to 0.70 Å. The models present the imidazole ring in opposite orientations. In ZUP1 and GUCD1, the nucleophile faces ND1 and the third residue faces NE2; the arrangement is reversed in UFSP2 and ATG4B. Dashes connect the nucleophile to the nearer ring nitrogen when within 4.2 Å and the third residue to the other ring nitrogen when within 3.2 Å (the triad-rule distances of Fig. 5). In these models, nucleophile-to-histidine distances are 3.50 to 4.06 Å and histidine-to-third distances are 2.64 to 2.86 Å. Each dash connects atoms within one structure and does not establish an observed hydrogen bond. All fold views use the same scale. Residues are listed as nucleophile/base/third, with the first protein above the second; * indicates a third residue assigned from model geometry only. A square before each line shows that protein’s colour. Each dashed box is 24 Å across. (c) The 170 domains grouped by the backbone position of the catalytic histidine: 115 at the majority position, the six ATG4 and UFSP domains at the alternative position, 39 whose histidine position is not resolved against the majority group because no comparison with it reaches Z ≥ 4.5, and 10 in which no histidine was located. Numbers after family names are domains. Among cross-family comparisons at Z ≥ 4.5, the histidines are equivalent in all 1,780 pairs within the majority group and in all 8 pairs between ATG4 and UFSP, and in none of the 489 pairs between the two groups. All structures are AlphaFold models.

**Figure 5.**
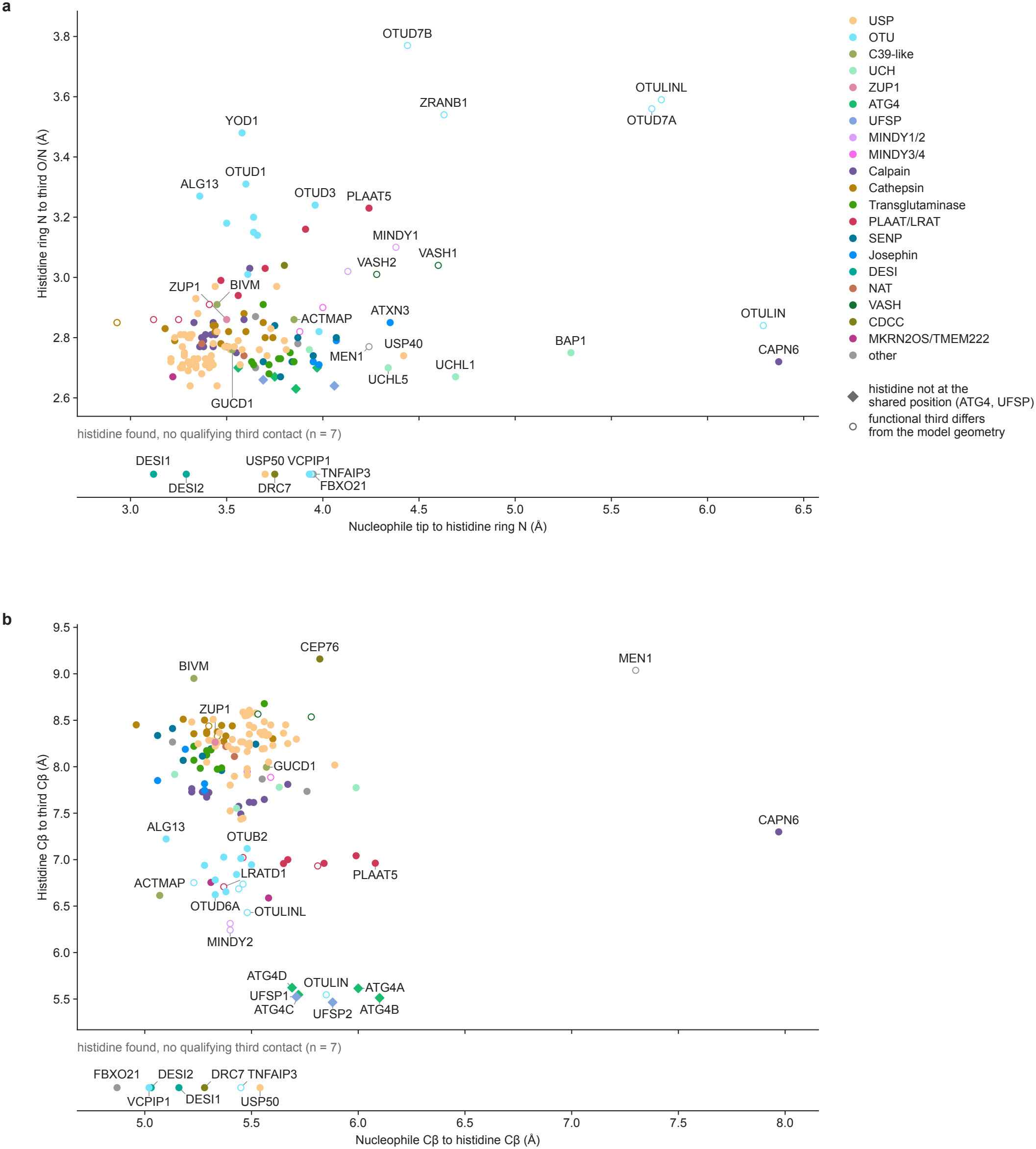
Catalytic triad geometry across the human papain fold. The figure includes the 160 domains in which a histidine was located relative to the mapped nucleophile position. In seven of them, no third-residue candidate met the search rules; these are shown in the strips. (a) Side-chain-tip distances: from the nucleophile tip to a histidine ring nitrogen, and from the other ring nitrogen to the third residue’s O or N atom. (b) Cβ-to-Cβ distances between the same three positions. Colours indicate structural families. Diamonds identify the six ATG4 and UFSP domains, whose histidine occupies the alternative backbone position. Open markers identify the 18 domains whose functional third (Table S1) differs from the third found in the model geometry, including dyads and thirds not established; these are shown one per row in Fig. S15. No domain is excluded on the basis of the plotted distance thresholds. In a, labels identify domains exceeding a nucleophile-to-histidine distance of 4.2 Å or a histidine-to-third distance of 3.2 Å, together with ZUP1 and the three C39-like domains. OTUD4 is unlabelled because its histidine-to-third distance rounds to 3.20 Å, although the unrounded distance marginally exceeds the 3.2 Å threshold. These thresholds are the design-acceptance criteria of Choi et al. (2026), used here to select labels and to draw the distance-based dashes in the site panels of the other figures. In b, labels identify domains with a histidine-to-third Cβ distance below 6.3 Å or above 9.0 Å, or a nucleophile-to-histidine Cβ distance above 6.5 Å, where they can be read clearly, together with ZUP1, the three C39-like domains, the six ATG4 and UFSP domains and a few members at the edge of the OTU and PLAAT/LRAT groups. Every domain in the strips is labelled. All measurements, including the Cβ-to-Cβ distances in b, are provided in Table S1. Thirteen domains not classified as inactive under the adopted annotation scheme exceed the 4.2 Å nucleophile-to-histidine threshold, including enzymes with experimentally demonstrated activity. Failure to meet these criteria in an unliganded prediction therefore does not establish catalytic inactivity. All structures are AlphaFold models.

As we defined the groups by connected components of histidine equivalence, the absence of histidine alignment in all 489 between-group comparisons followed from their definition. We therefore examined the spatial relationship between the histidines following superposition. Although the histidine Cα atoms were separated by 6.6 to 10.8 Å (median 9.2 Å), the imidazole ring centres were separated by a median of only 2.45 Å and a maximum of 4.0 Å. As USPs accounted for 269 of the 489 comparisons, we repeated the analysis excluding this family. Across the remaining 220 comparisons, the median separations between the histidine Cα atoms and imidazole ring centres were 8.9 and 2.2 Å, respectively.

We observed similar separations in seven comparisons of crystal structures of human ATG4B (PDB 2CY7) and mouse UFSP2 (PDB 3OQC, C294S) with AlphaFold models of USP22, CTSL, BIVM and ZUP1. The histidine Cα atoms lay 8.8 to 9.7 Å apart and the imidazole ring centres 1.9 to 3.0 Å apart (Methods).

A further 39 domains had no structural comparison with class A at Z ≥ 4.5, leaving their histidine placement relative to class A unresolved. Class B comprised 19 domains from transglutaminase, CDCC, NAT, VASH and four other groups. Their histidines aligned in 119 of 120 cross-family comparisons, the exception being MEN1 with VASH2 (Z 4.6). In class C, comprising 13 domains from PLAAT/LRAT, DESI, MKRN2OS/TMEM222 and one other group, the histidines aligned in all 41 comparisons. Class D comprised the seven SENP domains. Classes C and D are circularly permuted relative to the other groups, limiting the correspondence recoverable by alignments that preserve sequence order.

Histidine placement differed even between close structural neighbours. UFSP2 was ZUP1’s highest-scoring structural partner, and ZUP1 was UFSP2’s highest-scoring partner outside the UFSP family (Z 18.9). Their histidine Cα atoms lay 9.30 Å apart, yet their imidazole ring centres were only 2.27 Å apart. We observed similar separations for UFSP2 with GUCD1 (Z 11.9, 8.99 and 2.20 Å, respectively) and ATG4B with GUCD1 (Z 9.3, 8.94 and 2.05 Å). Where the histidines shared a backbone position, the Cα separations were 0.45 Å for UFSP2 with ATG4B (Z 12.3) and 0.90 Å for ZUP1 with GUCD1 (Z 10.9). The other two C39-like domains, BIVM and ACTMAP, also aligned to UFSP1 (Z 12.4 and 11.1) and ZUP1 (Z 11.3 and 11.1), respectively (Fig. 4).

Hermanns et al. (2018) identified the catalytic histidine of ZUP1 at the start of a β-strand, at a different position in the fold from that of UFSP and ATG4. Kwasna et al. (2018) observed that the ZUP1 catalytic centre resembles that of staphopain, a clan CA peptidase, rather than those of ATG4B, UFSP1 or UFSP2. Our comparisons extend this distinction to the C39-like domains and define its distribution across the alignable human papain-fold domains.

### The two histidine positions are generally associated with opposite orientations of the imidazole ring

Hermanns et al. (2018) described the catalytic site of ZUP1 as almost a mirror image of those of UFSP and ATG4. We therefore examined the orientation of the imidazole ring relative to the nucleophile in the AlphaFold models. In all six ATG4 and UFSP domains, the nucleophile faced NE2 and the geometric third residue faced ND1. In 108 of the 113 class A domains containing Cys or Ser at the nucleophile position, the nucleophile faced ND1.

Including domains with unresolved histidine placement, the nucleophile faced ND1 in 144 of 151 Cys- or Ser-containing domains outside ATG4 and UFSP. The nucleophile-to-ring distance exceeded 4.2 Å in six of the seven exceptions (MINDY1, VASH1, VASH2, OTUD7A, ZRANB1 and OTULIN, whose model resembles its autoinhibited conformation). In MINDY2, the distance was 4.13 Å (Fig. 4b, Fig. S14).

### Structural proximity to the catalytic histidine does not always identify the functional third residue

We identified a geometric third-residue candidate in 154 of 170 domains. In 153, the candidate lay adjacent to the histidine nitrogen opposite that facing the nucleophile, as required by the search rule (Methods). This arrangement therefore follows from the assignment procedure. USP39 has Ser513 at the mapped base position and could not be assessed by this criterion (Fig. 5, Fig. S15, Table S1).

Only in ATG4 and UFSP did the acidic third residue lie two positions before the catalytic histidine, as exemplified by ATG4B (Asp278 and His280) and UFSP2 (Asp426 and His428). Of the other 147 domains, 139 carried the candidate 2 to 57 residues after the histidine and six carried it 60 to 212 residues after the histidine (USP38, SENP7, MINDY3, USP40, USP1 and SENP6). OTULIN Asp336 and OTULINL Asn347 preceded the histidine by three residues. Asp336 holds the OTULIN histidine in its autoinhibited conformation (Results 4).

We next considered the 148 domains not reported inactive in the 2023 survey together with UFSP1, USP53 and USP54, for which experimental activity has been reported. In 146 of these 151 domains, we identified a geometric third-residue candidate within 4.5 Å of the histidine. The exceptions were DESI1, DESI2, TNFAIP3, VCPIP1 and DRC7 (Fig. 5).

However, proximity to the histidine did not invariably identify the residue implicated in catalysis. In TRABID (ZRANB1), our search identified Ser587, whereas Table S1 records Asp404 as the functional third residue assigned from the crystal structure. TRABID also lacks an acidic residue three positions before the nucleophile.

An Asp occupied this upstream position in 16 of the 18 OTU domains. UniProt annotates this residue as an active-site residue in 15 of these domains, with OTULINL (Asp136) the sole exception. In the models, it lay on the nucleophile-facing side of the histidine, 5.4 to 6.4 Å from the nucleophile-position side-chain tip. Its carboxylate lay 2.8 to 3.3 Å from the backbone amide immediately preceding the nucleophile position, consistent with hydrogen bonding. In 15 domains, it also contacted the side chain three residues after the nucleophile position (Arg or Lys in 11 and His in the four A20-subfamily members). YOD1 carried Thr at this position. Thus, this Asp lay adjacent to the loop whose backbone amides form the OTU oxyanion hole (Komander and Barford, 2008) and was not assigned as the geometric third residue (Figs S16, S17).

### The residue following the catalytic histidine occupies a common structural position in 115 domains

We next asked how histidine placement related to the aromatic gatekeeper described in deubiquitinases (Hermanns *et al*., 2020). In all 115 class A domains, structural transfer of the residue immediately following the catalytic histidine (His+1) at Z ≥ 4.5 recovered the partner’s own His+1. All available partners agreed (5 to 95 per domain). An aromatic residue occupied this position, which we term gatekeeper position 1, in 85 of 115 domains. A separate assignment based on side-chain-centroid proximity following superposition identified the same position in 112 domains, differing in CTSO, CTSS and UCHL1 (Fig. S18a).

By sequence alone, His+1 was aromatic in 93 of 99 domains from families that cleave ubiquitin or ubiquitin-like modifiers and in 12 of 61 domains from other families. The latter comprised eight PLAAT/LRAT acyltransferases, three C39-like domains (BIVM Tyr327, GUCD1 Phe187 and ACTMAP Trp235) and FBXO21 (Phe328). The six modifier-family exceptions were ATG4A, ATG4B and DESI1 (Thr), DESI2 and ZUP1 (Ser) and MINDY3 (Leu). We grouped DESI2 with DESI1, for which deubiquitinase activity has been reported (Kaisari *et al*., 2026), without assigning activity to DESI2 itself. All seven SENPs carried Trp at His+1, whereas transglutaminases carried Val in seven cases and Cys in two (Figs S18b, S19, S20). These descriptive counts concern residue identity at His+1, whose structural position varies across families.

As USPs accounted for 54 of the 99 domains, we also examined the 11 modifier families individually. Every member with a histidine carried an aromatic His+1 in seven families (USP, OTU, UCH, Josephin, MINDY1/2, SENP and UFSP). Half did in ATG4 and MINDY3/4, and none did in DESI or ZUP1 (Figs S19, S20).

We measured the distance from His+1 to the modifier’s P2 residue, immediately preceding P1 at the scissile bond, in 22 substrate-bound crystal structures representing 18 proteins. P2 was Gly in 20 structures containing ubiquitin, SUMO, NEDD8 or FUBI. In 19, His+1 was aromatic and lay 3.13 to 4.20 Å from P2. In ZUP1, Ser492 lay 5.18 Å away. The two remaining structures showed much greater separations. ATG4B Thr281 lay 12.32 Å from LC3 Phe119 (Satoo *et al*., 2009) and UFSP2 Tyr429 lay 11.52 Å from UFM1 Val92. We report the latter measurement from the C. elegans complex 5XDA (Tyr534) in human numbering (Fig. 6, Table S4).

**Figure 6.**
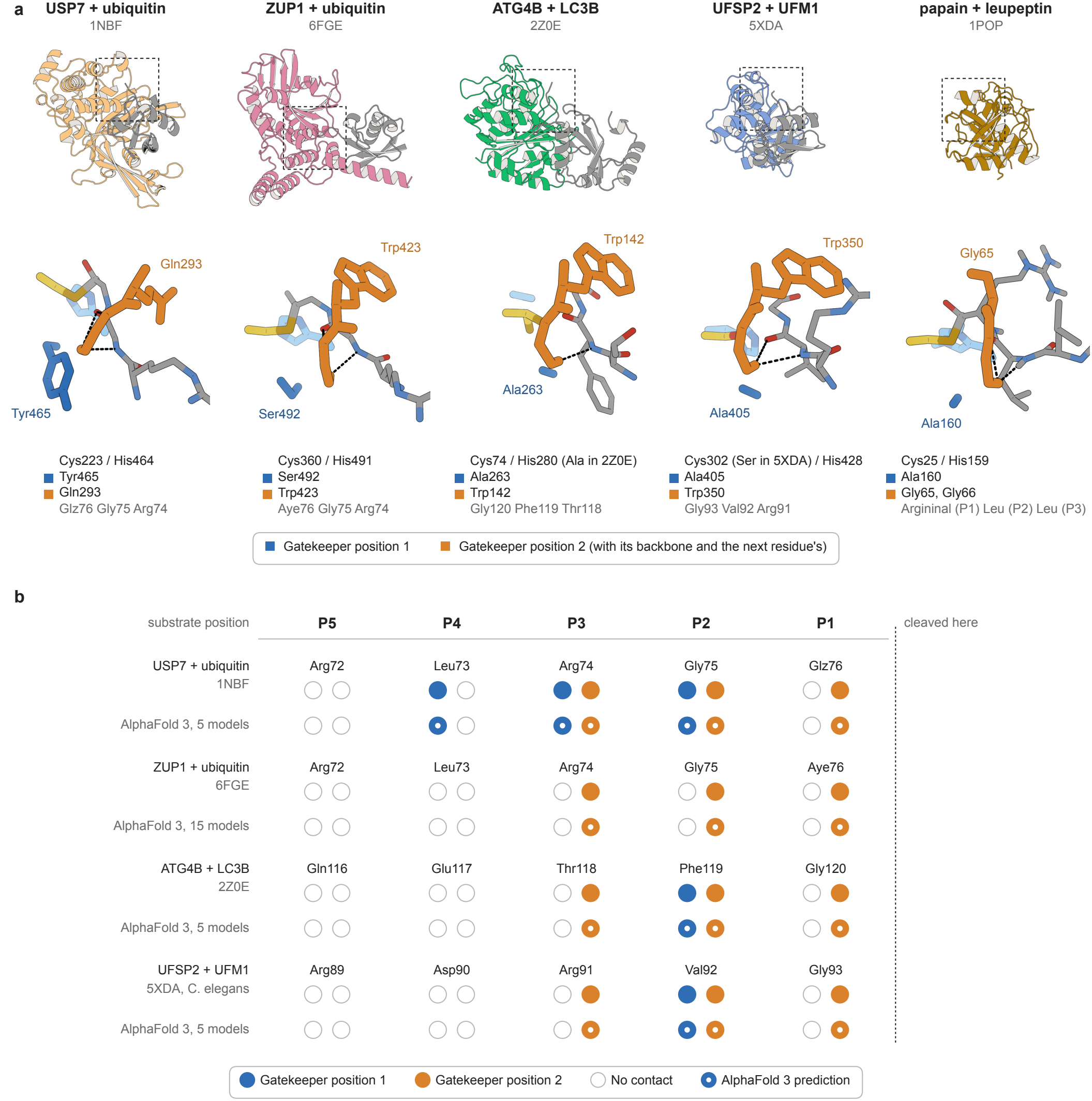
The two gatekeeper positions in substrate-bound structures. (a) Each column shows a protease with its substrate in the protease’s catalytic frame. All five fold views share one scale, and all catalytic-site views share another. The USP7 site view is turned 20° in the plane of the page so that it fits. Above, the enzyme is shown in its family colour and the substrate in mid grey. Papain, which is not one of the 170 human domains, is shown in the cathepsin colour. The dashed square marks the 24 Å catalytic region enlarged below. Below, the catalytic cysteine and histidine are shown in the position colours, gatekeeper position 1 in blue, and gatekeeper position 2 in orange. The backbone of gatekeeper position 2 and that of the following residue are also shown. The gatekeeper residues are named in the colours of their positions. Dashes connect N or O atoms of those two backbones to substrate N or O atoms within 3.5 Å; these are distance-based contacts. Gatekeeper position 1 is the residue immediately following the catalytic histidine in the 115 majority-position domains, corresponding to the aromatic gatekeeper described by Hermanns et al. (2020). In ATG4 and UFSP, its structural equivalent lies 18 to 24 residues before their own His+1 position; their His+1 residue lies approximately 10.3 Å from the nucleophile. Gatekeeper position 2 is shared by ATG4A Trp145, ATG4B Trp142, ATG4C Trp231, ATG4D Trp246, UFSP1 Trp90, UFSP2 Trp350 and ZUP1 Trp423. In papain, it is Gly65 of the Gly65-Gly66 pair. The Gly65 Cα lies 3.1 Å from the P2 carbonyl of leupeptin, and the Gly66 backbone forms contacts consistent with hydrogen bonds to the P2 leucine, at 2.78 and 3.05 Å. Enzyme coordinates are from the crystal structures, with human residue identities and numbering; deposited differences are indicated in brackets. PDB 2Z0E contains Ala at the position of human His280 and carries rat LC3B, whose sequence from P5 to P1 is identical to human LC3B. PDB 5XDA is the C. elegans Cys-to-Ser mutant. Papain retains its own residue numbering. The ZUP1 column uses the deposited 6FGE chain from residue 245 rather than the trimmed domain, because eleven residues outside the trimming boundary contact ubiquitin. PDB 1NBF contains ubiquitin aldehyde (Glz76), and 6FGE contains a ubiquitin propargylamide probe (Aye76); leupeptin terminates in an argininal. (b) Contacts between each gatekeeper position and substrate positions P5 to P1. A filled circle indicates at least one atom pair within 4.5 Å between the enzyme residue and the substrate residue. Circles with a white centre are AlphaFold 3 predictions, filled only where every model agrees. Crystal and prediction rows agree in all 40 cells. Gatekeeper position 2 contacts P1 to P3 in all four complexes. Gatekeeper position 1 contacts P2 to P4 in USP7, only P2 in ATG4B and UFSP2, and no ubiquitin residue from P5 to P1 in ZUP1 under this criterion. The crystal structures used in the wider comparison are listed in Table S4.

### ZUP1 combines the majority histidine position with an alternative gatekeeper arrangement

We therefore examined which residues occupied gatekeeper position 1 in ATG4 and UFSP. All available partner mappings identified Ala or Ser at a position distinct from His+1 (ATG4A Ala264, ATG4B Ala263, ATG4C Ser330, ATG4D Ser341, UFSP1 Ser147 and UFSP2 Ala405). Although ATG4C, ATG4D, UFSP1 and UFSP2 carried Tyr at His+1, the His+1 side chain lay 10.15 to 10.41 Å from the nucleophile side chain across all six models, compared with 3.39 to 6.87 Å (median 4.17 Å) in the 115 class A models. Thus, an aromatic residue immediately following the catalytic histidine does not necessarily occupy gatekeeper position 1 (Fig. 6a, Fig. S18a).

We identified a second position lining the substrate-binding groove, which we term gatekeeper position 2. All available reciprocal comparisons aligned seven tryptophans at this position (ATG4A Trp145, ATG4B Trp142, ATG4C Trp231, ATG4D Trp246, UFSP1 Trp90, UFSP2 Trp350 and ZUP1 Trp423). Hermanns et al. (2018, their Fig. 3c) previously illustrated the equivalence of ZUP1 Trp423, the corresponding UFSP2 tryptophan and papain Gly65. Our analysis extends this correspondence across all six ATG4 and UFSP domains.

Across 489 mappings from the six ATG4 and UFSP domains to class A, 234 identified Gln at gatekeeper position 2, 148 identified Gly and 30 identified an aromatic residue. Among the 93 non-reference domains in which we assigned this position directly, only four carried an aromatic residue.

ZUP1 combined the majority histidine position with Trp423 at gatekeeper position 2. In the ZUP1–ubiquitin complex, Trp423 approached P1 to P3 within 4.5 Å, whereas His+1 Ser492 lay outside this distance from every ubiquitin residue from P5 to P1 (Fig. 6). Hermanns et al. (2022) proposed that this conserved tryptophan, which is required for activity, fulfils the substrate-recognition role of the aromatic His+1 absent from the ZUP1 family. Together, these comparisons show that histidine placement and gatekeeper configuration can vary separately within the papain fold.

In papain and cathepsin K complexes with peptidyl ligands, Gly65 occupied gatekeeper position 2. Its Cα lay 3.0 to 3.4 Å from the ligand backbone at P2. The Gly66 backbone made contacts consistent with hydrogen bonding to P2 at distances of 2.8 to 3.1 Å (Fig. 6a, Fig. S20).

### Gatekeeper position 2 extends beyond ATG4, UFSP and ZUP1

Transfer through an additional structural partner identified gatekeeper position 2 in 19 further domains (17 of 18 OTUs, MINDY3 and MINDY4). Of the 93 non-reference domains assigned directly, 92 could also be assessed by this procedure. OTUB1 had no second-step result. The procedure reproduced the direct assignment in 89 cases. Two assignments differed by one residue and one was tied between two source domains. Sixteen of the 17 additional OTU assignments depended solely on OTUB1, whose structural comparison with ZUP1 reached the mapping threshold of Z 4.5.

Including the seven reference domains, we assigned gatekeeper position 2 in 119 domains. These comprised 117 of the 121 domains with classified histidine positions and two without, USP39 (Gln316, assigned directly) and VRTN (Phe170, assigned in the second step).

Five OTU domains carried Trp at gatekeeper position 2 (OTUD1, OTUD4, OTUD6A, OTUD6B and YOD1) and two carried Phe (OTUD3 and VRTN). None of the five Trp-containing domains had a ubiquitin-bound crystal structure in our set, leaving substrate contact by these residues untested. In five other OTU–ubiquitin complexes, residues at this position lay 3.08 to 3.97 Å from ubiquitin Gly75 and Arg74 despite lacking aromatic side chains (Glu in OTUB1 and OTUB2, Ser in A20 and OTUD7B and Gly in OTULIN). MINDY3 and MINDY4 carried His215 and Tyr600, respectively, at the assigned position (Fig. S19).

### Modelling predicts a distinct substrate trajectory for ACTMAP

The C39-like protease ACTMAP carries Trp235 at gatekeeper position 1 and cleaves β-actin between its acetylated N-terminal Met1 and Asp2 (Haahr *et al*., 2022). Only the acetyl group precedes P1 Met1 on the non-primed side of the scissile bond, with the remaining actin chain extending on the primed side.

In five related AlphaFold 3 models of full-length ACTMAP with β-actin lacking the N-terminal acetyl group, Met1 occupied the catalytic pocket. Cys132 Sγ lay closer to Met1 Cγ (3.3 to 3.4 Å) than to the scissile carbonyl carbon (4.4 to 4.7 Å). These models therefore do not establish a catalytically productive pose. Trp235 approached only the terminal methyl group of Met1 (3.7 to 4.1 Å). Following superposition with ZUP1 and UFSP2, Met1 occupied the position of the modifier’s P1 residue, whereas the remainder of actin followed a different trajectory from the modifier tail (Fig. S21).

Together, these findings show that a largely conserved nucleophile position accommodates alternative arrangements of the catalytic histidine and residues implicated in substrate recognition across the human papain fold.

## Results 3. Variation in catalytic-site organisation at substituted nucleophile positions

### Substitution at the nucleophile position is associated with distinct structural arrangements

Of the 170 domains, 157 contained Cys or Ser at the mapped nucleophile position and 12 contained another residue. We could not map this position in ADGB. We asked whether the 12 substituted domains retained the characteristic separation between the nucleophile and base positions.

To compare residues with different side chains, we measured the Cβ-to-Cβ distance between these positions. In the 157 domains containing Cys or Ser, this distance ranged from 4.96 to 7.30 Å (median 5.43 Å, standard deviation 0.26 Å). We used this distribution as a structural reference without assuming that all 157 domains were catalytically active. Excluding MEN1, which set the upper limit, reduced it to 6.10 Å without changing which substituted domains exceeded the reference range (Fig. 7a).

**Figure 7.**
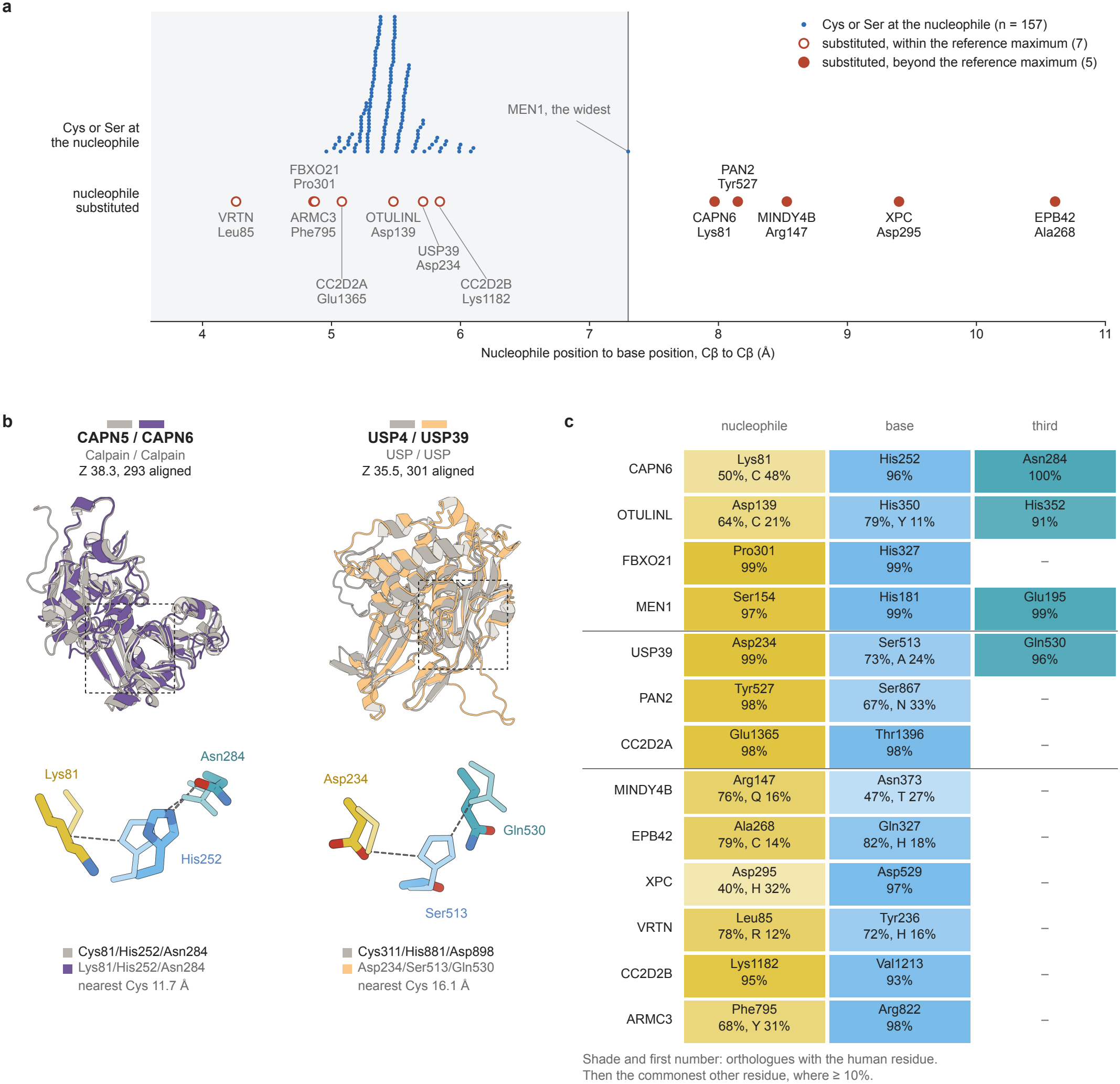
Substituted catalytic sites. (a) Nucleophile-to-base separation across the human papain fold. Cβ-to-Cβ distances between the mapped nucleophile and base positions were measured in AlphaFold models, irrespective of the residues occupying those positions. Top: the 157 domains with Cys or Ser at the nucleophile position, spanning 4.96 to 7.30 Å, with a median of 5.43 Å and a standard deviation of 0.26 Å. Shading marks distances at or below the reference maximum of 7.30 Å, set by MEN1. Bottom: the 12 domains with another residue at the nucleophile position, labelled with the protein name and that residue. Five exceed the reference maximum (CAPN6, EPB42, MINDY4B, PAN2 and XPC) and three fall below its minimum (VRTN, ARMC3 and FBXO21). ADGB is not shown because its nucleophile position could not be mapped. Grouping is based on residue identity, not activity data. This comparison assesses the separation between two mapped positions; it does not establish whether the remainder of the catalytic scaffold is retained or altered. (b) CAPN6 on CAPN5 and USP39 on USP4. Each domain is superposed on the intact relative used to map its catalytic positions, using their DALI structural equivalences, and viewed in the relative’s catalytic frame. Above, fold views show the relative in grey and the domain in its family colour. Below, residues at the nucleophile, base and third positions are shown in the position colours for the domain and paler and thinner for the relative; the domain’s residues are named in the colours of their positions. Fold and site views are at the scales of Figs S22 and S23, which show all 13 domains. Footers list the relative’s residues at the mapped positions, then the domain’s, then the distance from the nucleophile-position Cα to the nearest cysteine SG atom. A square before each line shows that protein’s colour. Dashes connect atom pairs within the triad-rule distances in the model: 4.2 Å between the nucleophile and histidine and 3.2 Å between histidine and the third residue (Fig. 5). Each dash connects atoms within one structure; thinner dashes belong to the relative. These distance-based connections do not establish observed hydrogen bonds. Each dashed box is 24 Å across and centred on the residues shown in the site view. (c) Conservation of the three mapped positions across one-to-one vertebrate orthologues (Ensembl release 116) in the 13 domains of Figs S22 and S23, grouped by the residue at the mapped base position: histidine, Ser or Thr, or neither. Shading and the first number give the percentage of orthologues with the human residue; the commonest other residue follows where it reaches 10%. An en dash indicates that no residue was mapped. For EPB42, fish entries are excluded, as in Table S1. Positions are those transferred through DALI structural equivalences, as in b; for OTULINL the third position is His352, mapped from OTULIN Asn341, whereas Table S1 lists the geometric third residue, Asn347. All structures are AlphaFold models.

Of the 12 substituted domains, five fell above the reference range, four within it and three below it (Fig. 7a). The five with greater separations were CAPN6 (7.97 Å), PAN2 (8.15 Å), MINDY4B (8.53 Å), XPC (9.40 Å) and EPB42 (10.61 Å). In PAN2, structural alignment with USP18 placed Tyr527 and Ser867 at the nucleophile and base positions, respectively (Table S1).

In CAPN6, both distances involving the nucleophile position exceeded those in the other calpains. The separation from the base was 7.97 Å compared with 5.22 to 5.67 Å, and that from the third position was 12.25 Å compared with 8.46 to 9.15 Å. The base-to-third separation was slightly shorter (7.30 Å compared with 7.49 to 7.81 Å), consistent with displacement of the nucleophile position relative to the other two mapped positions (Fig. 7b). VRTN (4.26 Å), ARMC3 (4.86 Å) and FBXO21 (4.87 Å) fell below the reference range. CC2D2A, CC2D2B, OTULINL and USP39 fell within it. In USP39, this separation was retained despite Asp234, Ser513 and Gln530 occupying the three mapped positions (Fig. 7b).

### Substitutions extend beyond the nucleophile position

We examined the mapped base position in the 12 substituted domains and in MEN1, which contained Ser154 at the nucleophile position and His at the base position yet exhibited the largest separation in the reference group. Four of these 13 domains contained His at the base position, three contained Ser or Thr and six contained none of these residues (Figs 7c, S22, S23). These categories do not imply a progression of catalytic-site loss.

We retained no third-residue assignment for nine of the 12 substituted domains. In CC2D2B, EPB42, VRTN and XPC, the geometric candidate differed from the position transferred from a structural partner. In ARMC3, CC2D2A, MINDY4B and PAN2, the geometric search identified no candidate. FBXO21 also remained unassigned (Table S1). These unresolved assignments do not establish the absence of a residue capable of contributing to catalysis.

### Four serine-containing domains retain the identity of the other mapped catalytic residues

Four domains containing Ser at the nucleophile position retained the histidine and third-residue identities of their cysteine-containing relatives. These were TINAG (Ser243, His411 and Asn436) and TINAGL1 (Ser229, His400 and Asn425) in the cathepsin family, and LRATD1 (Ser212, His143 and His155) and LRATD2 (Ser201, His132 and His144) in the PLAAT/LRAT family.

Predicted histidine-to-third distances differed from the corresponding cysteine-containing family medians by at most 0.03 Å for the cathepsin pair and 0.15 Å for the PLAAT/LRAT pair. Nucleophile-to-histidine distances, measured from the serine OG or cysteine SG atom to the histidine ring nitrogen, were 0.38 to 0.56 Å shorter. Serine and cysteine peptidases differ in their active-site electrostatic requirements (Gisdon *et al*., 2022). A cysteine-to-serine variant of human bleomycin hydrolase lost the ability to cleave the secondary amide at its C terminus but retained activity towards the primary amide of bleomycin (Zheng *et al*., 2022). The activities of TINAG, TINAGL1, LRATD1 and LRATD2 remain unresolved here (Fig. S24).

### MINDY4B also lacks the glutamine associated with oxyanion-hole formation

MINDY3 Gln45 contributes to the oxyanion hole and is required for enzymatic activity (Armstrong *et al*., 2026). The corresponding residue was also glutamine in MINDY1 (Gln131), MINDY2 (Gln260) and MINDY4 (Gln450). Human MINDY4B contained Val141 at this position, Arg147 at the nucleophile position and no histidine at the mapped base position. None of the 127 one-to-one MINDY4B orthologues with a residue aligned to Val141 contained Gln at this position (Fig. S25).

### CC2D2A and CC2D2B contain additional Cys-His pairs near the mapped catalytic site

We asked whether nearby cysteines could form alternative local arrangements. Six of the 12 substituted domains contained a cysteine sulfur within 10 Å of the mapped nucleophile-position Cα. Only CC2D2A and CC2D2B also contained a histidine within 5 Å of that cysteine. CC2D2A Cys1413 lay 3.8 Å from the mapped position and 4.6 Å from His1368. CC2D2B Cys1174 lay 8.8 Å from the mapped position and 4.9 Å from His1185. Both Cys-His distances exceeded the 4.2 Å geometric criterion, and we assigned no third residue to either arrangement. These observations alone cannot establish catalytic inactivity.

A cysteine at the position corresponding to human CC2D2A Cys1413 occurred in 90 of 92 mammalian one-to-one orthologues. The corresponding residue was Ser in all sampled birds and amphibians, 12 of 13 reptiles, both jawless fish and 51 of 56 ray-finned fish.

A cysteine at the position corresponding to human CC2D2B Cys1174 was retained in 90 of 94 one-to-one orthologues, including all three ray-finned fish examined. The corresponding residue was Phe in coelacanth, a cartilaginous fish and one lizard, and Val in one primate. The candidate Cys-His pair occurred together only in the sampled tetrapods, as the sampled fish contained Leu at the position corresponding to His1185. Few non-tetrapods were represented.

Neither pair was uniformly conserved across the sampled vertebrates. For comparison, median conservation across the 279 annotated catalytic positions used to calibrate the analysis was 100% (Table S1). These distributions cannot establish when or whether either arrangement acquired catalytic activity. The occurrence of Ser at the CC2D2A position does not itself imply loss of a potential nucleophile.

### The distribution of nucleophile-position substitutions differs across vertebrate lineages

Across one-to-one orthologues, the human nucleophile-position residue was retained in at least 94% of sequences for CC2D2A, CC2D2B, FBXO21, PAN2 and USP39, compared with 40 to 79% for the remaining seven domains. In CAPN6, 48% of orthologues contained Cys at this position (Fig. 7c, Table S1).

Among the orthologues examined, the residues corresponding to human CAPN6 Lys81, EPB42 Ala268 and OTULINL Asp139 were restricted to mammals. CAPN6 Lys81 was confined to placental mammals. All sampled birds and reptiles, both amphibians, marsupials and platypus retained Cys. In EPB42, 12 of 13 birds, the crocodile and two of three lizards contained Cys, whereas both amphibians contained His. In OTULINL, all sampled birds and reptiles and both amphibians contained Cys or Ser (Table S1).

CAPN6 orthologues retaining Cys also contained His and Asn at the other two mapped positions. The corresponding EPB42 orthologues contained His and Asp.

OTULINL exhibited additional variation. All 27 birds, reptiles and amphibians with a residue aligned to human Asn347 contained Asp at this position. Asn347 is the human geometric third-residue candidate, distinct from the published assignment of His352. The mapped base position contained His in 12 of 13 reptiles but Tyr in birds.

Sequences assigned by Ensembl as OTULINL orthologues in a cartilaginous fish and a reedfish contained Cys, His and Asp at the three mapped positions. If these assignments are correct, OTULINL predates tetrapods. The distribution is consistent with the human Asp139 substitution arising within the mammalian lineage, although its precise evolutionary history remains unresolved.

The patterns in CAPN6 and EPB42 have been reported previously (Tonami *et al*., 2013; Sachslehner *et al*., 2024). To our knowledge, the corresponding pattern in OTULINL has not previously been described explicitly. These comparisons establish sequence variation at mapped catalytic positions across vertebrate lineages without establishing the activity of ancestral proteins or the sampled non-mammalian orthologues.

## Results 4. Structural predictions alone do not establish catalytic activity or substrate specificity

### Experimentally active enzymes can fail geometric criteria in unliganded predictions

Given that some domains with substituted catalytic residues retained the characteristic nucleophile-to-base separation, we asked whether experimentally active enzymes invariably met the geometric criteria applied to unliganded predictions. Of the 151 domains not classified as inactive under our annotation scheme, 13 had a predicted nucleophile-to-histidine distance exceeding 4.2 Å. These included OTULIN (6.29 Å), an experimentally active deubiquitinase. Applying the geometric acceptance criteria used for designed enzymes (Choi *et al*., 2026) to these predictions would therefore exclude some experimentally active enzymes (Fig. 5).

In the same 151 domains, the angle between the direction in which the nucleophile-facing histidine nitrogen points and the direction to the nucleophile (Methods) had a median of 36°, with quartiles of 27° and 45°. In 91% of domains, this angle was within 60°. The largest angles occurred in OTULIN (108°), OTUD7A (103°) and ZRANB1 (100°). The six Cys- or Ser-containing domains whose activity remained unresolved exhibited angles of 30° to 68°, entirely within the range of the larger group. These overlapping distributions provide no validated means of distinguishing active from inactive enzymes.

### Similar third-residue geometry can accompany different contributions to catalysis

We next asked whether proximity to the catalytic histidine reflected the contribution of the third residue to catalysis. In the MINDY3 model, Asn386 lay 2.82 Å from the histidine nitrogen opposite the nucleophile, closely matching the corresponding distance of 2.90 Å for MINDY4 Asp704. However, MINDY3 N386A retained full activity in the reported assays, whereas the oxyanion-hole residue Gln45 was required for activity (Armstrong *et al*., 2026) (Fig. S25).

In five USPs examined by Keijzer et al. (2024), predicted histidine-to-third distances ranged from 2.70 to 2.80 Å. Yet replacing the third residue with alanine reduced catalytic efficiency 26-fold in USP7, fourfold in USP40, twofold in USP48 and 1.4-fold in USP1, with no reduction in USP15. Substitution of the adjacent Asp instead removed most or all activity in the latter four enzymes (Table S1).

### The OTULIN prediction resembles an experimentally observed autoinhibited conformation

To understand the unusually large separation between Cys129 and His339 in the OTULIN prediction, we compared the model with the apo crystal structure (PDB 3ZNV), in which His339 adopts two conformations (Keusekotten *et al*., 2013). In the model, Asp336 lay 2.84 Å from His339, whereas the Cys129 sulfur and Asn341 lay 6.29 and 8.23 Å away, respectively.

This arrangement resembled the autoinhibited conformation of His339 (deposited occupancy 0.65). In the active conformation (occupancy 0.35), Asn341 lay 2.84 Å from the histidine ring and Cys129 lay 3.39 or 4.28 Å away in its major and minor conformations, respectively. Only the active histidine conformation was observed in the Met1-linked diubiquitin complex containing the C129A substitution (PDB 3ZNZ) (Fig. S16).

### Predicted complexes do not consistently reproduce experimentally observed catalytic geometry

Catalysis by OTULIN is substrate-assisted, with Glu16 of the proximal ubiquitin contributing to the organisation of the catalytic triad (Keusekotten *et al*., 2013). Monoubiquitin occupying the S1 site therefore provides only part of the catalytic substrate assembly.

We examined AlphaFold 3 models of OTULIN, OTUD7A, OTUD7B and ZRANB1 with monoubiquitin and, in separate predictions, with Met1-linked diubiquitin for OTULIN or two unlinked ubiquitin molecules for the other three enzymes (Table S5).

With Met1-linked diubiquitin, the predicted OTULIN His339–Asn341 distance of 2.94 to 3.03 Å closely matched the crystallographic value of 3.08 Å. Across the four enzymes, the nucleophile-to-histidine distance was 3.4 to 4.1 Å in 39 of 40 models, including those of OTUD7B, despite a separation of 6.20 Å in its ubiquitin-bound crystal structure (PDB 5LRV).

In all 10 OTULINL models, Asp139 Cγ lay 3.4 to 4.0 Å from the histidine. This measurement describes the arrangement around a substituted position and differs from the sulfur-to-histidine distance measured in the other four proteins. Experimental comparisons were limited to two crystal controls, and the five models within each job shared a seed and were therefore related predictions (Table S5).

### Experimental observations revise previous activity classifications

Of the 22 domains classified as inactive in the 2023 survey, three have experimentally established activity in peer-reviewed studies (UFSP1, USP53 and USP54). A preprint also reported ubiquitin esterase activity for OTULINL (Lacoursiere *et al*., 2026), although earlier work did not detect diubiquitin cleavage. Of the remaining domains, 11 lacked Cys or Ser at the mapped nucleophile position, six retained Cys or Ser but their activity was not resolved here, and one, ADGB, had no nucleophile position mapped. No activity was measured in this study (Table 1).

**Table 1.** The 22 domains of the set reported inactive in 2023. For each: the residue at the nucleophile and base positions, and what this work can say about it. No activity was measured here.

| **Gene** | **Family** | **Nucleophile position** | **Base position** | **What this work can say** | **Experimental evidence cited** |
|---|---|---|---|---|---|
| UFSP1 | UFSP | C45 | H169 | activity reported (peer-reviewed) | Millrine et al. 2022, Cell Rep (PMC9638016): active protease; the annotated UniProt entry is N-terminally truncated |
| USP53 | USP | C41 | H301 | activity reported (peer-reviewed) | Wendrich et al. 2025, Nat Chem Biol (doi 10.1038/s41589-024-01777-0): K63-linkage-directed deubiquitinase activity |
| USP54 | USP | C42 | H302 | activity reported (peer-reviewed) | Wendrich et al. 2025, Nat Chem Biol (doi 10.1038/s41589-024-01777-0): K63-linkage-directed deubiquitinase activity |
| OTULINL | OTU | D139 | H350 | esterase activity reported (preprint); no diubiquitin cleavage detected | Ceccarelli et al. 2019, Structure 27:1000 (PDB 6DRM): no cleavage of any of eight diubiquitin linkages or Ub-AMC, including the D139C/H352N mutant; no ubiquitin binding detected. Lacoursiere, Geurink & Pruneda, bioRxiv 2026.10.20.760496: esterase activity against a Ub-Ser substrate |
| LRATD1 | PLAAT/LRAT | S212 | H143 | Cys or Ser at the nucleophile position; activity not resolved here |  |
| LRATD2 | PLAAT/LRAT | S201 | H132 | Cys or Ser at the nucleophile position; activity not resolved here |  |
| MEN1 | other | S154 | H181 | Cys or Ser at the nucleophile position; activity not resolved here |  |
| TINAG | cathepsin | S243 | H411 | Cys or Ser at the nucleophile position; activity not resolved here |  |
| TINAGL1 | cathepsin | S229 | H400 | Cys or Ser at the nucleophile position; activity not resolved here |  |
| USP50 | USP | C53 | H327 | Cys or Ser at the nucleophile position; activity not resolved here |  |
| ARMC3 | unassigned | F795 | no His | nucleophile position not Cys or Ser: the residue cannot act as a Cys/Ser nucleophile; this agrees with the reported call and does not test it |  |
| **Gene** | **Family** | **Nucleophile position** | **Base position** | **What this work can say** | **Experimental evidence cited** |
| CAPN6 | calpain | K81 | H252 | nucleophile position not Cys or Ser: the residue cannot act as a Cys/Ser nucleophile; this agrees with the reported call and does not test it |  |
| CC2D2A | CDCC | E1365 | no His | nucleophile position not Cys or Ser: the residue cannot act as a Cys/Ser nucleophile; this agrees with the reported call and does not test it |  |
| CC2D2B | CDCC | K1182 | no His | nucleophile position not Cys or Ser: the residue cannot act as a Cys/Ser nucleophile; this agrees with the reported call and does not test it |  |
| EPB42 | transglut | A268 | no His | nucleophile position not Cys or Ser: the residue cannot act as a Cys/Ser nucleophile; this agrees with the reported call and does not test it |  |
| FBXO21 | unassigned | P301 | H327 | nucleophile position not Cys or Ser: the residue cannot act as a Cys/Ser nucleophile; this agrees with the reported call and does not test it |  |
| MINDY4B | MINDY3/4 | R147 | no His | nucleophile position not Cys or Ser: the residue cannot act as a Cys/Ser nucleophile; this agrees with the reported call and does not test it |  |
| PAN2 | USP | Y527 | no His | nucleophile position not Cys or Ser: the residue cannot act as a Cys/Ser nucleophile; this agrees with the reported call and does not test it |  |
| USP39 | USP | D234 | no His | nucleophile position not Cys or Ser: the residue cannot act as a Cys/Ser nucleophile; this agrees with the reported call and does not test it |  |
| VRTN | OTU | L85 | no His | nucleophile position not Cys or Ser: the residue cannot act as a Cys/Ser nucleophile; this agrees with the reported call and does not test it |  |
| XPC | transglut | D295 | no His | nucleophile position not Cys or Ser: the residue cannot act as a Cys/Ser nucleophile; this agrees with the reported call and does not test it |  |
| ADGB | calpain | none mapped | no His | no nucleophile position mapped: nothing can be said here about the reported call |  |

Like USP53 and USP54, USP50 retained the mapped Cys-His pair. However, USP50 lacked the usual third- and fourth-position residues, and its activity remains unresolved (Fig. S26).

### C14orf28 shares the catalytic-site architecture of human USPs

The InterPro and Pfam annotations examined here do not assign C14orf28 a USP domain (Mistry *et al*., 2021; Blum *et al*., 2025). However, Ozhelvaci and Steczkiewicz (2023) grouped C14orf28 with the USPs and described a papain-like deubiquitinase domain with an additional fingers-like domain. A protein language-model search independently matched C14orf28 to USP18 (Kilinc *et al*., 2023).

All 55 other USP-family domains in our atlas aligned to C14orf28 (Z 9.6 to 16.7). Cys57, His265 and Asp280 superposed on the catalytic residues of USP26, USP35 and CYLD, with Tyr266 immediately following the histidine and Gly281 following the aspartate. Tyr266 and Phe132 occupied gatekeeper positions 1 and 2, respectively.

Residues 30 to 54 and 119 to 129 formed a sheet, which we term the extension, that remained unaligned to the other USPs apart from residues at its ends (Fig. S27).

### Exploratory modelling of C14orf28 complexes with ubiquitin and related modifiers

We used AlphaFold 3 to examine how ubiquitin and related modifiers were positioned relative to Cys57. We grouped predictions using an interface-score threshold of ipTM ≥ 0.5, which alone establishes neither binding nor cleavage.

Of 15 C14orf28 models per mature modifier, 10 reached this threshold for NEDD8, 15 each for SUMO1 and SUMO2, 14 for ISG15, 10 for FUBI and five for FAT10 (ipTM 0.58 to 0.74). In every such model, the C-terminal Gly-Gly was positioned at Cys57. The P1 carbonyl carbon lay 2.65 to 3.25 Å from the cysteine sulfur, with Tyr266 and Phe132 3.3 to 4.0 Å from P2. No model reached the threshold with GABARAP, UFM1 or MAP1LC3B, whose mature chains lack a terminal Gly-Gly motif, although their cognate proteases reached it in all 15 models each (Fig. S28, Table S6).

With full-length ubiquitin, 50 of 60 C14orf28 models across twelve separate server jobs reached the threshold. With ubiquitin truncated to residues 1 to 74, removing the terminal Gly-Gly, none of 15 models across three jobs did. USP35 and USP26 models with truncated ubiquitin still reached the threshold, although the truncated C terminus lay 6.9 to 7.3 Å from their catalytic cysteine.

Of five additional human proteins ending in Gly-Gly, the β-grasp sulfur carriers URM1 and MOCS2A reached the threshold in all 15 C14orf28 models each and histone H4 in 8 of 15. H4 was not folded in these predictions. No model reached the threshold with OXLD1 or persephin (Fig. S29).

### Predicted interface scores do not establish engagement of the cleavage site

Besides ubiquitin, USP35 models reached the threshold with NEDD8, ISG15 and FUBI in all 15 models each (ipTM 0.89 to 0.93) and with histone H4 in one of 15 (ipTM 0.50), although H4 was poorly modelled (mean pLDDT 42). Conversely, USP35 models placed the SUMO1 and SUMO2 C termini at the catalytic cysteine in all 15 predictions for each modifier despite ipTM values of 0.30 to 0.40. C14orf28 models reaching the threshold also scored below the available cognate-protease controls (0.50 to 0.74 compared with 0.77 to 0.95).

We next asked whether the predicted placement of the modifier C terminus was retained in the presence of a C-terminal propeptide. C14orf28 models reached the threshold for three precursors without positioning the expected P1 glycine at Cys57. In both SUMO precursors, P1 lay 5.7 to 6.4 Å from Cys57, corresponding to a shift of one residue. We observed the same shift with several precursors and their cognate enzymes.

For pro-FUBI, 5 of 15 C14orf28 models reached the threshold despite a P1 separation of 25.1 to 25.6 Å from Cys57. USP36 positioned P1 of the same fusion 3.15 to 3.28 Å from its catalytic cysteine in all 15 models. Reaching the interface-score threshold therefore does not establish correct engagement of the expected cleavage site (Fig. S28, Table S6).

Together, these observations establish the structural relationship of C14orf28 to the human USP family and identify corresponding catalytic and substrate-facing positions. The predicted complexes alone do not establish binding, catalytic activity or substrate specificity.

## Discussion

Human papain-fold proteins catalyse reactions ranging from peptide-bond hydrolysis to protein crosslinking and acyl transfer, yet the extent to which these enzymes share a common catalytic-site organisation remains incompletely understood. Here, we compared 170 human papain-fold domains and found that, despite the largely conserved position of the nucleophile, the catalytic histidine can be supplied from two distinct positions in the polypeptide backbone. Interestingly, the deubiquitinase ZUP1 shares its histidine position with the majority of domains examined but shares its gatekeeper arrangement with the ATG4 and UFSP proteases. Thus, the position of the catalytic histidine and the arrangement of residues implicated in substrate recognition can vary separately.

The structural relationships we identified at Z ≥ 6 broadly recapitulate the sequence clusters of Ozhelvaci and Steczkiewicz (2023), with the USPs joining the largest structural group. At the family level, structural comparison also brought together ACTMAP, GUCD1 and BIVM, three proteins previously assigned to separate sequence groups. As structural similarity informed some family assignments, their clustering provides a check on the internal consistency of the classification. Mapping individual residues allowed us to ask which features of the catalytic site these proteins share.

### Distinct backbone positions bring the catalytic histidine into a similar region of the active site

Of the 121 domains in which we could compare histidine placement, 115 from 10 families shared one backbone position and the six ATG4 and UFSP domains shared the other. Across 489 comparisons between these groups, the histidine Cα atoms were separated by a median of 9.2 Å following superposition, yet the imidazole ring centres were separated by a median of only 2.45 Å. The rings generally presented opposite nitrogen atoms towards the nucleophile in the models. We also observed the alternative backbone position in crystal structures of ATG4B and UFSP2.

The difficulty of identifying corresponding catalytic residues by backbone alignment alone is particularly apparent for ZUP1 and UFSP2. UFSP2 was ZUP1’s highest-scoring structural partner, and ZUP1 was UFSP2’s highest outside the UFSP family. Nevertheless, their histidines occupy different backbone positions, as recognised when the structures of ZUP1 were determined (Hermanns *et al*., 2018; Kwasna *et al*., 2018). Our comparisons extend this observation to the C39-like proteins and establish how widely each arrangement occurs among the human domains examined.

Hermanns et al. (2018) proposed that the ATG4 and UFSP arrangement arose from a ZUP1-like ancestor. The prevalence of one arrangement in humans cannot identify the ancestral state, particularly given the expansion of individual families. Moreover, histidine placement in 39 further domains remains unresolved relative to the majority group. Circular permutations in the PLAAT/LRAT-like and SENP groups limit the correspondence recoverable by alignments that preserve sequence order. A broader taxonomic comparison will be needed to establish whether additional arrangements exist and whether the two identified here arose through a single transition or multiple events.

### Histidine placement and gatekeeper configuration are separable

In many deubiquitinases, an aromatic residue immediately following the catalytic histidine (His+1) has been described as a gatekeeper involved in recognition of the ubiquitin C terminus (Hermanns *et al*., 2020). Throughout the 115-domain majority group, His+1 occupied a common structural position, gatekeeper position 1, which was aromatic in 85 domains. Aromatic His+1 residues were particularly frequent in families that process ubiquitin or ubiquitin-like modifiers, although members of each family are not independent observations.

Whether His+1 occupies gatekeeper position 1 depends on which part of the backbone supplies the histidine. In ATG4C, ATG4D, UFSP1 and UFSP2, the tyrosine immediately following the histidine lies approximately 10 Å from the nucleophile. All six ATG4 and UFSP domains carry Ala or Ser at the structural equivalent of gatekeeper position 1 and Trp at gatekeeper position 2.

The substrate-bound structures provide insight into how these alternative arrangements accommodate the C-terminal residues of ubiquitin and ubiquitin-like modifiers. In 19 of the 20 complexes examined with Gly at P2, His+1 was aromatic and lay close to this glycine. The exception was ZUP1. In the ZUP1–ubiquitin complex, His+1 Ser492 makes no contact within 4.5 Å of ubiquitin residues P5 to P1, whereas Trp423 at gatekeeper position 2 approaches P1 to P3. A role for Trp423 in substrate recognition was proposed previously (Hermanns *et al*., 2018; Hermanns *et al*., 2022).

Interestingly, the same gatekeeper arrangement accommodates Phe at P2 in the ATG4B–LC3 complex, Val in the UFSP2–UFM1 complex and Gly in the ZUP1–ubiquitin complex. This suggests that additional features of the substrate-binding groove contribute to accommodating the P2 side chain. Whether histidine placement and gatekeeper configuration evolved independently remains unresolved.

In papain and cathepsin K, Gly65 occupies gatekeeper position 2 and lies close to the substrate backbone. Among the 111 majority-position domains in which both gatekeeper positions were assigned, 12 carried an aromatic residue at gatekeeper position 2, seven of them assigned through an additional structural partner. Ten of the 12 also carried an aromatic residue at gatekeeper position 1. Only ZUP1 and CAPN13 combined a non-aromatic residue at gatekeeper position 1 with an aromatic residue at gatekeeper position 2 (Ala250 and Tyr185 in CAPN13). Whether Tyr185 contacts substrate in CAPN13 remains unknown.

### Variation at substituted catalytic sites

Twelve domains carried a residue other than Cys or Ser at the mapped nucleophile position. We could not assign this position in ADGB. In five of the twelve, the nucleophile-to-base separation exceeded the range observed in Cys- or Ser-containing domains, whereas four fell within this range and three below it. In CAPN6, both distances involving the nucleophile position increased relative to other calpains, while the base-to-third distance did not.

Conversely, USP39 retained a nucleophile-to-base separation within the reference range despite substitutions at all three positions. In MINDY4B, substitutions extended beyond the mapped catalytic triad. Val141 occupies the position corresponding to Gln45, which contributes to oxyanion-hole formation in MINDY3 (Armstrong *et al*., 2026). None of the 127 MINDY4B orthologues examined carried glutamine at this position.

The conservation of the substituted residues also varied considerably across vertebrates. Among the orthologues examined, the human nucleophile-position residues of CAPN6, EPB42 and OTULINL occurred only in mammals, with CAPN6 Lys81 restricted to placental mammals. This pattern was reported previously for CAPN6 and EPB42 (Tonami *et al*., 2013; Sachslehner *et al*., 2024) and, to our knowledge, has not been described explicitly for OTULINL.

Whether these differences extend to biochemical activity remains an open question. Most sampled bird and reptile orthologues carried Cys or, in some OTULINL sequences, Ser. However, bird OTULINL carried Tyr at the mapped base position, and both sampled amphibian EPB42 sequences carried His at the nucleophile position. These comparisons cannot establish ancestral activity. The recent report of ubiquitin esterase activity for human OTULINL in a preprint (Lacoursiere *et al*., 2026), following earlier studies that did not detect diubiquitin cleavage, highlights the importance of the bond being assayed.

This distinction is also relevant to TINAG, TINAGL1, LRATD1 and LRATD2, which carry Ser at the nucleophile position but retain the same histidine and third residue as their cysteine-containing relatives. Serine and cysteine peptidases differ in their active-site electrostatics (Gisdon *et al*., 2022), and replacing cysteine with serine in human bleomycin hydrolase differentially affects primary and secondary amide hydrolysis (Zheng *et al*., 2022). Whether Ser acts as a nucleophile in these four proteins remains unknown.

### Catalytic-site geometry depends on biochemical context

The two triad distance criteria were met approximately 130 times more frequently at mapped Cys or Ser positions than at the decoy positions, although the decoys were not matched for burial or secondary structure. How informative is this geometry about catalytic activity once a site has been located?

Of the domains not classified as inactive, 13 had a predicted nucleophile-to-histidine distance exceeding 4.2 Å, including OTULIN and MINDY1, both experimentally active enzymes (Keusekotten *et al*., 2013; Abdul Rehman *et al*., 2016; Abdul Rehman *et al*., 2021). The OTULIN prediction resembles an autoinhibited conformation observed alongside the active conformation in the apo crystal structure. Furthermore, Glu16 of the proximal ubiquitin contributes to activation of OTULIN (Keusekotten *et al*., 2013). A model with a single ubiquitin at the S1 site therefore lacks part of the catalytic substrate assembly.

Substrate engagement also promotes catalytic-site rearrangements in USP7, MINDY1 and MINDY2 (Hu *et al*., 2002; Abdul Rehman *et al*., 2021). Interestingly, the predicted nucleophile-to-histidine distance in USP7 (3.57 Å) closely matches that in the ubiquitin aldehyde complex (3.6 Å), despite a separation of 9.7 Å in the free structure. The contrasting examples of OTULIN and USP7 illustrate how an unliganded prediction can capture a plausible arrangement without identifying the conditions under which it is populated.

Including ubiquitin in the OTU predictions also gave variable agreement with the experimental geometries.

Even when the geometry is well defined, the functional contribution of a third residue can be difficult to infer. DESI1 lacks a geometric third-residue candidate in both the prediction and the mouse DeSI-1 crystal assembly (PDB 2WP7), consistent with a Cys-His dyad (Suh *et al*., 2012). Conversely, MINDY3 tolerated substitution of its geometric third residue in the reported assays, and similar predicted geometries accompanied markedly different mutational effects in five USPs (Keijzer *et al*., 2024; Armstrong *et al*., 2026).

The activity annotations draw on heterogeneous evidence, and the six Cys- or Ser-containing domains of unresolved activity do not constitute a validated inactive reference set. The atlas therefore cannot serve as a benchmark for an activity classifier.

### Structural classification and biochemical function of C14orf28

Although the InterPro and Pfam annotations examined here did not assign C14orf28 a USP domain, Ozhelvaci and Steczkiewicz (2023) identified it as a potential deubiquitinase, and Kilinc et al. (2023) matched it to orangutan USP18. All 55 other human USP-family domains in our atlas aligned to C14orf28. Cys57, His265 and Asp280 superposed on the catalytic residues of USP26, USP35 and CYLD, with Tyr266 and Phe132 occupying gatekeeper positions 1 and 2.

In AlphaFold 3 predictions reaching the ipTM threshold, ubiquitin and six ubiquitin-like modifiers presented their C-terminal Gly-Gly motif to Cys57. Yet URM1, MOCS2A and histone H4 also yielded models reaching the threshold, although H4 was not folded in these models. Even with similar terminal placement, the FAT10 modifier-body Cα RMSD reached approximately 31 Å relative to the first model reaching the threshold, after superposition of C14orf28 (Table S6). The available cognate-protease controls had higher interface scores, and precursor models could reach the threshold with the cleavage site displaced. Together, these observations support the structural assignment of C14orf28 to the USP family, although the predicted complexes alone do not establish modifier binding, catalytic activity or physiological substrate specificity.

### Structural classification and protein nomenclature

Human GUCD1 (’guanylyl cyclase domain containing 1’) lacks the segment containing the proposed guanylyl cyclase motif of Arabidopsis GC1 (AtGC1), which was reported to produce cGMP as a recombinant protein (Ludidi and Gehring, 2003). Instead, GUCD1 Cys33, His186 and Asn204 (Table S1) correspond to AtGC1 Cys70, His214 and Asp232. The AtGC1 model matched GUCD1, ACTMAP and BIVM most closely among the 170 domains and aligned to none of six nucleotide cyclase catalytic domains (Fig. S21c–f).

These comparisons support the proposed C39-like classification (Ginalski and Zemojtel, 2004; Gehring and Turek, 2017; Ozhelvaci and Steczkiewicz, 2023) and provide no structural support for a guanylyl cyclase domain in human GUCD1. They do not address the reported activity of AtGC1.

BIVM was named for sequence motifs shared with immunoglobulin variable-region genes (Yoder *et al*., 2002), while C14orf28 was named dopamine receptor-interacting protein 1 following yeast two-hybrid screens (Zhan *et al*., 2008; Zhan *et al*., 2011). Neither the C39-like fold of BIVM nor the USP architecture of C14orf28 contradicts the observation underlying its name.

### Limitations and applications of the structural atlas

The atlas relies on AlphaFold models with manually curated domain boundaries and experimental structures used as checks where indicated. DALI scores below approximately Z 4.5 varied between runs, limiting residue comparisons to pairs at or above this threshold. Network connections describe structural similarity and cannot establish ancestry.

We identified no additional members of the known structural groups under our search criteria. However, 72 of 23,586 models were not searched, including 70 peptides shorter than 30 residues. The catalogued entry CTSL3P reached only Z 2.7, as did the strongest cross-family match involving SENP. A family similarly distant from the query set could escape detection.

We mapped gatekeeper position 2 directly in 100 domains, including the seven reference domains, and through an additional partner in 19. It remained unresolved in 51 domains, including all UCH, SENP and PLAAT/LRAT domains. An unresolved position may still have a structural equivalent, and assignment alone cannot establish substrate contact.

Predicted distances do not establish hydrogen bonding, and modelled histidine orientations neither resolve protonation nor exclude alternative ring orientations. AlphaFold 3 models within each job share a seed and are therefore related predictions. Activity assignments derive from the literature. We did not measure activity in this study. The atlas is human-centred, and comparisons across species are restricted to selected positions and depend on Ensembl orthology assignments. Extending the atlas across diverse lineages could help establish how variation in these positions relates to the evolution of enzyme function.

## Conclusion

Two distinct backbone positions bring the catalytic histidine into a similar region of the active site in human papain-fold proteins. ZUP1 illustrates how histidine placement and gatekeeper configuration can vary separately (Fig. 8). Domains with substitutions at the largely conserved nucleophile position can retain its characteristic separation from the base, while experimentally active enzymes can fall outside geometric criteria applied to unliganded predictions. Table S1 records the evidence and unresolved assignments for all 170 domains, with family distributions summarised in Fig. S30. Together, these findings establish structural correspondence, catalytic competence and substrate recognition as separately testable properties.

**Figure 8.**
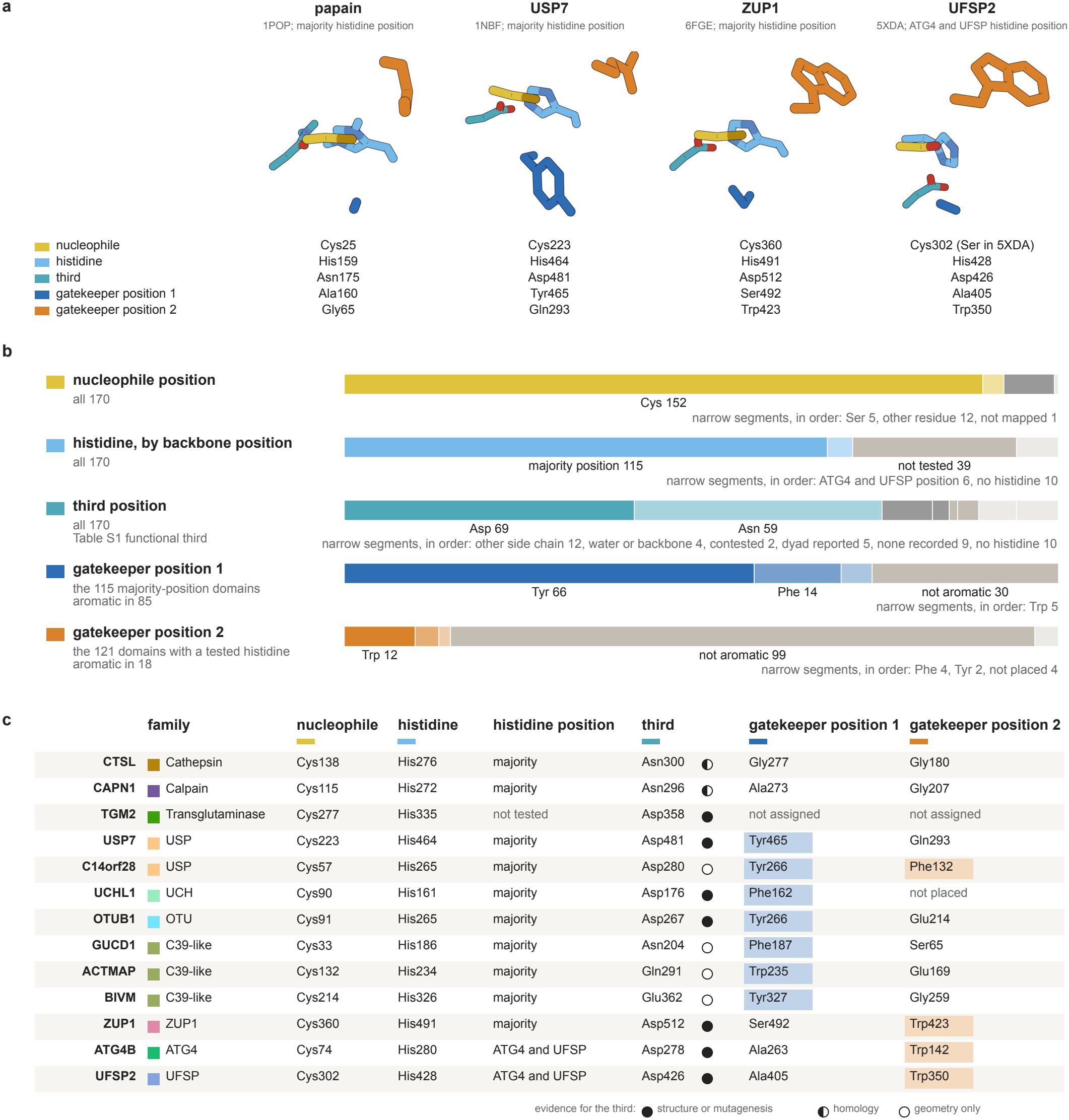
Five mapped positions across the human papain fold. (a) Four crystal structures shown in a common catalytic frame, displaying only the five mapped positions, with substrates omitted: papain (1POP), USP7 (1NBF), ZUP1 (6FGE) and UFSP2 (5XDA). The last is *C. elegans* UfSP, displayed in human residue numbering, with Ser at the nucleophile position in the crystallised mutant. The histidine occupies the majority backbone position in papain, USP7 and ZUP1, and the alternative ATG4 and UFSP position in UFSP2. (b) Residue identities at the mapped positions. The nucleophile, histidine and third positions are summarised across all 170 domains, using the functional third of Table S1. Gatekeeper position 1 is summarised for the 115 majority-position domains. Gatekeeper position 2 is summarised for the 121 domains in which histidine-position equivalence could be tested; domains in which it could not be placed form a separate segment. (c) Residue identities at the five positions in 13 selected domains. Aromatic residues at the gatekeeper positions are shaded. The circle following each third residue indicates the evidence supporting its assignment in Table S1: filled, structural evidence, including an orthologue’s structure, or mutagenesis; half-filled, homology; open, model geometry only. For ATG4B and UFSP2, gatekeeper position 1 is the structurally equivalent residue, Ala263 and Ala405 respectively, not their own His+1 residue. For TGM2, whose histidine position was not tested, neither gatekeeper position is assigned (as in Fig. S30). Among the 111 majority-position domains in which both gatekeeper positions were assigned, only ZUP1 (Ser492, Trp423) and CAPN13 (Ala250, Tyr185; not shown) have a non-aromatic residue at gatekeeper position 1 and an aromatic residue at gatekeeper position 2. The gatekeeper positions are defined structurally: an aromatic residue at either position describes occupancy, not evidence of substrate recognition.

## Supporting information

Table S1. Catalytic positions of the 170 human papain-fold domains

Table S2. Domain boundaries of the 170 human papain-fold domains

Table S3. The 11 tier A proteome candidates

Table S4. The 22 substrate-bound crystals of the gatekeeper test

Table S5. AlphaFold 3 models of five OTU domains with ubiquitin

Table S6. AlphaFold 3 models of C14orf28, USP35 and cognate proteases with ubiquitin and ubiquitin-like modifiers

## Supplementary items

| Item | Content |
|---|---|
| Fig. S1 | One member of each structural family |
| Figs S2 to S7 | Full matrices, the choice of threshold, trimmed against full-length |
| Figs S8 to S12 | Networks at Z ≥ 6 and Z ≥ 10; the ATG4 to USP link; further between-family pairs; islands |
| Fig. S13 | The CABIT proteins |
| Figs S14, S15 | The catalytic site of one member per family; functional against geometric thirds |
| Figs S16, S17 | OTU domains; the Asp before the OTU cysteine |
| Figs S18 to S21 | Gatekeeper logos, whole set and by family; ACTMAP with β-actin; GUCD1 compared with AtGC1 |
| Figs S22 to S26 | Substituted catalytic sites, parts 1 and 2; serine for cysteine; the MINDY3/4 family; USPs reported inactive |
| Figs S27 to S29 | C14orf28: fold, AlphaFold 3 models, the Gly-Gly set |
| Fig. S30 | The five mapped positions by family |
| Table S1 | Catalytic sites of the 170 domains, with orthologue conservation |
| Table S2 | Domain boundaries |
| Table S3 | The 11 top-tier candidates of the proteome screen |
| Table S4 | The 22 substrate-bound crystals of the gatekeeper test |
| Table S5 | AlphaFold 3 models of five OTU domains with ubiquitin |
| Table S6 | AlphaFold 3 models of C14orf28, USP35 and cognate proteases with ubiquitin-like modifiers |

## Supplementary figure legends

**Figure S1. The human papain fold, family by family.** One representative domain from each of the 20 structural families is shown in its own catalytic frame. All structures use the same scale, set by the largest domain, allowing direct comparison of domain size. The number of human members (n) is given beside each family name. Catalytic side chains are coloured by position, and residues are listed as nucleophile/base/third. Where the literature identifies it, the third is the residue implicated in positioning the catalytic histidine; otherwise, the displayed residue is assigned from model geometry (Table S1). Symbols indicate the basis of the third-position assignment: †, no residue at the third position (catalytic dyad); §, water-mediated third position; ¶, backbone carbonyl rather than a side chain (no side chain drawn); ‡, contested third-position assignment, with the model-derived residue shown; *, assignment from model geometry only. Each dashed box is 24 Å across and marks the catalytic region enlarged in the site panels of the main figures. All structures are AlphaFold models.

**Figure S2. DALI Z-scores of the 170 trimmed catalytic domains over the full range.** (a) The matrix of Fig. 2a with the display running from 0 to 68, the largest self-score, instead of being capped at Z 30; order, dendrogram, MEROPS brackets, family colours and numbered regions as in Fig. 2a. (b) The five regions of Fig. 2b, with every protein named, on the same colour scale.

**Figure S3. Normalised similarity of the 170 trimmed catalytic domains.** (a) s = Z / sqrt(Zii Zjj), the quantity the order is built on, with the display capped at 0.6; order, dendrogram, MEROPS brackets, family colours and numbered regions as in Fig. 2a. (b) The five regions of Fig. 2b, with every protein named, on the same colour scale.

**Figure S4. The choice of DALI Z threshold.** (a) The component structure as the threshold is relaxed. Single linkage over the 170 domains: 25 groups at Z 12 merge in 23 steps; by Z 3 there are 2 objects (SENP joins nothing). Line width is group size; the dashed line marks Z 8, the threshold in use (shaded: below it). 12 merges at Z ≥ 8 join different families; the first is C39-like to cathepsin at Z 11.2. The largest group has 56 members at Z 8 and 103 at Z 7, USP joining at Z 7.8. (b) Recall of within-family pairs (solid) and precision against the family table (dashed) as the threshold rises: precision 0.881 and recall 0.989 at Z 8, 0.968 and 0.970 at Z 10; dashed verticals at Z 8 and 12 in b to d. Precision is measured against our own family table. (c) Pairs within one Z unit of the threshold as a percentage of the edges kept: 415 of 2,284 at Z 8 (18%), 84 of 1,933 at Z 12 (4%). (d) Correlation between a domain’s self-score (Zii, a proxy for size) and its degree; higher means large domains gain edges for being large.

**Figure S5. Trimming changes pairwise Z but not aggregate detection.** (a) Pairwise Z moves substantially: each pair’s Z, full-length (x) against trimmed (y); 5,671 of 14,365 pairs at the 0.1 floor in both are not plotted; dashed lines at Z 8. (b) Aggregate detection is unchanged: percentage of pairs at or above each threshold (log scale). (c) but individual pairs change: distribution of the difference, trimmed minus full-length (mean +0.349, median +0.000). Full-length: AlphaFold DB v6 models, and an AlphaFold 3 model for USP34; trimmed: the trimmed domain set.

**Figure S6. DALI Z-scores of the 170 proteins at full length.** Models are from AlphaFold DB v6 (AlphaFold 3 for USP34), and scores are shown over the full range (0 to 71). (a) Rows and columns follow the order of the trimmed domains, and the dendrogram is that of the trimmed domains; MEROPS brackets, family colours and numbered regions as in Fig. 2a. (b) The five regions of Fig. 2b, with every protein named, on the same colour scale.

**Figure S7. Difference in DALI Z, full length minus trimmed.** (a) Display from -10 to +10, diagonal blank. Red: higher at full length; blue: higher trimmed. Rows and columns follow the order of the trimmed domains; dendrogram, MEROPS brackets, family colours and numbered regions as in Fig. 2a. (b) The five regions of Fig. 2b, with every protein named, on the same colour scale.

**Figure S8. Structural network of the 170 human papain-fold domains at DALI Z ≥ 6.** Each node is one trimmed catalytic domain, coloured by family; diamonds mark the ATG4 and UFSP domains, whose catalytic histidine comes from the other backbone position. An edge joins every pair at or above the threshold (3,058 pairs), weight and shade by Z. Boxes are connected groups (number = members), laid out separately (Kamada-Kawai then spring, edge length 1/Z); distance between boxes means nothing. Every protein is named; a line joins a name to its node where the name is displaced.

**Figure S9. Structural network of the 170 human papain-fold domains at DALI Z ≥ 10.** Each node is one trimmed catalytic domain, coloured by family; diamonds mark the ATG4 and UFSP domains, whose catalytic histidine comes from the other backbone position. An edge joins every pair at or above the threshold (2,039 pairs), weight and shade by Z. Boxes are connected groups (number = members), laid out separately (Kamada-Kawai then spring, edge length 1/Z); distance between boxes means nothing. Every protein is named; a line joins a name to its node where the name is displaced.

**Figure S10. ATG4B against UFSP1, CTSL and USP22.** Each column: the partner superposed on ATG4B on their DALI structural equivalences (Kabsch, pre-applied), viewed in ATG4B’s catalytic frame, ordered by Z; above, the fold (ATG4B grey, partner in its family colour); below, the catalytic side chains (ATG4B in the position colours, partner paler and thinner). Fold and site scales shared with the other pair figures. ATG4B-USP22 is at Z 7.8, below the Z 8 threshold used for the network. His: whether the two histidines are DALI-equivalent, with their CA and ring-centre distances in the superposition. Residues: nucleophile/base/third, ATG4B above, partner below. A square before each line shows that protein’s colour. The first protein’s residues are named in the colours of their positions. The dashed box is 24 Å across, centred on ATG4B’s catalytic residues, in every panel. Structures are AlphaFold models. Dashes mark pairs within the triad-rule distances in the model (4.2 Å nucleophile to His, 3.2 Å His to third; the thresholds of Fig. 5), each drawn within one structure; they are not observed hydrogen bonds.

**Figure S11. Further high-scoring structural similarities between families.** The fifth to eighth highest-scoring between-family pairs of the 47-domain group at DALI Z ≥ 8 (Z 11.3 to 10.7), continuing Fig. 3b in descending order of Z-score. Each column shows two domains superposed using their DALI structural equivalences and viewed in the first protein’s catalytic frame. Above, fold views show the first protein in grey and the second in its family colour, at a common scale. Below, catalytic-site views show the first protein’s residues in the position colours and the second protein’s residues paler and thinner, also at a common scale. In each column the first protein’s residues are named in the colours of their positions. Residues are listed as nucleophile/base/third, with the first protein above the second; * indicates a third residue assigned from model geometry only. A square before each line shows that protein’s colour. Dashes connect atom pairs within the triad-rule distances in the model: 4.2 Å between the nucleophile and histidine, and 3.2 Å between histidine and the third residue (Fig. 5). Each dash connects atoms within one structure and does not establish an observed hydrogen bond. Each dashed box is 24 Å across and centred on the first protein’s catalytic residues. All structures are AlphaFold models.

**Figure S12. Two islands.** For SENP and transglutaminase, the best pair inside the family (left) and the family’s best contact to any other of the 170 domains (right), superposed on their DALI structural equivalences (Kabsch, pre-applied) and viewed in the first protein’s catalytic frame; above, the fold (first protein grey, second in its family colour, one scale for all panels, shared with the other pair figures); below, the catalytic side chains (first protein in the position colours, second paler and thinner; site scale shared with the other pair figures). Inside a family DALI returns one or two continuous aligned segments; outside it returns many short ones. SENP’s best outside contact is at Z 2.7, near the DALI floor of 2; transglutaminase’s is at Z 9.1 over 146 residues, a poor match rather than none. Residues: nucleophile/base/third, first protein above, second below. A square before each line shows that protein’s colour. The first protein’s residues are named in the colours of their positions. †, no residue at the third position. The dashed box is 24 Å across, centred on the first protein’s catalytic residues, in every panel. Structures are AlphaFold models. Dashes mark pairs within the triad-rule distances in the model (4.2 Å nucleophile to His, 3.2 Å His to third; the thresholds of Fig. 5), each drawn within one structure; they are not observed hydrogen bonds.

**Figure S13. The CABIT proteins.** (a) Domain architecture of the four human CABIT proteins, drawn to scale. Blue: CABIT domains (InterPro IPR025946, Pfam PF12736), named CABIT 1 and CABIT 2 where UniProt names two; grey box: SAM domain (UniProt). Annotations retrieved from InterPro and UniProt on 5 Nov 2026. Red bars: the region of each tier A candidate kept after inspection, used in the trimmed search and drawn in b, with the member of the 170 it matched best and the Z of that match in the proteome screen. GAREM2 reached tier C and was not reviewed. (b) The three CABIT-domain proteins in tier A of the proteome screen, each on the member of the 170 that was its best match, ordered by Z. Each column: the candidate, cut to the region kept after inspection (span in the header), superposed on that member on the DALI structural equivalences from the screen (Kabsch, pre-applied), viewed in the member’s catalytic frame; above, the fold (member grey, candidate dark grey; scale shared with the other pair figures); below, the side chains at the candidate positions the alignment maps onto the member’s nucleophile, base and third (candidate in the position colours, member paler and thinner; site scale shared with the other pair figures). Residues: member above, candidate below; an en dash marks a position with no equivalent residue. A square before each line shows that protein’s colour. The second protein’s residues are named in the colours of their positions. No candidate has Cys or Ser at the nucleophile position or His at the base position. Z is from the screen (trimmed domain against the full-length model); aligned counts the screen’s equivalences inside the kept span, used for the fit (THEMIS2 74 of 74, THEMIS 67 of 71, GAREM1 79 of 79). †, no residue at the third position. Right: THEMIS CABIT 1 in full (Pfam boundaries) in the same orientation and at the same scale as the THEMIS column, the kept span dark and the rest pale; CAPN7 not drawn. The dashed box is 24 Å across, centred on the member’s catalytic residues, in each pair column. Structures are AlphaFold models. Dashes mark pairs within the triad-rule distances in the model (4.2 Å nucleophile to His, 3.2 Å His to third; the thresholds of Fig. 5), each drawn within one structure; they are not observed hydrogen bonds. The three CABIT regions have no such pair.

**Figure S14. The catalytic site of one member per family.** The side chains at the catalytic positions alone, on one shared camera, each in its domain’s own catalytic frame. Dashes join the nucleophile to the nearer histidine ring nitrogen where within 4.2 Å and the third residue to the other ring nitrogen where within 3.2 Å, the label thresholds of Fig. 5; a missing dash means the distance is longer in the unliganded prediction, not that the contact is absent. Residues: nucleophile/base/third. The third is the residue that orients the histidine where the literature identifies it, otherwise the structural call. †, no residue at the third position (catalytic dyad); §, third position water-mediated; ¶, third position is a backbone carbonyl (no side chain drawn); ‡, third position contested; the structural call is drawn; *, third position from the model geometry only (no literature). Structures are AlphaFold models.

**Figure S15. Functional and geometric third residues.** Domains whose functional third differs from the third found in the model geometry (the open markers of Fig. 5), one per row, grouped by kind. Filled: the third found in the model geometry; open and joined by a line: the functional third (Table S1) where it is another residue, as the side-chain O/N or, for VASH1 and VASH2, the backbone carbonyl O. Distance from the histidine’s far ring N, as in Fig. 5a. Dyads, the contested LRAT and thirds not established have no second marker; TNFAIP3 has no third in the model geometry. Colour, family. AlphaFold models.

**Figure S16. OTU domains.** (a) Nucleophile–His (tip atom to the nearer His ring N) and His–third distances in the AlphaFold models of the 18 OTU domains (the third is the residue found in the model geometry), sorted by nucleophile–His; dashed lines at 4.2 and 3.2 Å, the label thresholds of Fig. 5. Open markers: the same distance in the ubiquitin-bound crystal in b (OTULIN measured from Cβ, the crystal residue being Ala; OTUB1 from Ser Oγ). (b) Each model superposed on a ubiquitin-bound crystal of the same protein (Kabsch on CA of the same residues, pairs over 2.5 Å dropped after a first pass), viewed in the model’s catalytic frame; above, the fold (model in the OTU colour, crystal grey, the last six residues of the ubiquitin at the active site mid grey; scale shared with the other pair figures); below, the nucleophile, base and functional third (model in the position colours, crystal paler and thinner, ubiquitin residues 75-76 grey, with the probe or linker atoms where the crystal has them; site scale shared with the other pair figures). Residues: model above, crystal below. Crystals: OTULIN 3ZNZ, C129A, Met1-linked diubiquitin; OTUD7B 5LRV, wild type, K11-linked diubiquitin with a non-hydrolysable linkage; TNFAIP3 5LRX, wild type, ubiquitin propargylamide bound covalently to Cys103; OTUB1 4DDG, C91S, with UbcH5b∼Ub and free Ub (OTUB1 fused to UbcH5b in one chain, author numbers +1000). (c) Models with no ubiquitin-bound crystal, site level: OTUD7A, ZRANB1, OTULINL, and VRTN (no histidine) on TNFAIP3, the relative that mapped it (as Fig. S23). Functional thirds as in Table S1; an en dash marks no residue. In b and c the model’s residues (VRTN’s in the last panel of c) are named in the colours of their positions. The dashed box in b is 24 Å across, centred on the model’s catalytic residues. Geometry only; no activity claim. Dashes mark pairs within the triad-rule distances (4.2 Å nucleophile to His, 3.2 Å His to third; the thresholds of Fig. 5), drawn within the model and, thinner, within the crystal; they are not observed hydrogen bonds.

**Figure S17. The Asp at nucleophile−3 in OTU domains.** Sixteen OTU domains carry it (annotated as an active-site residue by UniProt in 15 of them, not in OTULINL). Each panel: the AlphaFold model, viewed in its catalytic frame tilted by the smallest amount that leaves the Cys and His side chains unhidden, centred on the Asp and the Cys loop, one scale for all 16. Asp green, the nucleophile (Cys; Asp139 in OTULINL) in the nucleophile colour, His in the base colour, backbone of Cys−2 and Cys−1 grey, the side chain at Cys+3 dark grey; dashes: the closest carboxylate O contact to the Cys−1 backbone N and to the Cys+3 side chain. Below: those distances. Residues are named in the colours of the key. In all 16 the Asp lies on the side of the histidine that the nucleophile uses, 5.4–6.4 Å from the nucleophile. The Cys+3 partner is Arg or Lys in 11 and His in the four A20-subfamily members; YOD1 has Thr. ZRANB1 has Ala at −3 and VRTN no histidine. The OTU oxyanion hole is formed by backbone amides of this loop (Komander and Barford, 2008). Geometry only.

**Figure S18. Sequence logos around the catalytic histidine.** (a, b) Sequence logos of the residues around the catalytic histidine of the 170 human papain-fold domains. Each domain is anchored on its own catalytic histidine. That register is structural, not assumed: the position onto which a class-A partner’s His+1 maps is the domain’s own His+1 in 115 of 115 class-A domains, every partner agreeing, and a column-by-column comparison against DALI-aligned columns built through USP7 gives identical His and His+1 columns in all 99 class-A domains that could be compared; the only six that differ there are the six ATG4 and UFSP domains. Columns upstream of about His-3 diverge through insertions and are not structurally registered. Letter height is information content in bits (Schneider small-sample correction), scaled by the fraction of the group with a residue in that column. Colours group the residues by chemistry: green polar and small, blue basic, red acidic, dark grey hydrophobic. The shaded column is gatekeeper position 1 (His+1); the pale column is the nucleophile. AlphaFold models, trimmed catalytic domains. In (a) the panels are the five histidine classes. In class E the histidine comes from the other backbone position, so the shaded column is not gatekeeper position 1 for those six domains: there it is Ala or Ser (ATG4B Ala263, UFSP2 Ala405). Classes C and D are circularly permuted, which DALI cannot align in order, so their register is not confirmed structurally and only the residue identity should be read. In (b) the panels split the domains by whether their family cleaves ubiquitin or a ubiquitin-like modifier (USP, OTU, UCH, Josephin, MINDY1/2, MINDY3/4, SENP, ZUP1, DESI, ATG4, UFSP). An aromatic occupies His+1 in 93 of 99 domains of those families and 12 of 61 of the rest; 8 of the 12 are the PLAAT/LRAT acyltransferases, 3 are C39-like (BIVM, GUCD1, ACTMAP) and 1 is FBXO21. The six modifier-family domains without one are ATG4A and ATG4B (Thr), DESI1 (Thr), DESI2 (Ser), MINDY3 (Leu) and ZUP1 (Ser). In ATG4C, ATG4D, UFSP1 and UFSP2 the His+1 Tyr does not line the groove; their gatekeeper position is elsewhere. ATG4 and UFSP are counted with the modifier proteases although LC3B and UFM1 end Phe-Gly and Val-Gly; DESI2 is counted with DESI1, a deubiquitylase (Kaisari *et al*., 2026). The family-level calls are from the literature and are not measured here. (c) Sequence logos anchored on the second aromatic position, the position shared by ATG4A Trp145, ATG4B Trp142, ATG4C Trp231, ATG4D Trp246, UFSP1 Trp90, UFSP2 Trp350 and ZUP1 Trp423, whose mutual DALI equivalence is reciprocal and unanimous. This is gatekeeper position 2, not gatekeeper position 1. In every other domain the column is placed by carrying that position in from those seven at Z ≥ 4.5 and taking the modal mapped residue; the 70 domains no reference reaches at that threshold, which include all UCH, SENP and PLAAT/LRAT domains and 17 of the 18 OTU domains, are absent, so the figure says nothing about them; OTUB1 is placed (Glu214) from ZUP1 alone, at Z 4.5. Carrying the position from the six ATG4 and UFSP references into every partner at Z ≥ 4.5 gives 489 class-A mappings holding Gln 234, Gly 148 and an aromatic 30, so an aromatic here is uncommon outside those seven. The C39-like domains, the nearest structural neighbours of ZUP1 and UFSP, are shown at this position in Fig. S19. USP39, which is placed (Gln316) but has no catalytic histidine and so no histidine class, is in neither panel. Letter height, colours and the shaded column are as in panels a and b. AlphaFold models. Columns where more than 5% of a group has no residue: a B His-7 5%; a B His-6 5%; a B His-5 5%; a B His-4 5%; a B His-3 5%; a B His-2 5%.

**Figure S19. Gatekeeper positions 1 and 2 by family, part 1.** Gatekeeper positions 1 and 2, family by family: the ubiquitin and ubiquitin-like modifier proteases, then the C39-like domains, SENP and PLAAT/LRAT (continued in Fig. S20). Each row is one family: on the left its name and how many members are placed at each position (n/N = carried at Z ≥ 4.5; by His+1 = the residue after the catalytic histidine, a sequence rule, used only where no class A partner reaches the domain at Z ≥ 4.5; 2nd step = carried on from domains already placed). The two windows run from four residues before to four after each position (shaded). Families with at least eight members placed by the first rules are drawn as sequence logos in bits with the small-sample correction, scaled by occupancy (scale bar 2 bits); otherwise each member is a line, its two positions side by side. Colours group residues by chemistry: green polar and small, blue basic, red acidic, dark grey hydrophobic; Ile is drawn as a serif I so it stays legible when short. Right: whether the family cleaves ubiquitin or a ubiquitin-like modifier, with the residues before the scissile bond, or what it acts on instead, as reported for the family; DESI1 is a deubiquitylase (Kaisari *et al*., 2026), DESI2 unresolved. Gatekeeper position 1 is the residue the 115 class A domains carry onto one another as their His+1; in ATG4 and UFSP it lies 18 to 24 residues before their own His+1 position. Gatekeeper position 2 is the position of ATG4A Trp145, ATG4B Trp142, ATG4C Trp231, ATG4D Trp246, UFSP1 Trp90, UFSP2 Trp350 and ZUP1 Trp423. The own-His+1 rule is known to fail in ATG4 and UFSP; in PLAAT/LRAT, DESI and MKRN2OS/TMEM222 below the Z 4.5 mapping threshold, the 2 ≤ Z < 4.5 DALI tier aligns gatekeeper position 1 with the residue before the histidine instead, an exploratory correspondence, not an assignment. AlphaFold models, trimmed catalytic domains.

**Figure S20. Gatekeeper positions 1 and 2 by family, part 2.** Gatekeeper positions 1 and 2, family by family: calpain, cathepsin and the families placed at gatekeeper position 1 by their own His+1 only (continues Fig. S19). At gatekeeper position 2 all 13 cathepsins and 10 of the 14 placed calpains carry a glycine, at the position of papain Gly65 in its Gly65-Gly66 pair; the other four calpains carry CAPN10 Ala167, CAPN13 Tyr185, CAPN14 Ser194 and CAPN15 Ala641. Each row is one family: on the left its name and how many members are placed at each position (n/N = carried at Z ≥ 4.5; by His+1 = the residue after the catalytic histidine, a sequence rule, used only where no class A partner reaches the domain at Z ≥ 4.5; 2nd step = carried on from domains already placed). The two windows run from four residues before to four after each position (shaded). Families with at least eight members placed by the first rules are drawn as sequence logos in bits with the small-sample correction, scaled by occupancy (scale bar 2 bits); otherwise each member is a line, its two positions side by side. Colours group residues by chemistry: green polar and small, blue basic, red acidic, dark grey hydrophobic; Ile is drawn as a serif I so it stays legible when short. Right: whether the family cleaves ubiquitin or a ubiquitin-like modifier, with the residues before the scissile bond, or what it acts on instead, as reported for the family; DESI1 is a deubiquitylase (Kaisari *et al*., 2026), DESI2 unresolved. Gatekeeper position 1 is the residue the 115 class A domains carry onto one another as their His+1; in ATG4 and UFSP it lies 18 to 24 residues before their own His+1 position. Gatekeeper position 2 is the position of ATG4A Trp145, ATG4B Trp142, ATG4C Trp231, ATG4D Trp246, UFSP1 Trp90, UFSP2 Trp350 and ZUP1 Trp423. The own-His+1 rule is known to fail in ATG4 and UFSP; in PLAAT/LRAT, DESI and MKRN2OS/TMEM222 below the Z 4.5 mapping threshold, the 2 ≤ Z < 4.5 DALI tier aligns gatekeeper position 1 with the residue before the histidine instead, an exploratory correspondence, not an assignment. AlphaFold models, trimmed catalytic domains.

**Figure S21. The C39-like domains.** ACTMAP with its substrate (a, b), and human GUCD1 with its Arabidopsis homologue GC1 (AtGC1) (c to f). ACTMAP, a C39-like domain, with β-actin, the substrate it processes (Haahr *et al*., 2022). (a) To examine how β-actin might engage ACTMAP, we modelled the full-length proteins using AlphaFold 3. The model shown is the top-ranked of five models of full-length ACTMAP with β-actin (ipTM 0.82 to 0.84), and it is used for which residues line the site; the distances below describe the predicted poses and do not establish a productive catalytic arrangement. Only the confident region is drawn, ACTMAP 93 to 346 (mean pLDDT 90.4, the domain cut used throughout this work); 1 to 92 and 347 to 351 read 35.7 and 43.9 and are omitted. Left, the fold, ACTMAP in the C39-like family colour and actin in the substrate grey, with the dashed square marking the 24 Å catalytic region; right, that region in the CA-anchored catalytic frame used in Fig. 6, Cys132 and His234 in the nucleophile and base colours, Trp235 at gatekeeper position 1 in blue, Glu169 at gatekeeper position 2 in orange, and actin Met1 to Asp3 in grey. ACTMAP removes the acetylated N-terminal methionine of β-actin, so the scissile bond is Met1-Asp2 and the substrate continues on the primed side, the reverse of the modifier proteases; which subsites the two positions reach is shown in panel b. The models place Met1 in the pocket but not in a reactive pose: Cys132 sits against the Met1 side chain (SG to CG 3.3 to 3.4 Å) rather than the scissile carbonyl (4.4 to 4.7 Å), and His234 is 5.5 to 5.7 Å from the Asp2 nitrogen. AlphaFold cannot place the N-terminal acetyl group, which is the mark the enzyme reads, and the five models come from one seed. Drawn at the fold half-height of panels d to f (36.2 Å) and the site half-height shared with Fig. 6 and the other pair figures (8.66 Å). (b) Which substrate positions each gatekeeper position reaches, on the grid of Fig. 6 panel b: a filled circle means at least one atom of that enzyme residue lies within 4.5 Å of at least one atom of that substrate residue. The top three rows are crystals from that panel: ZUP1 and UFSP2, the two modifier proteases ACTMAP was superposed on, and ATG4B, their close relative. 6FGE and 5XDA end at the modifier’s P1 (no primed residues); 2Z0E is human ATG4B with rat LC3B 1 to 124 (UniProt Q62625), modelled to Ala122, so it has two primed residues, Thr121 and Ala122, where human LC3B has Met121 and Lys122; P5 to P1 are identical in rat and human. Leu123 and Ala124 are not modelled (dash). 2ZZP, the same complex with Cys74Ser, gives Trp142 3.94 Å from Thr121. The bottom row is ACTMAP, a prediction throughout (white centres). Met1 shares the P1 column because superposing ACTMAP on ZUP1 and on UFSP2 through the DALI equivalences puts actin Met1 on the modifier’s P1 within 0.6 to 0.8 Å; Asp2 to Asp4 are drawn beyond the scissile line because nothing past Met1 corresponds to the modifier tail, each actin residue after it lying further from the modifier’s P1. Both positions reach Met1 in all five models of full-length ACTMAP (Trp235 only through one indole edge against the Met1 methyl, 3.67 to 4.13 Å; Glu169 3.86 to 4.04 Å) and neither reaches Asp2 to Asp4 (7.5 Å or more); in a second run on ACTMAP 71 to 351 they reach Met1 in three and four of five models. So in the modifier rows gatekeeper position 2 reaches P1 to P3, and in ATG4B also P1’ (Trp142 3.89 Å from rat Thr121), while gatekeeper position 1 reaches P2 (ATG4B, UFSP2) or nothing (ZUP1); in ACTMAP both meet the one substrate residue on the non-primed side. Arabidopsis GC1 (AtGC1) is the protein for which guanylyl cyclase activity was reported (Ludidi and Gehring, 2003) and of which GUCD1 is the human homologue. (c) DALI Z of the AlphaFold model of AtGC1 (UniProt Q8L870, whole chain) as the query against the 170 human domains, ranked; the first 60 of 125 hits drawn, coloured by family; dashed line: end of the C39-like block. The three C39-like domains are the top three hits (GUCD1 Z 29.4, ACTMAP 13.8, BIVM 12.1); the best match outside them is UFSP1 (Z 11.8). Against six adenylyl and guanylyl cyclase catalytic domains (PDB 1AZS chains A and B, 2W01, 3ET6, 3UVJ chains A and B) the AtGC1 model returns no alignment, nor do two of those domains (3UVJ chain A and 2W01) used as queries against it, whereas 3UVJ chain A matches the other five at Z 20.3–25.0. (d–f) GUCD1 (AlphaFold model, C39-like colour), AtGC1 (AlphaFold model, grey; residues 1–56, which have no counterpart in GUCD1, dark grey, with the guanylyl cyclase motif of Ludidi and Gehring, residues 32–45, red) and the two superposed on the Cα atoms of their sequence-aligned residues (157 of 183 pairs within 4 Å, rmsd 0.72 Å; Kabsch, pre-applied); the folds in one orientation, GUCD1’s catalytic frame turned by 50° so that the N-terminal segment of AtGC1 lies in the plane of the page, and at one scale, set by that segment. The dashed box is 24 Å across, centred on GUCD1’s catalytic residues. Residues 1–45 of AtGC1 are of low confidence in the model (mean pLDDT 38 for residues 1–31 and 48 for the motif, against 90 for residues 57–267), so where they are drawn is arbitrary. Below: the residues at the equivalent positions, in GUCD1’s catalytic frame, at the site scale shared with the other pair figures: Cys, His and the third residue in the position colours, the Gln six residues before the Cys and the aromatic after the His dark grey; in f, GUCD1 full and AtGC1 paler and thinner (residues: GUCD1 first, AtGC1 second). Dashes mark pairs within the triad-rule distances (4.2 Å nucleophile to His, 3.2 Å His to third), drawn within each model (GUCD1 3.53 and 2.76 Å; AtGC1 3.50 and 2.73 Å); they are not observed hydrogen bonds. Residues are named in the colours of their positions. AlphaFold models; no activity is implied.

**Figure S22. Substituted catalytic sites, part 1 (histidine, serine or threonine at the mapped base position).** Each domain is superposed on the intact relative used to map its catalytic positions, using their DALI structural equivalences, and viewed in the relative’s catalytic frame. Above, fold views show the relative in grey and the domain in its family colour, at a common scale. Below, residues at the nucleophile, base and third positions are shown in the position colours for the domain and paler and thinner for the relative. The domain’s residues are named in the colours of their positions. All site views share the site scale of Fig. S23 and the other pair figures. The USP18–PAN2 site view is turned 45° in the plane of the page so that it fits. Footers list the domain’s residues at the mapped positions, followed by those of the relative and the distance from the nucleophile-position Cα to the nearest cysteine SG atom. A square before each line shows that protein’s colour. An en dash indicates that no residue was mapped. Z denotes the DALI Z-score of the alignment used for mapping. Positions were transferred through structural equivalences rather than sequence alignment. Dashes connect atom pairs within the triad-rule distances in the model: 4.2 Å between the nucleophile and histidine and 3.2 Å between histidine and the third residue (Fig. 5). Each dash connects atoms within one structure; thinner dashes belong to the relative. A domain without dashes has no pair within the rule. These distance-based connections do not establish observed hydrogen bonds. Domains are grouped by the residue occupying the mapped base position; this is a structural description, not an activity classification. The remaining six domains are shown in Fig. S23. CAPN6 and USP39 are also shown in Fig. 7b, and the conservation of the three positions across orthologues is summarised in Fig. 7c and given in Table S1. Each dashed box is 24 Å across and centred on the residues shown in the site view. All structures are AlphaFold models.

**Figure S23. Substituted catalytic sites, part 2 (no histidine, serine or threonine at the base position).** Each domain is superposed on the intact relative that mapped its positions, on their DALI structural equivalences (Kabsch, pre-applied), and viewed in the relative’s catalytic frame; above, the fold (relative grey, domain in its family colour; one scale for all panels, shared with the other pair figures); below, the residues at the nucleophile, base and third positions (domain in the position colours, relative paler and thinner); site scale shared with Fig. S22 and the other pair figures. The domain’s residues are named in the colours of their positions. Footers: the domain’s residues at the mapped positions (en dash: none mapped), then the relative’s, then the distance from the nucleophile-position CA to the nearest cysteine SG. A square before each line shows that protein’s colour. Z is the DALI Z of the mapping. Positions are mapped through the DALI equivalences, not by sequence. Blocks are cut on what occupies the base position; this describes the sites and makes no activity claim. The dashed box is 24 Å across, centred on the residues shown in the site panel, in every panel. AlphaFold models. Dashes mark pairs within the triad-rule distances in the model (4.2 Å nucleophile to His, 3.2 Å His to third; the thresholds of Fig. 5), each drawn within one structure; they are not observed hydrogen bonds. The thinner dashes belong to the relative; a domain without dashes has no pair within the rule.

**Figure S24. Four domains with serine at the nucleophile position.** Each has a histidine and third residue at the site (Table S1) and is shown beside the cysteine member of its own family (CTSL, LRAT). Each column: the serine domain superposed on the cysteine member on their DALI structural equivalences (Kabsch, pre-applied), viewed in the cysteine member’s catalytic frame; above, the fold (cysteine member grey, serine domain in its family colour; scale shared with the other pair figures); below, the side chains at the nucleophile, base and third positions found in the model geometry (serine domain in the position colours, cysteine member paler and thinner; site scale shared with the other pair figures). Residues: cysteine member above, serine domain below. A square before each line shows that protein’s colour. The second protein’s residues are named in the colours of their positions. Distances: the serine domain’s nucleophile-His and His-third, with the difference from the median of the family’s cysteine members (header). The positions are those found in the models; functional calls are in Table S1. Geometry only; no activity claim. The dashed box is 24 Å across, centred on the cysteine member’s catalytic residues, in every panel. Structures are AlphaFold models. Dashes mark pairs within the triad-rule distances in the model (4.2 Å nucleophile to His, 3.2 Å His to third; the thresholds of Fig. 5), each drawn within one structure; they are not observed hydrogen bonds.

**Figure S25. The MINDY3/4 family: MINDY3 and MINDY4B, each beside MINDY4.** Each column: the partner superposed on MINDY4 on their DALI structural equivalences (Kabsch, pre-applied), viewed in MINDY4’s catalytic frame; above, the fold (MINDY4 grey, partner in the family colour; scale shared with the other pair figures); below, the residues at the nucleophile, base and third positions (partner in the position colours, MINDY4 paler and thinner; site scale shared with the other pair figures), with the residue at the oxyanion-hole position drawn whole in dark grey (MINDY4 Gln450 and the residue DALI-equivalent to it, MINDY3 Gln45 and MINDY4B Val141). For MINDY3 and MINDY4 the three positions are those found in the model geometry; MINDY4B has Arg147 at the nucleophile position and no histidine, and its residues are those DALI-equivalent to MINDY4’s (Asn373 at the base position, Ser400 at the third). Dashes: nucleophile to the nearer histidine ring nitrogen where within 4.2 Å, and the third residue to the other ring nitrogen where within 3.2 Å. In the models Asn386 occupies the third position of MINDY3 (2.82 Å from His287) as Asp704 does in MINDY4 (2.90 Å from His677). Armstrong et al. (EMBO Rep. 2026) report that MINDY3 N386A remains as active as wild type and that Gln45 is required, so occupancy of the third position in a model does not by itself indicate a catalytic role. MINDY4B is also shown in Fig. S23. Residues: nucleophile/base/third, MINDY4 above, partner below; distances MINDY4 / partner. A square before each line shows that protein’s colour. The second protein’s residues are named in the colours of their positions. The dashed box is 24 Å across, centred on MINDY4’s catalytic residues, in every panel. Structures are AlphaFold models. Dashes mark pairs within the triad-rule distances in the model (4.2 Å nucleophile to His, 3.2 Å His to third; the thresholds of Fig. 5), each drawn within one structure; they are not observed hydrogen bonds.

**Figure S26. USP7 and three USPs reported inactive in 2023.** USP7 against the three USPs listed inactive in 2023 (Ozhelvaci and Steczkiewicz, 2023, Table S2) that keep an intact Cys-His. Each column: the partner superposed on USP7 on their DALI structural equivalences (Kabsch, pre-applied), viewed in USP7’s catalytic frame; above, the fold (USP7 grey, partner in its family colour; scale shared with the other pair figures); below, the catalytic side chains (partner in the position colours, USP7 paler and thinner; site scale shared with the other pair figures). Residues: nucleophile/base/third, USP7 above, partner below; fourth: the Asp after the third (USP7 above / partner). A square before each line shows that protein’s colour. The second protein’s residues are named in the colours of their positions. USP53 and USP54 have since been reported active (Wendrich *et al*., 2025); USP50 has no third or fourth residue (Keijzer *et al*., 2024). †, no residue at the third position. The dashed box is 24 Å across, centred on USP7’s catalytic residues, in every panel. Structures are AlphaFold models. Dashes mark pairs within the triad-rule distances in the model (4.2 Å nucleophile to His, 3.2 Å His to third; the thresholds of Fig. 5), each drawn within one structure; they are not observed hydrogen bonds.

**Figure S27. C14orf28 is a USP-family domain.** (a) Fraction of the 55 USP-family domains at DALI Z ≥ 8 that align each C14orf28 residue (DALI structural equivalences). Red: the extension (30-54, 119-129), the sheet that no USP aligns apart from residues at its ends, boundaries set by inspection. Ticks: the catalytic Cys57, His265 and Asp280; Tyr266 follows the His and Gly281 the Asp. Below: InterPro and Pfam annotations (retrieved 6 Nov 2026); neither assigns a USP domain. (b) Left: DALI Z of C14orf28 to each USP-family domain, ranked. Right: C14orf28 superposed on USP26 (highest Z; no deposited structure), USP35 (highest-Z neighbour with a ubiquitin-bound crystal) and CYLD on their DALI equivalences (Kabsch, pre-applied), above, the fold (USP grey, C14orf28 in the USP colour with the extension red; C14orf28 in the conventional USP orientation, fingers left; dashed box 24 Å, centred on the USP’s catalytic residues; one scale for the three, smaller than in the other pair figures so that the fingers fit); below, the catalytic side chains, viewed in the USP’s catalytic frame (C14orf28 in the position colours, USP paler and thinner). Residues: USP above, C14orf28 below; fourth: the residue after the third. A square before each line shows that protein’s colour. (c) C14orf28 placed into four structures of its neighbours with a bound modifier (5TXK, 2Y5B, 9ZFO, 7P99), by two fits: C14orf28 onto the neighbour’s AlphaFold model on their DALI equivalences (201-231 residues, rmsd 3.7-3.95 Å), then that model onto the deposited neighbour (residue numbers, 0.35-0.99 Å). C14orf28 in the USP colour, extension red, modifier blue; neighbour not drawn. C14orf28 in the same orientation as in b; one scale for the four panels. Below: C14orf28 heavy atoms within 3 Å of the modifier; at this fit precision these are approximate. 5TXK is C450S; 7P99 SUMO2 is from Peromyscus. Structures are AlphaFold models except where stated. Geometry only; no activity claim. Dashes mark pairs within the triad-rule distances in the model (4.2 Å nucleophile to His, 3.2 Å His to third; the thresholds of Fig. 5), each drawn within one structure; they are not observed hydrogen bonds.

**Figure S28. AlphaFold 3 models of C14orf28 with ubiquitin.** AlphaFold 3 (AlphaFold Server) models of C14orf28 with ubiquitin, with two USP controls and a negative control. (a) the ubiquitin of all five models of each of three runs, overlaid on the protein of the first after superposing the protein on its CA with pLDDT ≥ 80 (C14orf28 extension red; residues with pLDDT < 50, the USP35 and USP26 insertions, not drawn); one scale for the three panels; C14orf28 in the conventional USP orientation, fingers left, as in Fig. S27; USP35 and USP26 as placed on C14orf28 there. The count above each panel gives how many of the fifteen reached ipTM ≥ 0.5; those are drawn blue and the rest grey, so a ubiquitin modelled away from the catalytic site can be read against its own ipTM. Body spread is the ubiquitin CA rmsd of each drawn model to the first, over all fifteen, so it includes the models below the ipTM threshold. (b) Ubiquitin with its full C terminus (Ub 1–76) and with the C-terminal Gly-Gly removed (Ub 1–74), drawn as in (c) and (d). The Ub 1–76 row shows the same fifteen models as (a); C14orf28 has 12 such runs in all, the three drawn being the first three in run order, and over all 60 models 50 reach ipTM ≥ 0.5. The footer gives the ubiquitin C-terminal carbon (Gly76, or Arg74 for Ub 1–74) to the catalytic Cys over the models reaching ipTM ≥ 0.5; carbonic anhydrase II, the negative control, has no catalytic Cys. USP35 423–944 is the 5TXK construct with native Cys450 (the crystal is C450S) and its models match the crystal ubiquitin within 0.6–0.8 Å CA rmsd; USP26 has no deposited structure. Note that USP35 models reach the ipTM threshold with Ub 1–74 as with Ub 1–76 while placing its truncated C terminus 7 Å from the catalytic Cys, whereas no C14orf28 model reaches ipTM ≥ 0.5 without the Gly-Gly. One seed per run. Model observations only; no binding or activity claim. (c, d) C14orf28 1–310, USP35 423–944 and each modifier’s cognate human protease (SENP8, SENP1, USPL1, USP18, UFSP2, ATG4B, USP36) with mature ubiquitin-like modifiers (c) and with their precursors, from UniProt residue 1 through the C-terminal propeptide (d; pro-FUBI is the FAU FUBI-eS30 fusion 1–133; FAT10 has no propeptide). Under each modifier, its P2–P1 residues (the bond after P1 is the one cleaved) and, for a precursor, the number of residues past P1. Each cell shows the ipTM of every model, one column of five dots per run (one seed per run); filled, ipTM ≥ 0.5 (dashed line); open, below. Above each cell, models with ipTM ≥ 0.5 of all models; below, the largest modifier body spread among them (modifier CA rmsd, pLDDT ≥ 70, to the pair’s first model reaching ipTM ≥ 0.5 after superposing the enzyme on CA with pLDDT ≥ 80). ‘not run’: no job; ‘protease not known’: no deconjugase has been described, which is the case for FAT10. Where models reach ipTM ≥ 0.5 but the modifier is bound away from the catalytic site, the footer gives the shortest P1-to-nucleophile distance instead of a body spread. Dot colour: enzyme family as Fig. S1. Every graph in (b) to (d) is drawn at the same size, which is also the size used in Fig. S29. The Gly-Gly specificity control, and USP35 against those modifiers, are in Fig. S29. Values per pair, including the P1 carbonyl to Cys distance and the modifier pLDDT, in Table S6.

**Figure S29. AlphaFold 3 models of C14orf28 and USP35 with other Gly-Gly proteins.** AlphaFold 3 (AlphaFold Server) models of C14orf28 1–310 and USP35 423–944 with the human proteins outside the ubiquitin-like set whose mature chain also ends Gly-Gly, from a scan of all 20,429 reviewed human sequences in which only nine of 60–200 aa do so: histone H4, OXLD1 and persephin lie outside the ubiquitin fold, while URM1 and MOCS2A are beta-grasp sulfur carriers of the MoaD/ThiS family. Mature chains from UniProt CHAIN. Each cell shows the ipTM of every model, one column of five dots per run (three runs, one seed each); filled, ipTM ≥ 0.5 (dashed line); open, below. Above each cell, models with ipTM ≥ 0.5 of all models; below, the largest modifier body spread among them, or the mean modifier pLDDT where too few modifier residues are ordered to measure one. Read every cell against that pLDDT: H4 and OXLD1 were poorly modelled in these predictions (mean pLDDT 36–44, with 0–10% of residues at pLDDT ≥ 70), so neither their models reaching the ipTM threshold nor the lack of them bears on a folded protein, and persephin (60–62) is the only negative that is even partly folded. C14orf28 gives models reaching ipTM ≥ 0.5 with both beta-grasp carriers in 15 of 15 while USP35 gives none. Graphs are drawn at the size used in Fig. S28. Model observations only; no binding, cleavage or activity is implied. Values per pair in Table S6.

**Figure S30. The five positions by family.** One row per family, with its number of domains. Bars are divided by what occupies each position, as in Fig. 8b. Third: the functional third of Table S1; “none or no histidine” includes reported dyads. Gatekeeper position 1: the residue after the histidine in the 115 majority-position domains. In the six ATG4 and UFSP domains it is the residue carried to that position by the structural equivalences (ATG4A Ala264, ATG4B Ala263, ATG4C Ser330, ATG4D Ser341, UFSP1 Ser147, UFSP2 Ala405), because the residue after their histidine lies about 10 Å from the site. Gatekeeper position 2: as placed in Table S1, in the 121 domains with a tested histidine. “Histidine not tested” (hatched): the histidine position was not tested, so neither gatekeeper position is assigned. AlphaFold models.

## Supplementary table legend

**Table S1. Catalytic sites of the 170 human papain-fold domains.** One row per domain, 49 columns in nine blocks. *Domain*: gene, UniProt accession, family, domain span, residues and mean pLDDT. *Activity*: whether reported active by Ozhelvaci and Steczkiewicz (2023), and for the 22 reported inactive, the call made here and its basis. *Mapping*: the UniProt active site, the mapped site, the domain it was mapped from with the Z, aligned residues, RMSD and identity of that alignment, and the residue and status of the nucleophile position. *Geometry (model)*: base and third residue found in the model, nucleophile to histidine and histidine to third distances, the Cβ-to-Cβ distances between the nucleophile and base positions and between the histidine and the geometric third, the arrangement, the annotated or aligned third with its distance and what it is measured to, whether the geometric and annotated thirds agree, and for unresolved or degraded sites the third candidates and the nearest cysteine and histidine. *Literature*: the functional third, its kind, the evidence and the citation. *Behind the histidine*: the nearest polar residue and the nearest carboxylate or amide behind the histidine, with distances. *Substrate groove*: the residue after the histidine, gatekeeper position 2 and how it was assigned. *Orthologues*: number of one-to-one orthologues (Ensembl release 116) and conservation of the nucleophile, base and third positions. *Note*: remarks on individual domains. Distances are from AlphaFold models. Column definitions are given in the second sheet of the file.

## Methods

### Structures and domain boundaries

Models were taken from the AlphaFold Protein Structure Database (v6) for 169 proteins, choosing the entry whose sequence equals canonical UniProt and checking each model residue by residue; USP34 was modelled with AlphaFold 3 (Abramson *et al*., 2024).

Catalytic domains were first cut from TED consensus domains and Gene3D, SUPERFAMILY or Pfam assignments (Pandurangan *et al*., 2019; Mistry *et al*., 2021; Sillitoe *et al*., 2021; Lau *et al*., 2024), then reviewed by eye for all 170 in ChimeraX 1.10 (Meng *et al*., 2023). A segment was kept when it packed against the rest of the cut, judged by the fraction of its residues in contact with the remainder of the domain; confirmed insertions made 4–37% contacts and packed elements 64% or more. High pLDDT alone was not taken as evidence of packing. The structure files are the reference for every boundary; spans are recorded in a single table reconciled residue by residue against them (Table S2). 69 of 170 domains are discontinuous.

The set was also checked against MEROPS (human peptidases of clans CA, CE and CP; Rawlings et al., 2018). Every entry is in the 170 except pseudogenes, the USP17-like paralogues, USP41, SENP4 and two unnamed USP-family entries (C19.072 and C19.974, the latter a non-peptidase homologue). Human cysteine peptidases of other clans (the caspases, legumain, PIGK and separase of clan CD; PGPEP1 of clan CF; clans PB, PC and PD) are outside the papain fold and outside this set.

### Structural comparison

All pairs were compared with DaliLite v5 in matrix mode (Holm, 2020; Holm, 2022), for trimmed domains and for full-length proteins. Families were assigned from UniProt family annotation (UniProt Consortium, 2025), re-partitioned where the DALI matrix separates labelled groups (ATG4, UFSP, ZUP1 and C39-like; the two MINDY families) and extended to domains without a histidine by their best DALI hits. Trees were built by UPGMA on d = 1 − Z/√(Zᵢᵢ Zⱼⱼ). The Z matrices were symmetrised by taking the arithmetic mean of reciprocal entries before normalisation and clustering; the trimmed and full-length matrices written by DALI were already symmetric. Networks and merge trees use single linkage on the Z matrix. Because pairs below Z 4.5 were not reproducible between runs of the full matrix, the analyses of residue equivalence use pairs at Z ≥ 4.5. Pairwise structural measurements were summarised descriptively, as individual domains contribute to multiple comparisons.

Cross-family structure was tested on the 20 families, leaving out the “other” group and the two unassigned domains (164 domains), by shuffling family labels among domains (4,000 permutations), so that pairs sharing a domain move together; all cross-family pairs were used, with no score cut-off. In the corrected test the score expected for a pair, the product of the two domains’ mean cross-family Z divided by the mean of those means, was subtracted from the observed Z. The set of cross-family pairs and the expected scores were fixed from the observed labels, so the null is conditional on them. The global statistic was the variance, across family pairs holding at least 20 domain pairs, of the mean residual. Each such family pair was then tested one-sided against its own permutation distribution and called elevated at Benjamini–Hochberg q < 0.05. The AlphaFold model of Arabidopsis GC1 (AtGC1; UniProt Q8L870; AlphaFold Protein Structure Database, version 6), from outside the set, was used as a DALI query against the 170 domains. AtGC1 was also compared with the catalytic domains of adenylyl cyclase (PDB 1AZS, chains A and B) and of guanylyl cyclases from Synechocystis (2W01), Chlamydomonas (3ET6) and human (3UVJ, chains A and B), with the human guanylyl cyclase α domain as the query in a positive control against the other five, and with that domain and the Synechocystis domain as queries against AtGC1.

Network figures lay out each connected group separately (Kamada-Kawai followed by a spring layout, with edge length 1/Z); the distance between groups carries no meaning.

### Proteome search

Each of the 170 trimmed domains was searched with DaliLite v5 against the human proteome in the AlphaFold Protein Structure Database (v6, UP000005640; 23,586 models, counting the overlapping fragments into which proteins longer than 2,700 residues are split) (Varadi *et al*., 2022; Bertoni *et al*., 2026). Seventy models of 16 to 29 residues could not be imported. Two more (FLNB and STAB2) were excluded because their 201 and 202 secondary-structure elements exceed what DALI’s WOLF prefilter can read; 23,514 models were searched. Catalytic positions were carried onto each hit through DALI’s equivalences as described below. Hits to proteins outside the set at Z ≥ 4.5 were collected per accession, with the number of querying domains, the best Z and the residues aligned to the nucleophile, base and third positions; the USP17-like paralogues, USP41 and CTSL3P were treated as expected hits.

Candidates were triaged into three tiers. Tier A: Cys or Ser at the mapped nucleophile position together with His at the mapped base position in any hit, or a reciprocal pass together with hits from at least two families of the set. Tier B: not tier A, but found by at least three families or with a best Z of 6 or more. Tier C: the rest. Hits were counted by family, not by query domain, because several members of one family finding the same protein are not independent observations. A reciprocal pass means that searching the candidate’s model back against the 170 trimmed domains returns at least two members, at Z ≥ 4.5, of a family that found it; the reciprocal search was run only for candidates found by at least two domains. Every top-tier candidate was inspected in ChimeraX, searched as a full-length query against the whole proteome, and, for eight of the 11, searched again as the trimmed region that had matched, with boundaries set by inspection (Table S3).

### Catalytic positions

Positions were carried between domains through DALI’s structural equivalences, indexed by residue order in the structure file rather than printed residue numbers. Superpositions between domains of the set used Kabsch fitting on those equivalences, not on sequence alignment. Sequence alignment was used only to match crystal structures to their models, as described below, and to fit AtGC1 to GUCD1 (Fig. S21). The nucleophile position was taken from the UniProt active-site annotation where this named a single Cys, Ser or Thr present in the model (142 domains). Otherwise it was transferred through the structural equivalences from the annotated catalytic residues of the domain’s mapping partner (25 domains). For each domain, the mapping partner was the highest-scoring DALI partner with available structural equivalences and a UniProt active-site annotation, excluding self-comparisons; ties were resolved deterministically by gene name. The selected partners and transferred residues are recorded in Table S1. In VASH1 and VASH2, where neither route gave a position, the first mapped position holding a Cys, Ser or Thr was used, and no position was mapped in ADGB. From the nucleophile position, the base was taken as the nearest histidine ring nitrogen within 7.0 Å and at least six residues from the nucleophile in sequence, and the third as the nearest Asp, Asn, Glu, Gln, His, Ser, Thr or Tyr side-chain O/N within 4.5 Å of the histidine ring nitrogen that the nucleophile does not use (the shared-nitrogen rule); a residue on the nucleophile’s nitrogen occupies the oxyanion-hole position of papain Gln19 and was not taken as a third. Where the base is substituted, a third was reported only if the residue found by geometry and the residue aligned to the partner’s third agreed; otherwise both are listed. No third was reported where the candidate makes no contact with the histidine, or where the nucleophile position holds a residue other than cysteine or serine and the candidate shares its ring nitrogen. Distances between positions are Cβ–Cβ (Cα for glycine) unless stated. Distance thresholds were applied before rounding. Consequently, distances displayed at a threshold may fall marginally outside it at full precision. As controls, the search was required to recover every UniProt-annotated histidine (144 of 144) and was repeated from 5,475 decoy Cys, Ser and Thr residues whose side-chain S or O atom lay at least 10 Å from that of the mapped nucleophile. The same search was applied to the crystal structure of mouse DeSI-1 (PDB 2WP7), using its biological assembly so that both subunits of the dimer were searched. For OTULIN the same distances were measured in the apo and Met1-diubiquitin-bound crystal structures (PDB 3ZNV and 3ZNZ), for every alternate conformation of the residues concerned, with occupancies as deposited. The crystal distances quoted for other OTU domains were measured in the same way from the deposited ubiquitin-bound structures shown in Fig. S16.

Third residues from the literature are recorded separately from the geometric ones, each with its source and a grade of evidence: mutagenesis, structure, orthologue structure, homology, computation, sequence or review, geometry only, or contested in the literature (Table S1).

### Histidine equivalence and orientation

For every pair of domains with a histidine at the base position aligned at Z ≥ 4.5, we recorded whether each histidine is the residue aligned to the other’s, the Cα–Cα distance between the two histidines after superposition, and the distance between imidazole ring centres. Domains whose histidines are equivalent were grouped by connected components; a domain is called off the shared position when it is compared with the largest group and is never equivalent to it. Crystal structures (PDB 2CY7, human ATG4B; 3OQC, mouse UFSP2) were matched to the corresponding models by global sequence alignment and fitted iteratively on Cα pairs within 2 Å, then carried into partner frames through the models’ DALI superpositions. The cores fitted at 0.27 Å over 266 Cα atoms (ATG4B) and 0.39 Å over 189 Cα atoms (UFSP2). These values record the quality of the fit only: both structures predate AlphaFold, so their agreement with the models is not an independent test of prediction.

The orientation angle is between the in-plane external bisector of the nucleophile-facing histidine nitrogen’s two ring bonds and the direction to the nucleophile atom. Which ring nitrogen the nucleophile faces was taken as the nearer of ND1 and NE2 to the nucleophile’s side-chain tip.

### Gatekeeper positions

Gatekeeper position 1 was defined as the residue after the catalytic histidine in the 115 domains whose histidine is at the majority position, and tested by carrying it from each of those domains into every partner at Z ≥ 4.5. Gatekeeper position 2 was defined from the seven tryptophans of ATG4A to D, UFSP1, UFSP2 and ZUP1, whose mutual equivalence is reciprocal in all 42 ordered pairs (Z 10.1 to 47.9), and carried into other domains directly and then, in a second step, from domains already placed. The second step was tested on 92 of the 93 non-reference domains placed directly; OTUB1 had no second-step result. The substrate-bound structures examined here include complexes with native modifiers, substrate analogues and covalent probes, as well as complexes containing catalytic-site substitutions (Table S4). Sequence logos run from seven residues before to seven after the anchoring position in the whole-set logos (Fig. S18), and from four before to four after each position in the family logos (Figs S19, S20). Letter height is information content in bits with the small-sample correction, scaled by the fraction of the group with a residue in that column. In the family logos, families with at least eight members placed are drawn as logos and smaller families one member per line.

Substrate contacts were measured in 22 deposited complexes (Table S4): the shortest distance from the His+1 residue to the P2 residue of the modifier, all-atom and side-chain only. A substrate position was counted as reached when any atom of the enzyme residue lies within 4.5 Å of any atom of that substrate residue. Enzyme residues are quoted with human identities and numbers, mapped from the deposited chain by local sequence alignment to the model.

### Conservation across orthologues

Orthologues were taken from Ensembl Compara, vertebrates release 116 (Yates *et al*., 2026), through the REST homology endpoint, as pairwise protein alignments of each human gene with each orthologue. Only one-to-one orthologues are counted. For each catalytic position the residue in the alignment column of the human residue was read; gaps and unknown residues were not counted. Residue numbers are UniProt’s; where the Ensembl human protein differs from the UniProt sequence (16 genes) each site was located by its unique sequence window. Species were grouped by NCBI lineage; 199 species are represented, 96 of them mammals.

The approach was calibrated before use, against a rule fixed beforehand (median conservation at least 98%, and no family median below 95%). For the 140 domains with a UniProt active-site annotation that are reported active and have a one-to-one orthologue, the 279 nucleophile and base positions are conserved at a median of 100% (mean 99.1%).

Orthology is Ensembl’s, and for families with recent duplications a listed orthologue can be a paralogue; for EPB42 the six fish entries were left out because the gene is reported absent from fish (Sachslehner *et al*., 2024). Ten domains have fewer than 30 one-to-one orthologues (Table S1).

### AlphaFold 3 predictions

Complexes were predicted on the AlphaFold server, one seed per job giving five models, with three jobs per enzyme and partner pair unless stated (Abramson *et al*., 2024). An interface ipTM of at least 0.5 was used as the threshold for grouping the models. For each model we measured the distance from the carbonyl carbon of the modifier’s C-terminal (P1) residue to the catalytic cysteine sulfur, the distances from the His+1 residue and the residue at gatekeeper position 2 to the modifier’s P2 residue (His+1 is gatekeeper position 1 only in class A domains: not in ATG4B and UFSP2, and not tested in SENP1 and SENP8), the mean pLDDT of the modifier, and the spread of the modifier body (the Cα r.m.s.d. of the modifier to the first model reaching ipTM ≥ 0.5 across all jobs for that enzyme and partner pair, over modifier residues with pLDDT ≥ 70 in both models and only where there are at least 20 of them, after superposing the enzyme on its Cα atoms with pLDDT ≥ 80 in both).

Each modifier with a known cognate human protease was also run with it as a positive control (none is known for FAT10), and carbonic anhydrase II was used as a negative control with ubiquitin. Because the five models of a job share one seed, they are related predictions and not independent replicates. The server cannot model the acetyl group of actin’s N terminus or an isopeptide link between two ubiquitins.

### Activity

No activity was measured. Activity calls are those of Ozhelvaci and Steczkiewicz (2023, Table S2). Catalytic positions were assigned without reference to these annotations. Where catalytic geometry is compared by annotation, the reference group comprises the 148 domains not reported inactive in that survey, together with UFSP1, USP53 and USP54, for which peer-reviewed studies have reported activity (151 domains). The ubiquitin esterase activity reported for OTULINL in a preprint (Lacoursiere *et al*., 2026) was considered separately.

### Figures and structure drawings

Structures were drawn in PyMOL 3.1.0 (Schrödinger, 2025) and reviewed interactively in ChimeraX. In pair figures the two domains are superposed on their DALI structural equivalences and viewed in the first domain’s catalytic frame, with one fold scale and one site scale per figure; the dashed box in a fold panel is 24 Å across. In site panels a dash joins the nucleophile’s side-chain tip to the nearer histidine ring nitrogen where the two are within 4.2 Å, and the third residue’s side-chain N or O to the other ring nitrogen where within 3.2 Å. These are the distances used to label outliers in Fig. 5, each dash is drawn within one structure, and a dash is not an observed hydrogen bond. Plots were made with matplotlib (Hunter, 2007).

## Data and code availability

The data and code of this study are deposited at Zenodo in two records. The first (doi:10.5281/zenodo.24424317; data under CC BY 4.0, code under the MIT licence) holds the trimmed structures of 169 of the 170 domains with their boundaries, the all-against-all DALI comparison of the trimmed set as DALI wrote it and the parts of the full-length comparison used here, the output of the proteome search for each query with its hit tables and the two-way tests of the candidates, the catalytic-site, gatekeeper and orthologue-conservation tables, the crystal structures used, the PyMOL scripts and renders behind the structure figures, and the code. The second (doi:10.5281/zenodo.24467402) holds everything made with AlphaFold 3: the AlphaFold Server jobs reported here with their inputs (without the sequence alignments), the USP34 domain, which was cut from one of them, the measurements taken from the models, Tables S5 and S6, and their code. It is under the AlphaFold Server Output Terms of Use, which restrict it to non-commercial use. The AlphaFold Protein Structure Database models of the human proteome that were searched are not redeposited; they are listed by identifier (proteome UP000005640, version 6).

AlphaFold Protein Structure Database models and Protein Data Bank entries are identified by accession in Tables S1 and S4 and in the figure legends. With both records unpacked together, one script runs 190 verification checks covering the reported analyses and regenerates every table and every data figure from the deposited files. The first record alone permits these checks and regenerates Tables 1 and S2 to S4 and every figure except Figs 5, 6, S15, S21, S28 and S29; Table S1, Tables S5 and S6 and these six figures require both records. The figures were drawn in Arial, which cannot be redistributed; without it the code draws them in Liberation Sans, which is included. The DALI comparisons, the AlphaFold predictions and the PyMOL renders are not rerun by the code: their outputs are deposited and the commands are documented.

## Acknowledgements

I.G-S. gratefully acknowledges funding from a Cancer Research UK Career Development Fellowship C62538/A24670.

## Author contributions

I.G-S. conceived the study, performed the analyses and wrote the manuscript.

## Declaration of generative AI and AI-assisted technologies

During the preparation of this work the author used Claude (Anthropic) to assist with writing and running analysis and figure code, and Claude and ChatGPT (OpenAI) to assist with reviewing, drafting and editing the manuscript. The author directed the analyses, reviewed and verified the results and manuscript, and takes full responsibility for the content of the publication.

