## Supplementary Figures S1 to S30 for "A structural atlas of catalytic-site organisation across the human papain fold"

### Figure S1

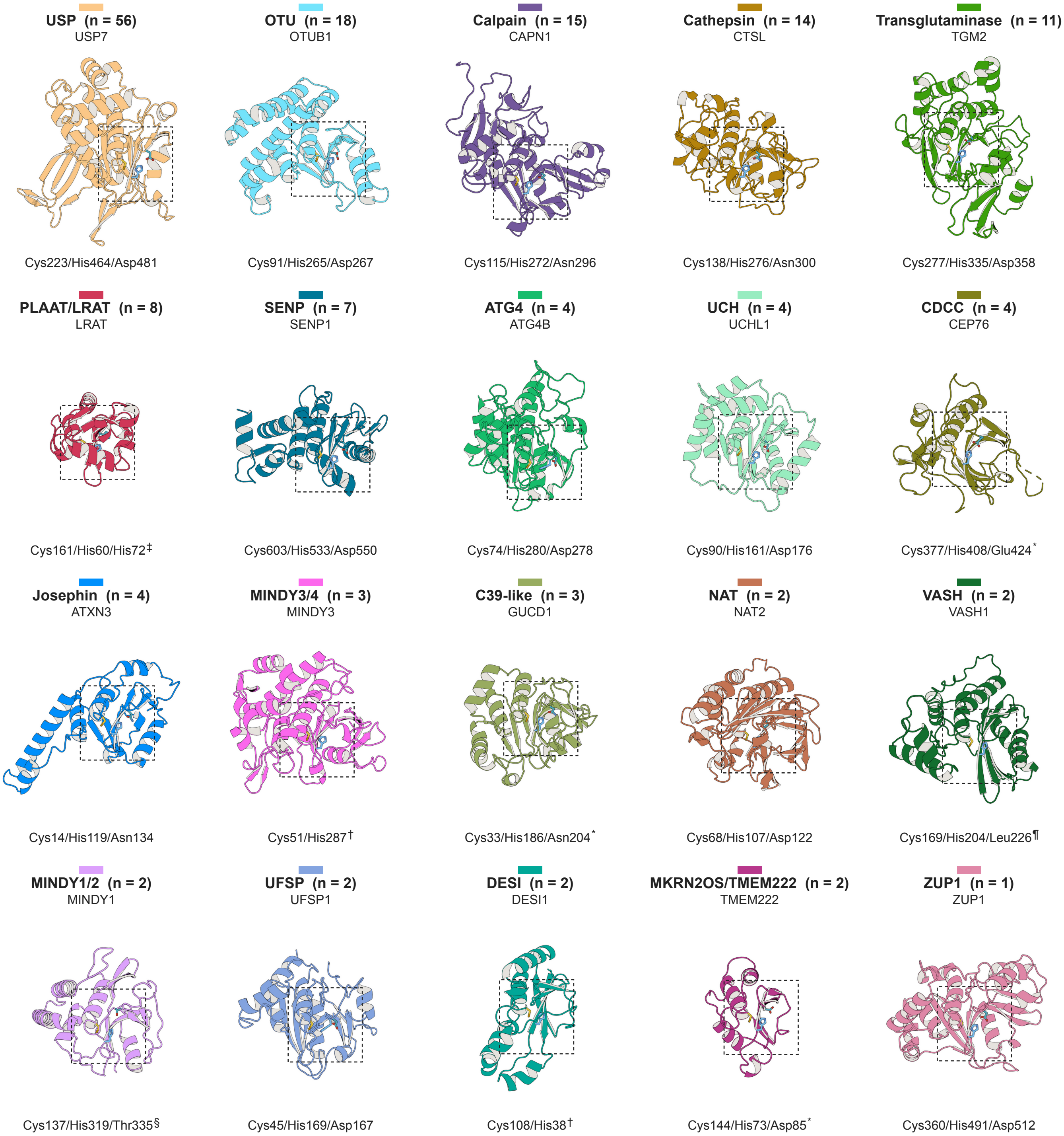

USP (n = 56)
USP7
Cys223/His464/Asp481
OTU (n = 18)
OTUB1
Cys91/His265/Asp267
Calpain (n = 15)
CAPN1
Cys115/His272/Asn296
Cathepsin (n = 14)
CTSL
Cys138/His276/Asn300
Transglutaminase (n = 11)
TGM2
Cys277/His335/Asp358
PLAAT/LRAT (n = 8)
LRAT
Cys161/His60/His72‡
SENP (n = 7)
SENP1
Cys603/His533/Asp550
ATG4 (n = 4)
ATG4B
Cys74/His280/Asp278
UCH (n = 4)
UCHL1
Cys90/His161/Asp176
CDCC (n = 4)
CEP76
Cys377/His408/Glu424*
Josephin (n = 4)
ATXN3
Cys14/His119/Asn134
MINDY3/4 (n = 3)
MINDY3
Cys51/His287†
C39-like (n = 3)
GUCD1
Cys33/His186/Asn204*
NAT (n = 2)
NAT2
Cys68/His107/Asp122
VASH (n = 2)
VASH1
Cys169/His204/Leu226¶
MINDY1/2 (n = 2)
MINDY1
Cys137/His319/Thr335§
UFSP (n = 2)
UFSP1
Cys45/His169/Asp167
DESI (n = 2)
DESI1
Cys108/His38†
MKRN2OS/TMEM222 (n = 2)
TMEM222
Cys144/His73/Asp85*
ZUP1 (n = 1)
ZUP1
Cys360/His491/Asp512

### Figure S2

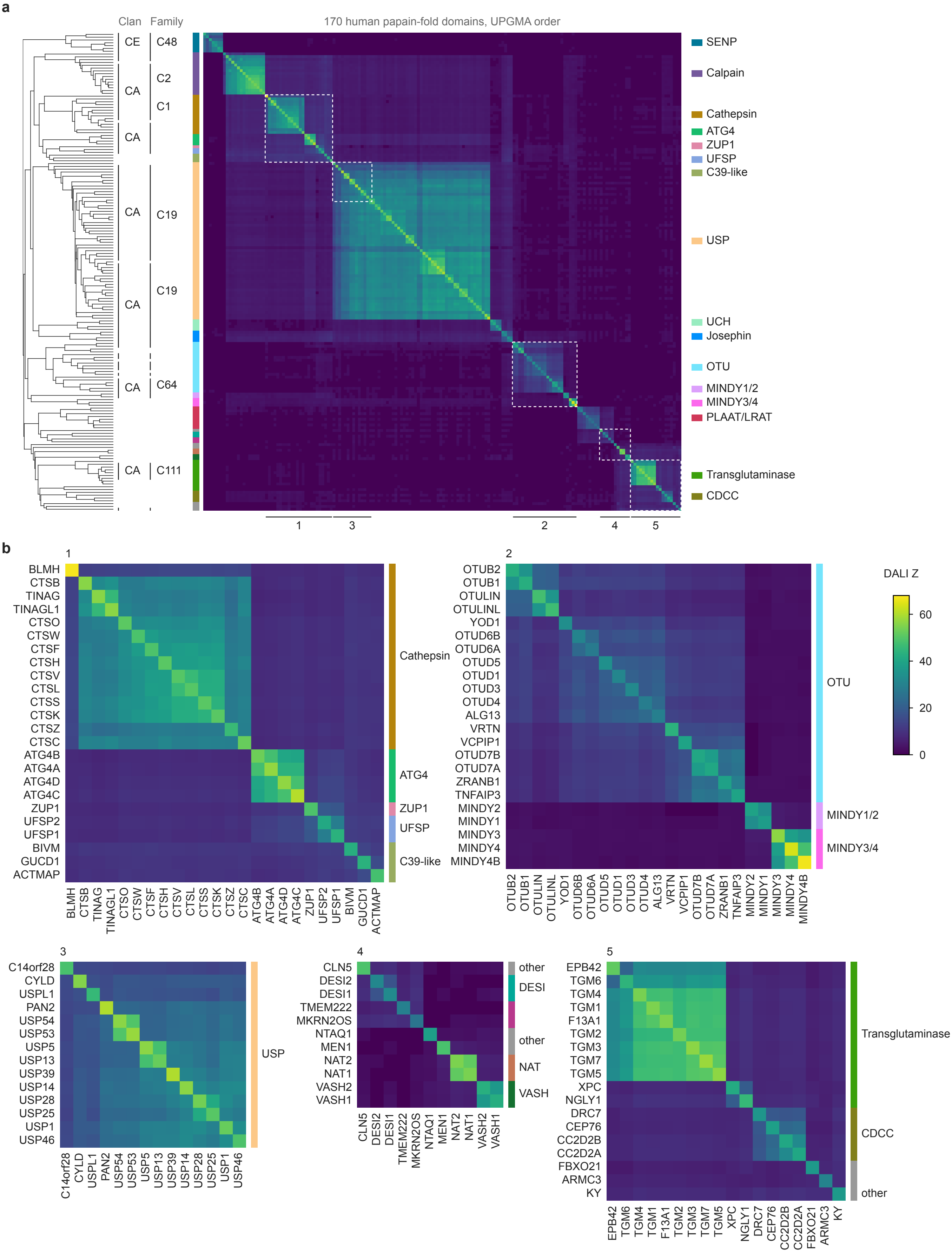

a
Clan
Family
170 human papain-fold domains, UPGMA order
CE
C48
CA
C2
C1
CA
CA
C19
CA
C19
CA
C64
CA
C111
SENP
Calpain
Cathepsin
ATG4
ZUP1
UFSP
C39-like
USP
UCH
Josephin
OTU
MINDY1/2
MINDY3/4
PLAAT/LRAT
Transglutaminase
CDCC
1
3
2
4
5
b
1
BLMH
CTSB
TINAG
TINAGL1
CTSO
CTSW
CTSF
CTSH
CTSV
CTSL
CTSS
CTSK
CTSZ
CTSC
ATG4B
ATG4A
ATG4D
ATG4C
ZUP1
UFSP2
UFSP1
BIVM
GUCD1
ACTMAP
Cathepsin
ATG4
ZUP1
UFSP
C39-like
BLMH
CTSB
TINAG
TINAGL1
CTSO
CTSW
CTSF
CTSH
CTSV
CTSL
CTSS
CTSK
CTSZ
CTSC
ATG4B
ATG4A
ATG4D
ATG4C
ZUP1
UFSP2
UFSP1
BIVM
GUCD1
ACTMAP
2
OTUB2
OTUB1
OTULIN
OTULINL
YOD1
OTUD6B
OTUD6A
OTUD5
OTUD1
OTUD3
OTUD4
ALG13
VRTN
VCPIP1
OTUD7B
OTUD7A
ZRANB1
TNFAIP3
MINDY2
MINDY1
MINDY3
MINDY4
MINDY4B
OTU
MINDY1/2
MINDY3/4
OTUB2
OTUB1
OTULIN
OTULINL
YOD1
OTUD6B
OTUD6A
OTUD5
OTUD1
OTUD3
OTUD4
ALG13
VRTN
VCPIP1
OTUD7B
OTUD7A
ZRANB1
TNFAIP3
MINDY2
MINDY1
MINDY3
MINDY4
MINDY4B
DALI Z
60
40
20
0
3
C14orf28
CYLD
USPL1
PAN2
USP54
USP53
USP5
USP13
USP39
USP14
USP28
USP25
USP1
USP46
USP
C14orf28
CYLD
USPL1
PAN2
USP54
USP53
USP5
USP13
USP39
USP14
USP28
USP25
USP1
USP46
4
CLN5
DESI2
DESI1
TMEM222
MKRN2OS
NTAQ1
MEN1
NAT2
NAT1
VASH2
VASH1
other
DESI
other
NAT
VASH
CLN5
DESI2
DESI1
TMEM222
MKRN2OS
NTAQ1
MEN1
NAT2
NAT1
VASH2
VASH1
5
EPB42
TGM6
TGM4
TGM1
F13A1
TGM2
TGM3
TGM7
TGM5
XPC
NGLY1
DRC7
CEP76
CC2D2B
CC2D2A
FBXO21
ARMC3
KY
Transglutaminase
CDCC
other
EPB42
TGM6
TGM4
TGM1
F13A1
TGM2
TGM3
TGM7
TGM5
XPC
NGLY1
DRC7
CEP76
CC2D2B
CC2D2A
FBXO21
ARMC3
KY

### Figure S3

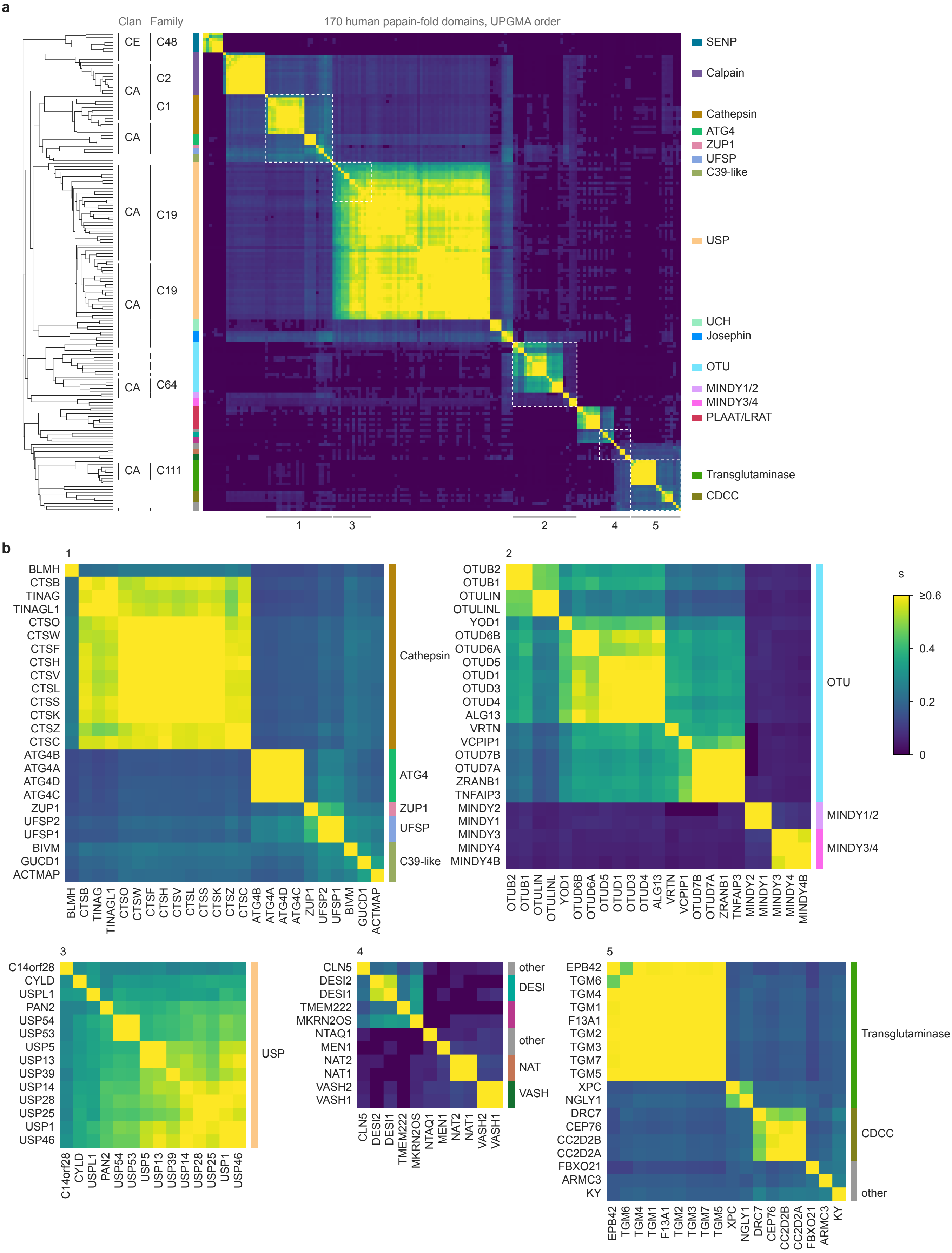

a
Clan
Family
170 human papain-fold domains, UPGMA order
CE
C48
CA
C2
C1
CA
CA
C19
CA
C19
CA
C64
CA
C111
SENP
Calpain
Cathepsin
ATG4
ZUP1
UFSP
C39-like
USP
UCH
Josephin
OTU
MINDY1/2
MINDY3/4
PLAAT/LRAT
Transglutaminase
CDCC
1
3
2
4
5
b
1
BLMH
CTSB
TINAG
TINAGL1
CTSO
CTSW
CTSF
CTSH
CTSV
CTSL
CTSS
CTSK
CTSZ
CTSC
ATG4B
ATG4A
ATG4D
ATG4C
ZUP1
UFSP2
UFSP1
BIVM
GUCD1
ACTMAP
Cathepsin
ATG4
ZUP1
UFSP
C39-like
BLMH
CTSB
TINAG
TINAGL1
CTSO
CTSW
CTSF
CTSH
CTSV
CTSL
CTSS
CTSK
CTSZ
CTSC
ATG4B
ATG4A
ATG4D
ATG4C
ZUP1
UFSP2
UFSP1
BIVM
GUCD1
ACTMAP
2
OTUB2
OTUB1
OTULIN
OTULINL
YOD1
OTUD6B
OTUD6A
OTUD5
OTUD1
OTUD3
OTUD4
ALG13
VRTN
VCPIP1
OTUD7B
OTUD7A
ZRANB1
TNFAIP3
MINDY2
MINDY1
MINDY3
MINDY4
MINDY4B
OTU
MINDY1/2
MINDY3/4
OTUB2
OTUB1
OTULIN
OTULINL
YOD1
OTUD6B
OTUD6A
OTUD5
OTUD1
OTUD3
OTUD4
ALG13
VRTN
VCPIP1
OTUD7B
OTUD7A
ZRANB1
TNFAIP3
MINDY2
MINDY1
MINDY3
MINDY4
MINDY4B
s
≥0.6
0.4
0.2
0
3
C14orf28
CYLD
USPL1
PAN2
USP54
USP53
USP5
USP13
USP39
USP14
USP28
USP25
USP1
USP46
USP
C14orf28
CYLD
USPL1
PAN2
USP54
USP53
USP5
USP13
USP39
USP14
USP28
USP25
USP1
USP46
4
CLN5
DESI2
DESI1
TMEM222
MKRN2OS
NTAQ1
MEN1
NAT2
NAT1
VASH2
VASH1
other
DESI
other
NAT
VASH
CLN5
DESI2
DESI1
TMEM222
MKRN2OS
NTAQ1
MEN1
NAT2
NAT1
VASH2
VASH1
5
EPB42
TGM6
TGM4
TGM1
F13A1
TGM2
TGM3
TGM7
TGM5
XPC
NGLY1
DRC7
CEP76
CC2D2B
CC2D2A
FBXO21
ARMC3
KY
Transglutaminase
CDCC
other
EPB42
TGM6
TGM4
TGM1
F13A1
TGM2
TGM3
TGM7
TGM5
XPC
NGLY1
DRC7
CEP76
CC2D2B
CC2D2A
FBXO21
ARMC3
KY

### Figure S4

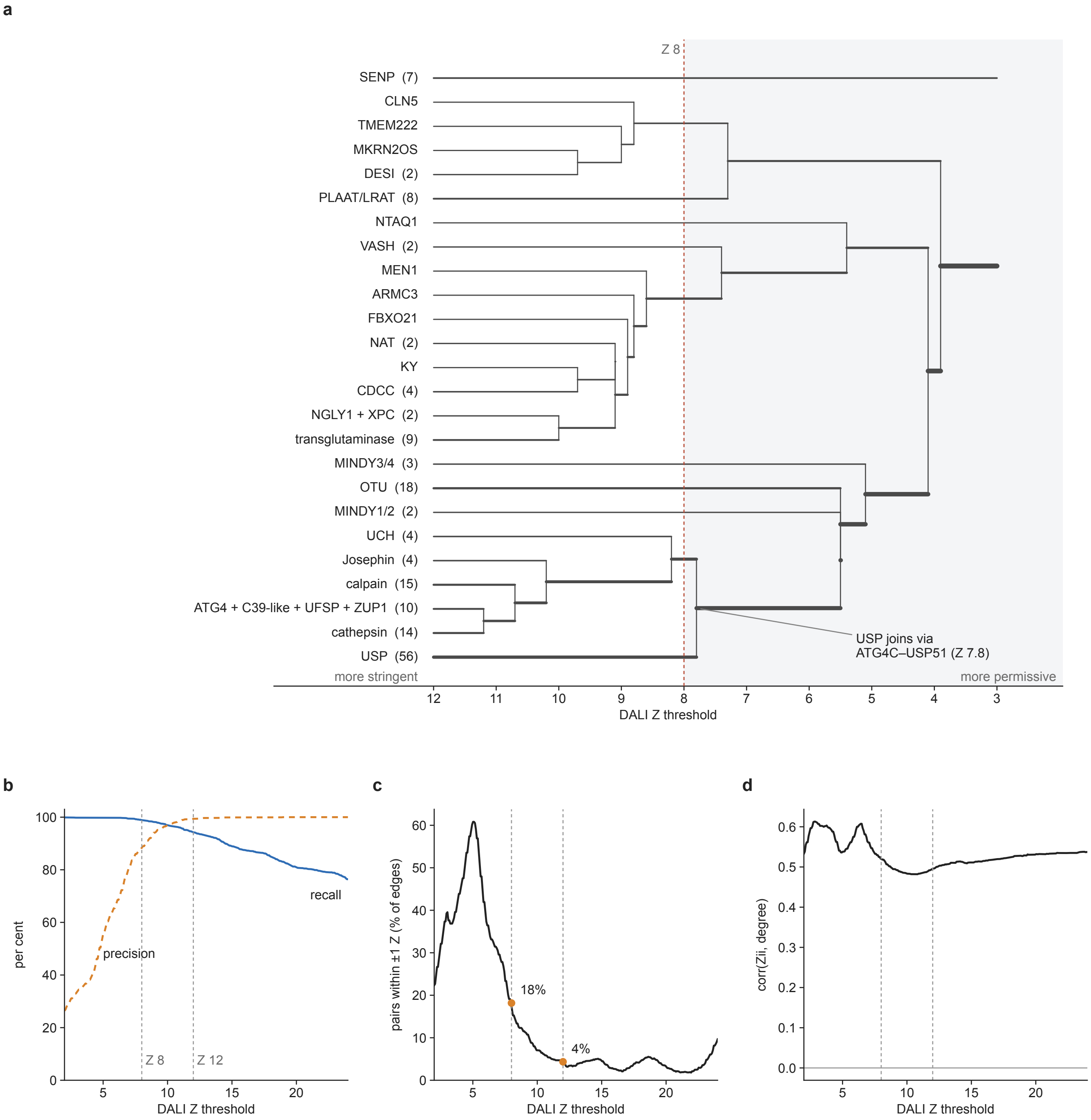


a
Z 8
SENP (7)
CLN5
TMEM222
MKRN2OS
DESI (2)
PLAAT/LRAT (8)
NTAQ1
VASH (2)
MEN1
ARMC3
FBXO21
NAT (2)
KY
CDCC (4)
NGLY1 + XPC (2)
transglutaminase (9)
MINDY3/4 (3)
OTU (18)
MINDY1/2 (2)
UCH (4)
Josephin (4)
calpain (15)
ATG4 + C39-like + UFSP + ZUP1 (10)
cathepsin (14)
USP (56)
USP joins via ATG4C–USP51 (Z 7.8)
more stringent
more permissive
12 11 10 9 8 7 6 5 4 3
DALI Z threshold
b
per cent
100 80 60 40 20 0
precision
recall
Z 8
Z 12
5 10 15 20
DALI Z threshold
c
pairs within ±1 Z (% of edges)
60 50 40 30 20 10 0
18%
4%
5 10 15 20
DALI Z threshold
d
corr(Zii, degree)
0.6 0.5 0.4 0.3 0.2 0.1 0.0
5 10 15 20
DALI Z threshold

### Figure S5

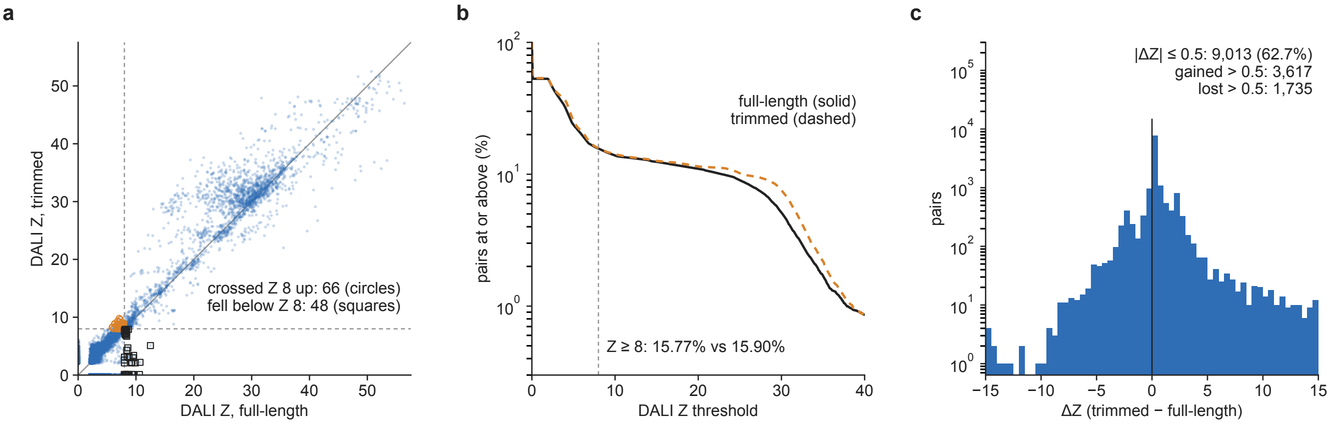

a
DALI Z, trimmed
0 10 20 30 40 50
DALI Z, full-length
0 10 20 30 40 50
crossed Z 8 up: 66 (circles)
fell below Z 8: 48 (squares)
b
pairs at or above (%)
$10^0$ $10^1$ $10^2$
DALI Z threshold
0 10 20 30 40
full-length (solid)
trimmed (dashed)
Z ≥ 8: 15.77% vs 15.90%
c
pairs
$10^0$ $10^1$ $10^2$ $10^3$ $10^4$ $10^5$
ΔZ (trimmed − full-length)
−15 −10 −5 0 5 10 15
|ΔZ| ≤ 0.5: 9,013 (62.7%)
gained > 0.5: 3,617
lost > 0.5: 1,735

### Figure S6

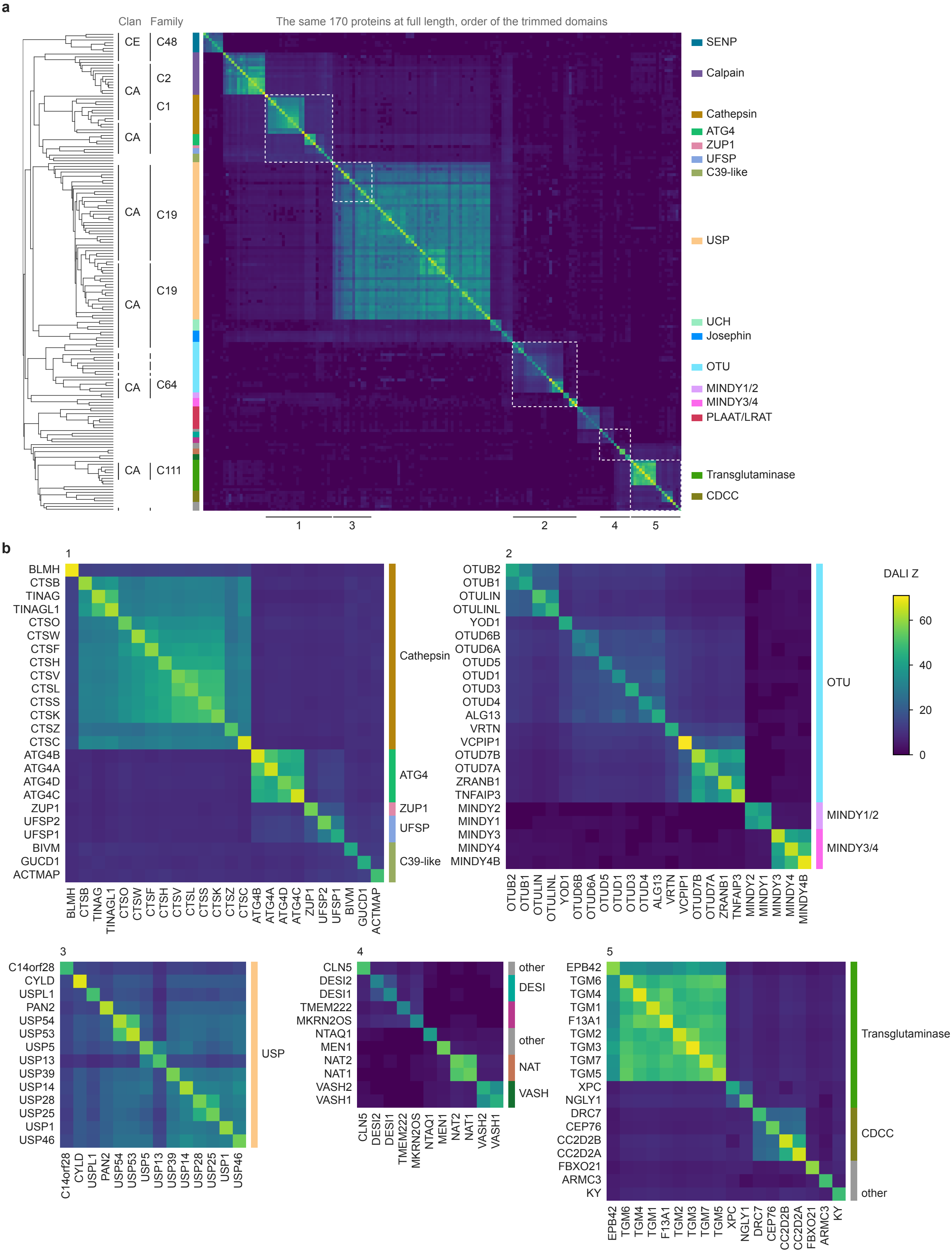


a
Clan
Family
The same 170 proteins at full length, order of the trimmed domains
CE C48
CA C2
C1
CA
CA C19
CA C19
CA C64
CA C111
SENP
Calpain
Cathepsin
ATG4
ZUP1
UFSP
C39-like
USP
UCH
Josephin
OTU
MINDY1/2
MINDY3/4
PLAAT/LRAT
Transglutaminase
CDCC
1
3
2
4
5
b
1
BLMH
CTSB
TINAG
TINAGL1
CTSO
CTSW
CTSF
CTSH
CTSV
CTSL
CTSS
CTSK
CTSZ
CTSC
ATG4B
ATG4A
ATG4D
ATG4C
ZUP1
UFSP2
UFSP1
BIVM
GUCD1
ACTMAP
Cathepsin
ATG4
ZUP1
UFSP
C39-like
BLMH
CTSB
TINAG
TINAGL1
CTSO
CTSW
CTSF
CTSH
CTSV
CTSL
CTSS
CTSK
CTSZ
CTSC
ATG4B
ATG4A
ATG4D
ATG4C
ZUP1
UFSP2
UFSP1
BIVM
GUCD1
ACTMAP
2
OTUB2
OTUB1
OTULIN
OTULINL
YOD1
OTUD6B
OTUD6A
OTUD5
OTUD1
OTUD3
OTUD4
ALG13
VRTN
VCPIP1
OTUD7B
OTUD7A
ZRANB1
TNFAIP3
MINDY2
MINDY1
MINDY3
MINDY4
MINDY4B
OTU
MINDY1/2
MINDY3/4
OTUB2
OTUB1
OTULIN
OTULINL
YOD1
OTUD6B
OTUD6A
OTUD5
OTUD1
OTUD3
OTUD4
ALG13
VRTN
VCPIP1
OTUD7B
OTUD7A
ZRANB1
TNFAIP3
MINDY2
MINDY1
MINDY3
MINDY4
MINDY4B
DALI Z
60
40
20
0
3
C14orf28
CYLD
USPL1
PAN2
USP54
USP53
USP5
USP13
USP39
USP14
USP28
USP25
USP1
USP46
USP
C14orf28
CYLD
USPL1
PAN2
USP54
USP53
USP5
USP13
USP39
USP14
USP28
USP25
USP1
USP46
4
CLN5
DESI2
DESI1
TMEM222
MKRN2OS
NTAQ1
MEN1
NAT2
NAT1
VASH2
VASH1
other
DESI
other
NAT
VASH
CLN5
DESI2
DESI1
TMEM222
MKRN2OS
NTAQ1
MEN1
NAT2
NAT1
VASH2
VASH1
5
EPB42
TGM6
TGM4
TGM1
F13A1
TGM2
TGM3
TGM7
TGM5
XPC
NGLY1
DRC7
CEP76
CC2D2B
CC2D2A
FBXO21
ARMC3
KY
Transglutaminase
CDCC
other
EPB42
TGM6
TGM4
TGM1
F13A1
TGM2
TGM3
TGM7
TGM5
XPC
NGLY1
DRC7
CEP76
CC2D2B
CC2D2A
FBXO21
ARMC3
KY

### Figure S7

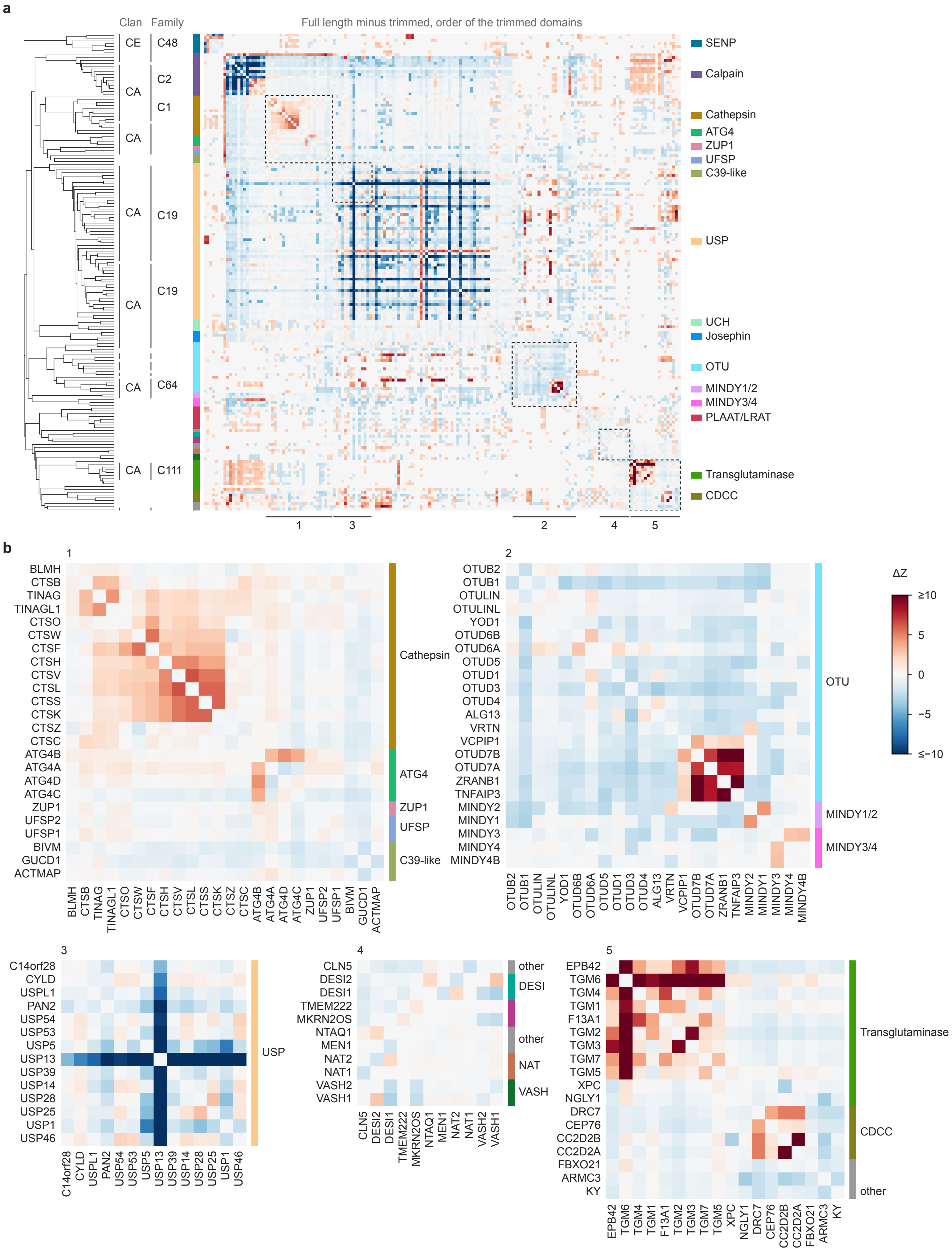


a
Clan
Family
Full length minus trimmed, order of the trimmed domains
CE
C48
CA
C2
C1
CA
CA
C19
CA
C19
CA
C64
CA
C111
SENP
Calpain
Cathepsin
ATG4
ZUP1
UFSP
C39-like
USP
UCH
Josephin
OTU
MINDY1/2
MINDY3/4
PLAAT/LRAT
Transglutaminase
CDCC
1
3
2
4
5
b
1
BLMH
CTSB
TINAG
TINAGL1
CTSO
CTSW
CTSF
CTSH
CTSV
CTSL
CTSS
CTSK
CTSZ
CTSC
ATG4B
ATG4A
ATG4D
ATG4C
ZUP1
UFSP2
UFSP1
BIVM
GUCD1
ACTMAP
Cathepsin
ATG4
ZUP1
UFSP
C39-like
BLMH
CTSB
TINAG
TINAGL1
CTSO
CTSW
CTSF
CTSH
CTSV
CTSL
CTSS
CTSK
CTSZ
CTSC
ATG4B
ATG4A
ATG4D
ATG4C
ZUP1
UFSP2
UFSP1
BIVM
GUCD1
ACTMAP
2
OTUB2
OTUB1
OTULIN
OTULINL
YOD1
OTUD6B
OTUD6A
OTUD5
OTUD1
OTUD3
OTUD4
ALG13
VRTN
VCPIP1
OTUD7B
OTUD7A
ZRANB1
TNFAIP3
MINDY2
MINDY1
MINDY3
MINDY4
MINDY4B
OTU
MINDY1/2
MINDY3/4
OTUB2
OTUB1
OTULIN
OTULINL
YOD1
OTUD6B
OTUD6A
OTUD5
OTUD1
OTUD3
OTUD4
ALG13
VRTN
VCPIP1
OTUD7B
OTUD7A
ZRANB1
TNFAIP3
MINDY2
MINDY1
MINDY3
MINDY4
MINDY4B
ΔZ
≥10
5
0
−5
≤−10
3
C14orf28
CYLD
USPL1
PAN2
USP54
USP53
USP5
USP13
USP39
USP14
USP28
USP25
USP1
USP46
USP
C14orf28
CYLD
USPL1
PAN2
USP54
USP53
USP5
USP13
USP39
USP14
USP28
USP25
USP1
USP46
4
CLN5
DESI2
DESI1
TMEM222
MKRN2OS
NTAQ1
MEN1
NAT2
NAT1
VASH2
VASH1
other
DESI
other
NAT
VASH
CLN5
DESI2
DESI1
TMEM222
MKRN2OS
NTAQ1
MEN1
NAT2
NAT1
VASH2
VASH1
5
EPB42
TGM6
TGM4
TGM1
F13A1
TGM2
TGM3
TGM7
TGM5
XPC
NGLY1
DRC7
CEP76
CC2D2B
CC2D2A
FBXO21
ARMC3
KY
Transglutaminase
CDCC
other
EPB42
TGM6
TGM4
TGM1
F13A1
TGM2
TGM3
TGM7
TGM5
XPC
NGLY1
DRC7
CEP76
CC2D2B
CC2D2A
FBXO21
ARMC3
KY

### Figure S8

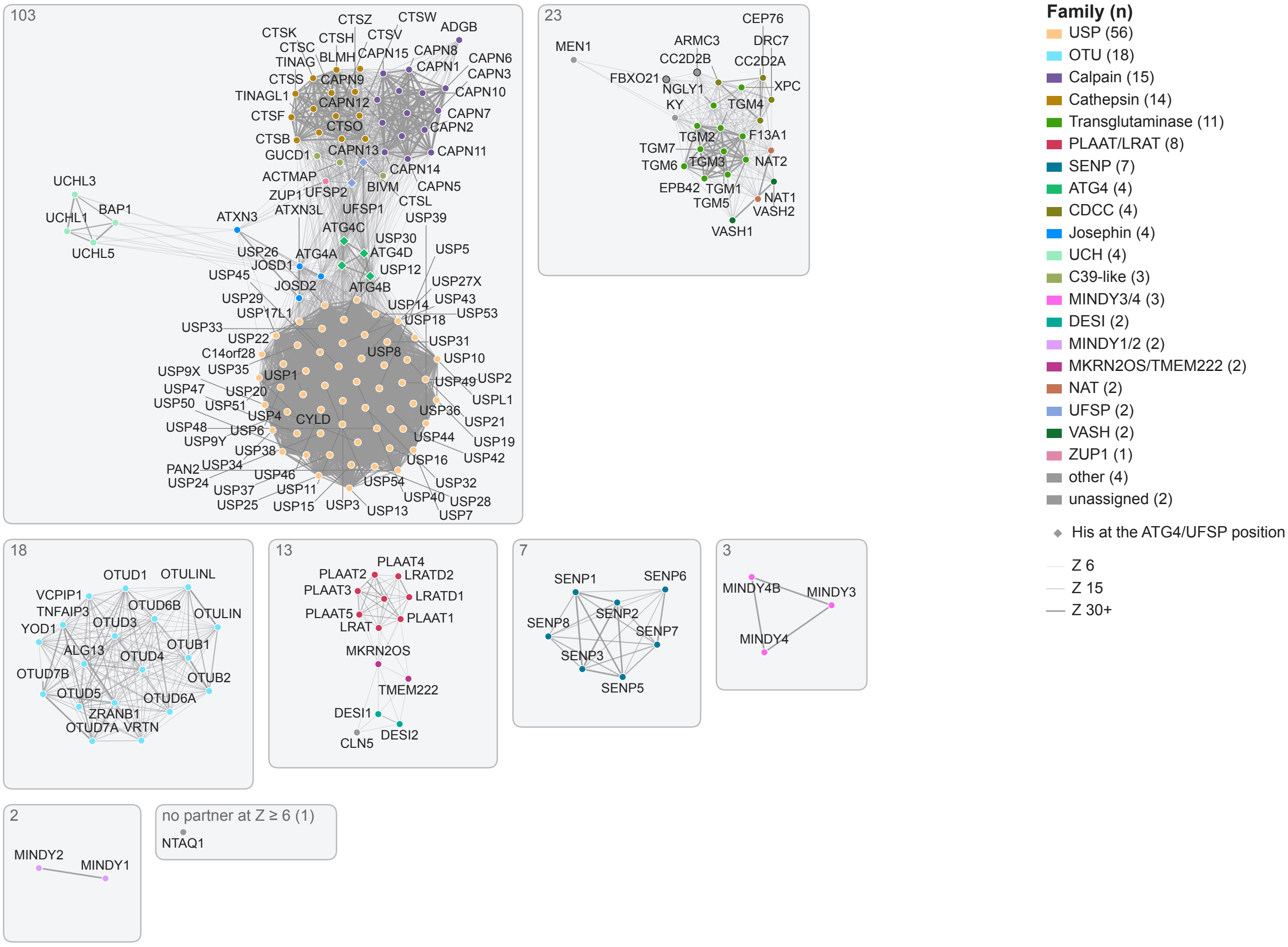


103
CTSZ
CTSW
ADGB
CTSK
CTSH
CTSV
CTSC
CAPN8
CAPN15
BLMH
TINAG
CAPN6
CAPN1
CAPN3
CTSS
CAPN9
CAPN10
TINAGL1
CAPN12
CAPN7
CTSF
CTSO
CAPN2
CTSB
CAPN13
CAPN11
GUCD1
CAPN14
ACTMAP
UFSP2
BIVM
CAPN5
ZUP1
CTSL
UCHL3
BAP1
UCHL1
UCHL5
ATXN3
ATXN3L
UFSP1
USP39
ATG4C
USP30
USP5
USP26
ATG4A
ATG4D
JOSD1
USP12
USP45
JOSD2
ATG4B
USP27X
USP29
USP14
USP43
USP17L1
USP53
USP18
USP33
USP22
USP31
C14orf28
USP8
USP10
USP35
USP9X
USP1
USP49
USP2
USP47
USP20
USP50
USP51
USPL1
USP4
USP36
CYLD
USP21
USP48
USP6
USP9Y
USP44
USP19
USP38
USP16
USP42
PAN2
USP34
USP24
USP46
USP54
USP32
USP37
USP11
USP40
USP28
USP25
USP15
USP3
USP13
USP7
23
CEP76
MEN1
ARMC3
DRC7
CC2D2B
CC2D2A
FBXO21
NGLY1
XPC
KY
TGM4
TGM2
F13A1
TGM7
TGM3
NAT2
TGM6
EPB42
TGM1
NAT1
TGM5
VASH2
VASH1
18
OTUD1
OTULINL
VCPIP1
OTUD6B
TNFAIP3
OTUD3
OTULIN
YOD1
ALG13
OTUD4
OTUB1
OTUD7B
OTUB2
OTUD5
OTUD6A
ZRANB1
OTUD7A
VRTN
13
PLAAT4
PLAAT2
LRATD2
PLAAT3
LRATD1
PLAAT5
PLAAT1
LRAT
MKRN2OS
TMEM222
DESI1
DESI2
CLN5
7
SENP1
SENP6
SENP2
SENP8
SENP7
SENP3
SENP5
3
MINDY4B
MINDY3
MINDY4
2
MINDY2
MINDY1
no partner at Z ≥ 6 (1)
NTAQ1
Family (n)
USP (56)
OTU (18)
Calpain (15)
Cathepsin (14)
Transglutaminase (11)
PLAAT/LRAT (8)
SENP (7)
ATG4 (4)
CDCC (4)
Josephin (4)
UCH (4)
C39-like (3)
MINDY3/4 (3)
DESI (2)
MINDY1/2 (2)
MKRN2OS/TMEM222 (2)
NAT (2)
UFSP (2)
VASH (2)
ZUP1 (1)
other (4)
unassigned (2)
His at the ATG4/UFSP position
Z 6
Z 15
Z 30+

### Figure S9

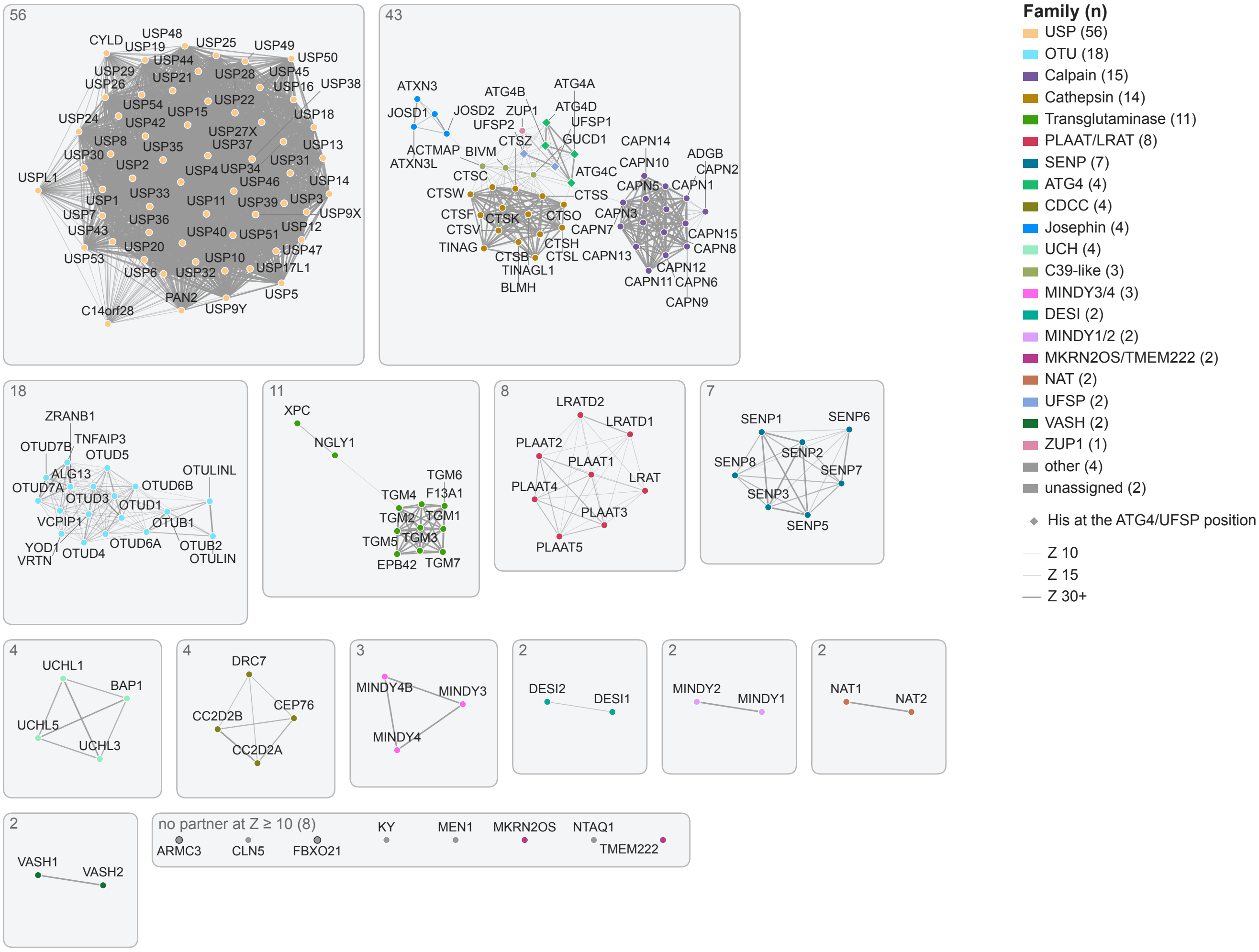

56
CYLD
USP48
USP19
USP25
USP49
USP50
USP44
USP29
USP21
USP28
USP45
USP26
USP16
USP38
USP54
USP22
USP15
USP24
USP42
USP18
USP27X
USP8
USP35
USP37
USP13
USP30
USP2
USP4
USP34
USP31
USPL1
USP46
USP14
USP33
USP1
USP11
USP39
USP3
USP7
USP9X
USP36
USP43
USP40
USP51
USP12
USP20
USP47
USP53
USP10
USP6
USP32
USP17L1
PAN2
USP5
C14orf28
USP9Y
43
ATXN3
ATG4B
ATG4A
JOSD1
JOSD2
ZUP1
ATG4D
UFSP2
UFSP1
CTSZ
GUCD1
ACTMAP
BIVM
ATXN3L
CTSC
ATG4C
CAPN14
CAPN10
ADGB
CAPN2
CAPN5
CAPN1
CTSW
CTSS
CTSF
CTSK
CTSO
CAPN3
CTSV
CAPN7
CAPN15
TINAG
CTSH
CAPN8
CTSB
CTSL
CAPN13
TINAGL1
CAPN12
BLMH
CAPN11
CAPN6
CAPN9
18
ZRANB1
TNFAIP3
OTUD7B
OTUD5
ALG13
OTULINL
OTUD7A
OTUD6B
OTUD3
OTUD1
VCPIP1
OTUB1
YOD1
OTUD6A
OTUB2
VRTN
OTUD4
OTULIN
11
XPC
NGLY1
TGM6
TGM4
F13A1
TGM2
TGM1
TGM5
TGM3
EPB42
TGM7
8
LRATD2
LRATD1
PLAAT2
PLAAT1
LRAT
PLAAT4
PLAAT3
PLAAT5
7
SENP1
SENP6
SENP2
SENP8
SENP7
SENP3
SENP5
4
UCHL1
BAP1
UCHL5
UCHL3
4
DRC7
CEP76
CC2D2B
CC2D2A
3
MINDY4B
MINDY3
MINDY4
2
DESI2
DESI1
2
MINDY2
MINDY1
2
NAT1
NAT2
2
VASH1
VASH2
no partner at Z ≥ 10 (8)
ARMC3
CLN5
FBXO21
KY
MEN1
MKRN2OS
NTAQ1
TMEM222
Family (n)
USP (56)
OTU (18)
Calpain (15)
Cathepsin (14)
Transglutaminase (11)
PLAAT/LRAT (8)
SENP (7)
ATG4 (4)
CDCC (4)
Josephin (4)
UCH (4)
C39-like (3)
MINDY3/4 (3)
DESI (2)
MINDY1/2 (2)
MKRN2OS/TMEM222 (2)
NAT (2)
UFSP (2)
VASH (2)
ZUP1 (1)
other (4)
unassigned (2)
His at the ATG4/UFSP position
Z 10
Z 15
Z 30+

### Figure S10

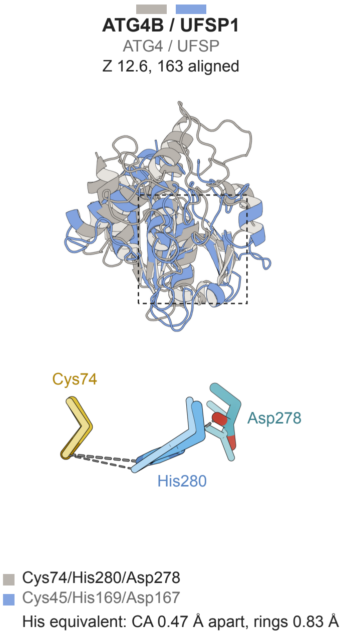

ATG4B / UFSP1
ATG4 / UFSP
Z 12.6, 163 aligned
Cys74
His280
Asp278
Cys74/His280/Asp278
Cys45/His169/Asp167
His equivalent: CA 0.47 Å apart, rings 0.83 Å
ATG4B / CTSL
ATG4 / Cathepsin
Z 8.2, 150 aligned
Cys74
His280
Asp278
Cys74/His280/Asp278
Cys138/His276/Asn300
His CA 8.82 Å apart, rings 1.94 Å
ATG4B / USP22
ATG4 / USP
Z 7.8 (below Z 8), 160 aligned
Cys74
His280
Asp278
Cys74/His280/Asp278
Cys185/His479/Asp495
His CA 9.69 Å apart, rings 2.97 Å

### Figure S11

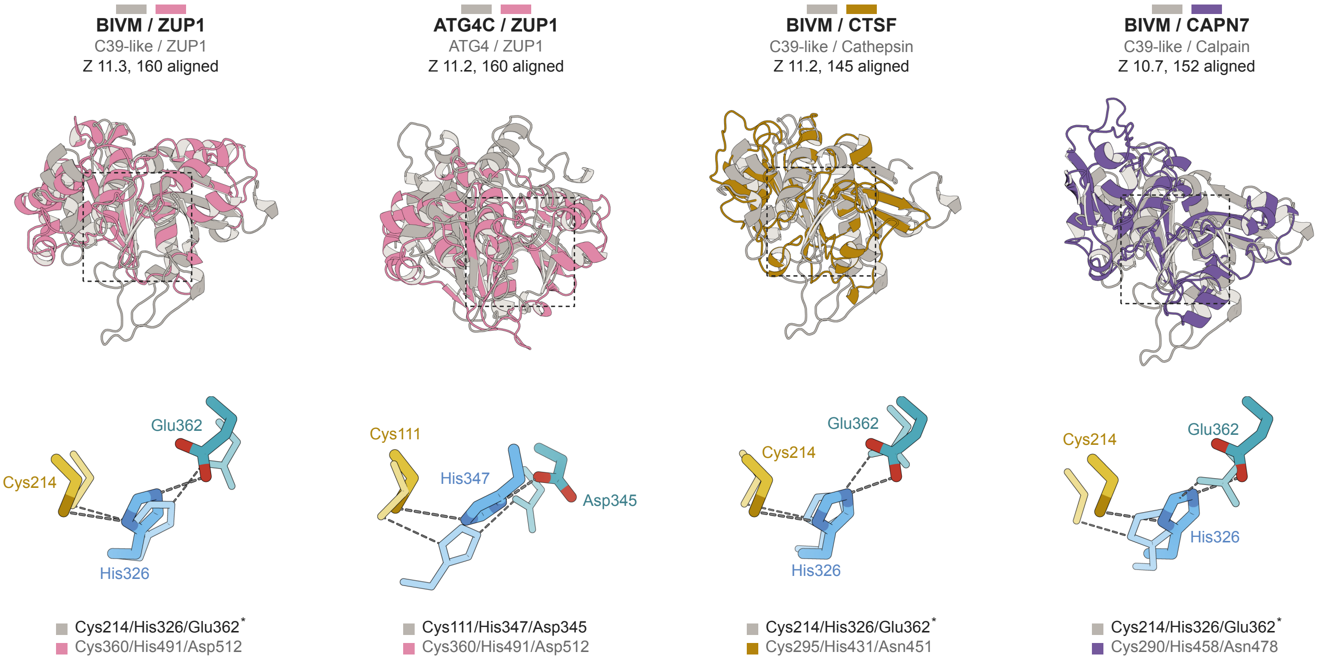

BIVM / ZUP1
C39-like / ZUP1
Z 11.3, 160 aligned
Glu362
Cys214
His326
Cys214/His326/Glu362*
Cys360/His491/Asp512
ATG4C / ZUP1
ATG4 / ZUP1
Z 11.2, 160 aligned
Cys111
His347
Asp345
Cys111/His347/Asp345
Cys360/His491/Asp512
BIVM / CTSF
C39-like / Cathepsin
Z 11.2, 145 aligned
Glu362
Cys214
His326
Cys214/His326/Glu362*
Cys295/His431/Asn451
BIVM / CAPN7
C39-like / Calpain
Z 10.7, 152 aligned
Glu362
Cys214
His326
Cys214/His326/Glu362*
Cys290/His458/Asn478

### Figure S12

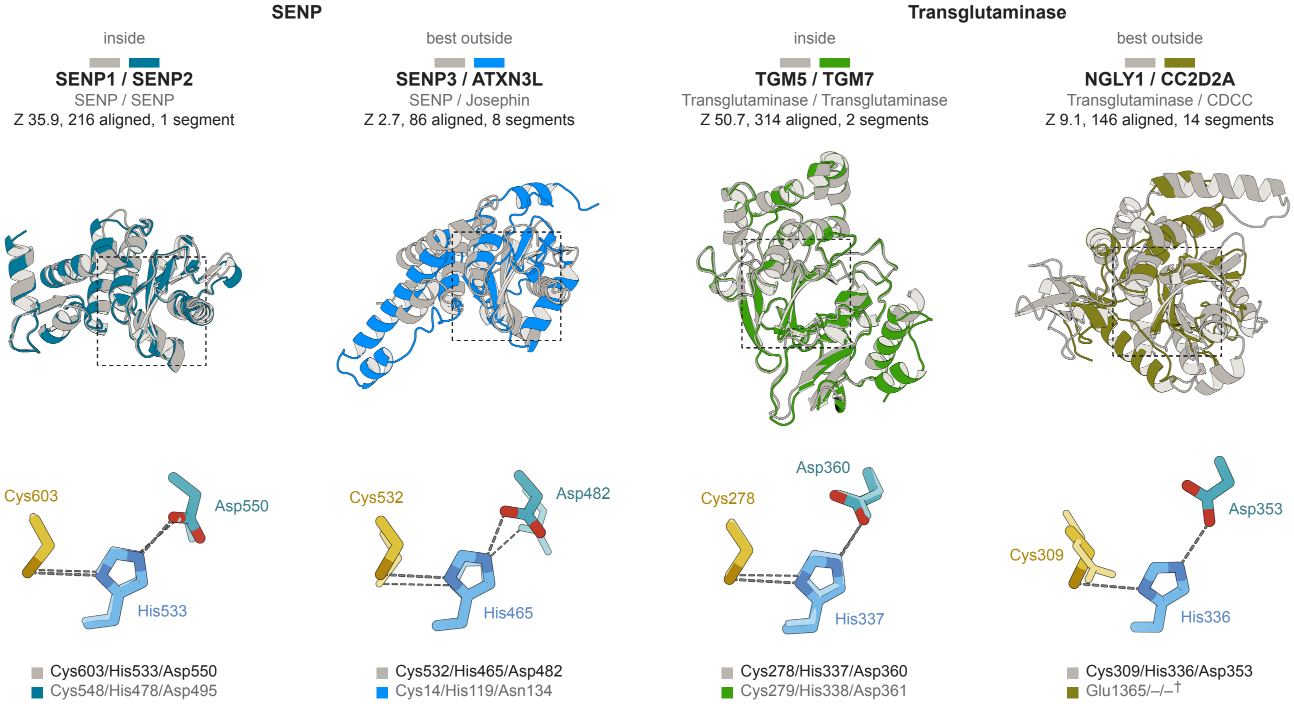

SENP
inside
SENP1 / SENP2
SENP / SENP
Z 35.9, 216 aligned, 1 segment
Cys603
Asp550
His533
Cys603/His533/Asp550
Cys548/His478/Asp495
best outside
SENP3 / ATXN3L
SENP / Josephin
Z 2.7, 86 aligned, 8 segments
Cys532
Asp482
His465
Cys532/His465/Asp482
Cys14/His119/Asn134
Transglutaminase
inside
TGM5 / TGM7
Transglutaminase / Transglutaminase
Z 50.7, 314 aligned, 2 segments
Cys278
Asp360
His337
Cys278/His337/Asp360
Cys279/His338/Asp361
best outside
NGLY1 / CC2D2A
Transglutaminase / CDCC
Z 9.1, 146 aligned, 14 segments
Cys309
Asp353
His336
Cys309/His336/Asp353
Glu1365/–/–†

### Figure S13

**a**

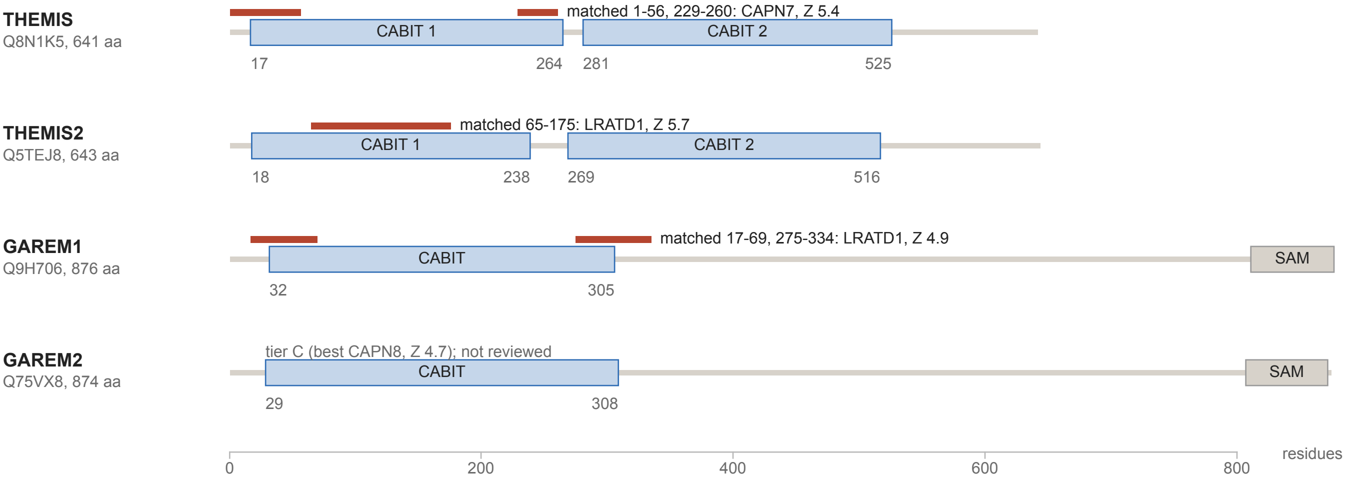


**b**

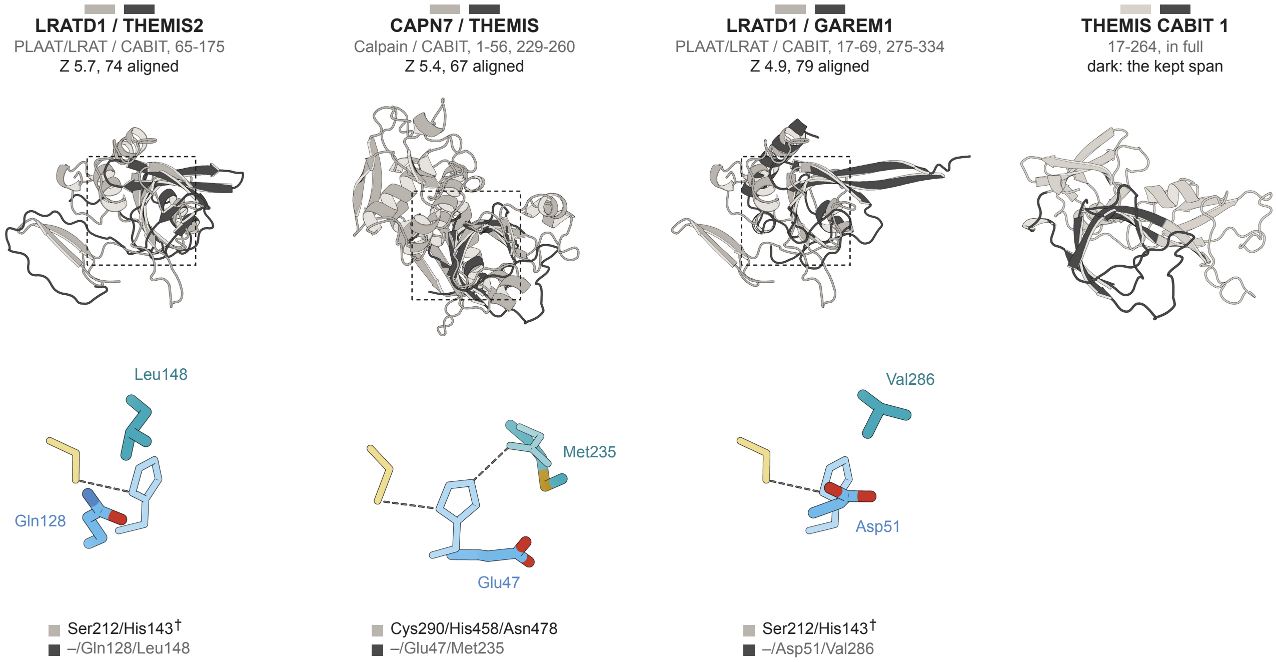

### Figure S14

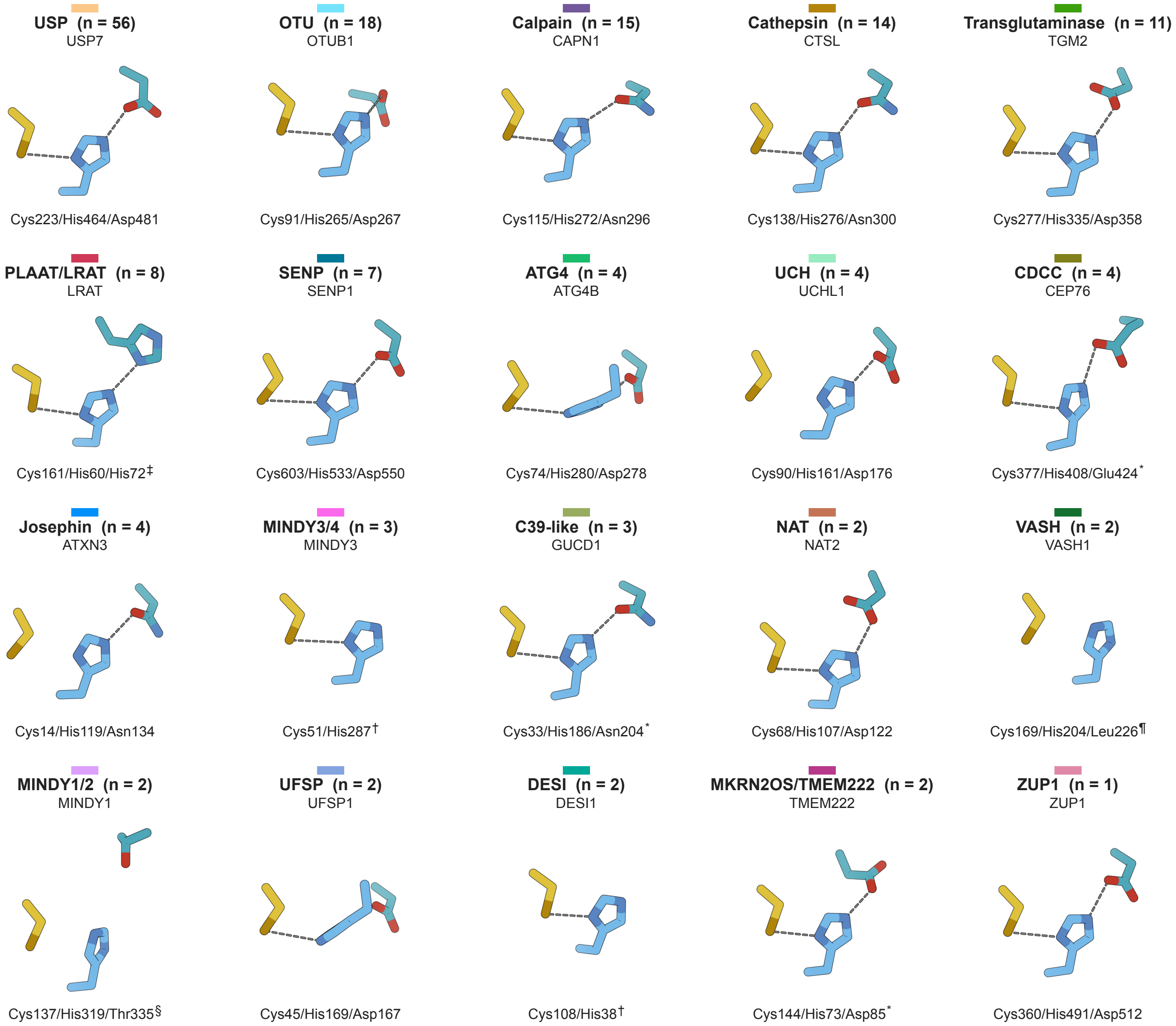

USP (n = 56)
USP7
Cys223/His464/Asp481
OTU (n = 18)
OTUB1
Cys91/His265/Asp267
Calpain (n = 15)
CAPN1
Cys115/His272/Asn296
Cathepsin (n = 14)
CTSL
Cys138/His276/Asn300
Transglutaminase (n = 11)
TGM2
Cys277/His335/Asp358
PLAAT/LRAT (n = 8)
LRAT
Cys161/His60/His72‡
SENP (n = 7)
SENP1
Cys603/His533/Asp550
ATG4 (n = 4)
ATG4B
Cys74/His280/Asp278
UCH (n = 4)
UCHL1
Cys90/His161/Asp176
CDCC (n = 4)
CEP76
Cys377/His408/Glu424*
Josephin (n = 4)
ATXN3
Cys14/His119/Asn134
MINDY3/4 (n = 3)
MINDY3
Cys51/His287†
C39-like (n = 3)
GUCD1
Cys33/His186/Asn204*
NAT (n = 2)
NAT2
Cys68/His107/Asp122
VASH (n = 2)
VASH1
Cys169/His204/Leu226¶
MINDY1/2 (n = 2)
MINDY1
Cys137/His319/Thr335§
UFSP (n = 2)
UFSP1
Cys45/His169/Asp167
DESI (n = 2)
DESI1
Cys108/His38†
MKRN2OS/TMEM222 (n = 2)
TMEM222
Cys144/His73/Asp85*
ZUP1 (n = 1)
ZUP1
Cys360/His491/Asp512

### Figure S15

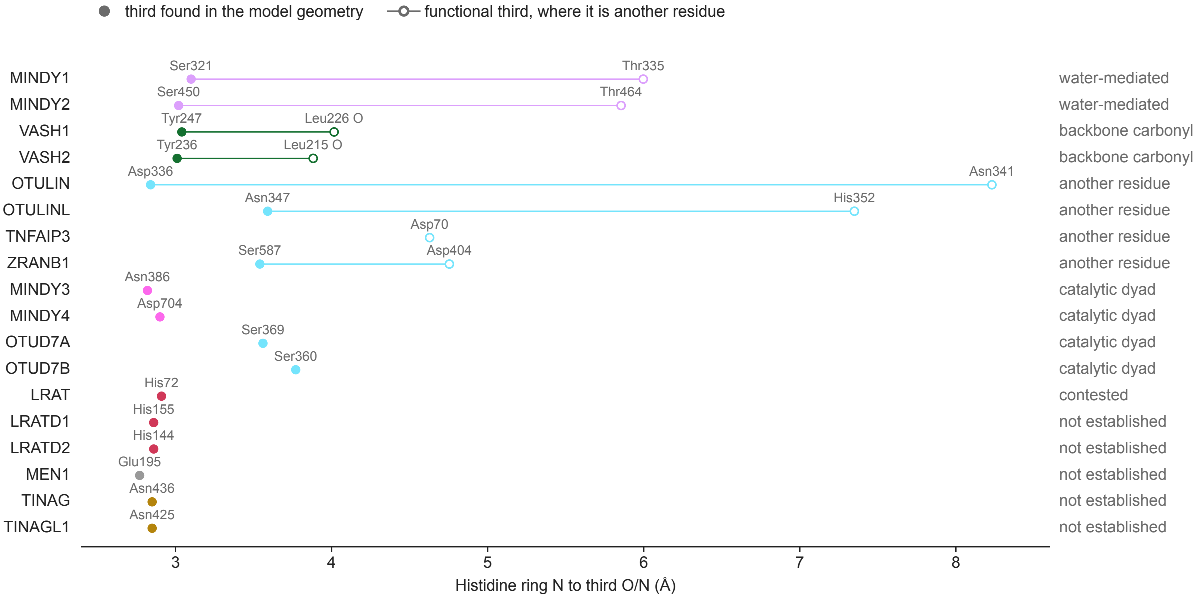


third found in the model geometry
functional third, where it is another residue
MINDY1 Ser321 Thr335 water-mediated
MINDY2 Ser450 Thr464 water-mediated
VASH1 Tyr247 Leu226 O backbone carbonyl
VASH2 Tyr236 Leu215 O backbone carbonyl
OTULIN Asp336 Asn341 another residue
OTULINL Asn347 His352 another residue
TNFAIP3 Asp70 another residue
ZRANB1 Ser587 Asp404 another residue
MINDY3 Asn386 catalytic dyad
MINDY4 Asp704 catalytic dyad
OTUD7A Ser369 catalytic dyad
OTUD7B Ser360 catalytic dyad
LRAT His72 contested
LRATD1 His155 not established
LRATD2 His144 not established
MEN1 Glu195 not established
TINAG Asn436 not established
TINAGL1 Asn425 not established
3 4 5 6 7 8
Histidine ring N to third O/N (Å)

### Figure S16

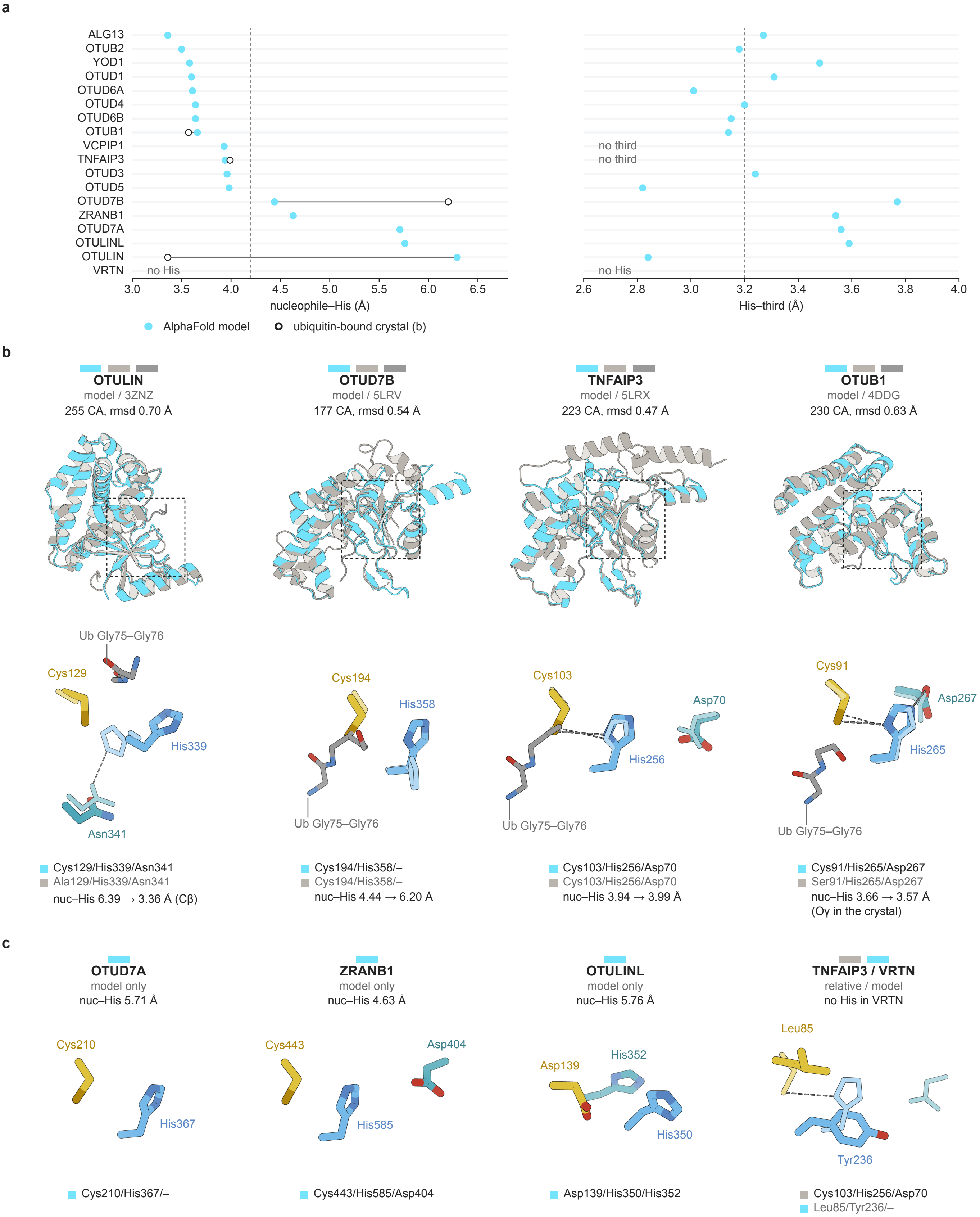


a
ALG13
OTUB2
YOD1
OTUD1
OTUD6A
OTUD4
OTUD6B
OTUB1
VCPIP1
TNFAIP3
OTUD3
OTUD5
OTUD7B
ZRANB1
OTUD7A
OTULINL
OTULIN
VRTN
no His
3.0 3.5 4.0 4.5 5.0 5.5 6.0 6.5
nucleophile–His (Å)
AlphaFold model
ubiquitin-bound crystal (b)
no third
no third
no His
2.6 2.8 3.0 3.2 3.4 3.6 3.8 4.0
His–third (Å)
b
OTULIN
model / 3ZNZ
255 CA, rmsd 0.70 Å
Ub Gly75–Gly76
Cys129
His339
Asn341
Cys129/His339/Asn341
Ala129/His339/Asn341
nuc–His 6.39 → 3.36 Å (Cβ)
OTUD7B
model / 5LRV
177 CA, rmsd 0.54 Å
Cys194
His358
Ub Gly75–Gly76
Cys194/His358/–
Cys194/His358/–
nuc–His 4.44 → 6.20 Å
TNFAIP3
model / 5LRX
223 CA, rmsd 0.47 Å
Cys103
Asp70
His256
Ub Gly75–Gly76
Cys103/His256/Asp70
Cys103/His256/Asp70
nuc–His 3.94 → 3.99 Å
OTUB1
model / 4DDG
230 CA, rmsd 0.63 Å
Cys91
Asp267
His265
Ub Gly75–Gly76
Cys91/His265/Asp267
Ser91/His265/Asp267
nuc–His 3.66 → 3.57 Å
(Oγ in the crystal)
c
OTUD7A
model only
nuc–His 5.71 Å
Cys210
His367
Cys210/His367/–
ZRANB1
model only
nuc–His 4.63 Å
Cys443
Asp404
His585
Cys443/His585/Asp404
OTULINL
model only
nuc–His 5.76 Å
Asp139
His352
His350
Asp139/His350/His352
TNFAIP3 / VRTN
relative / model
no His in VRTN
Leu85
Tyr236
Cys103/His256/Asp70
Leu85/Tyr236/–

### Figure S17

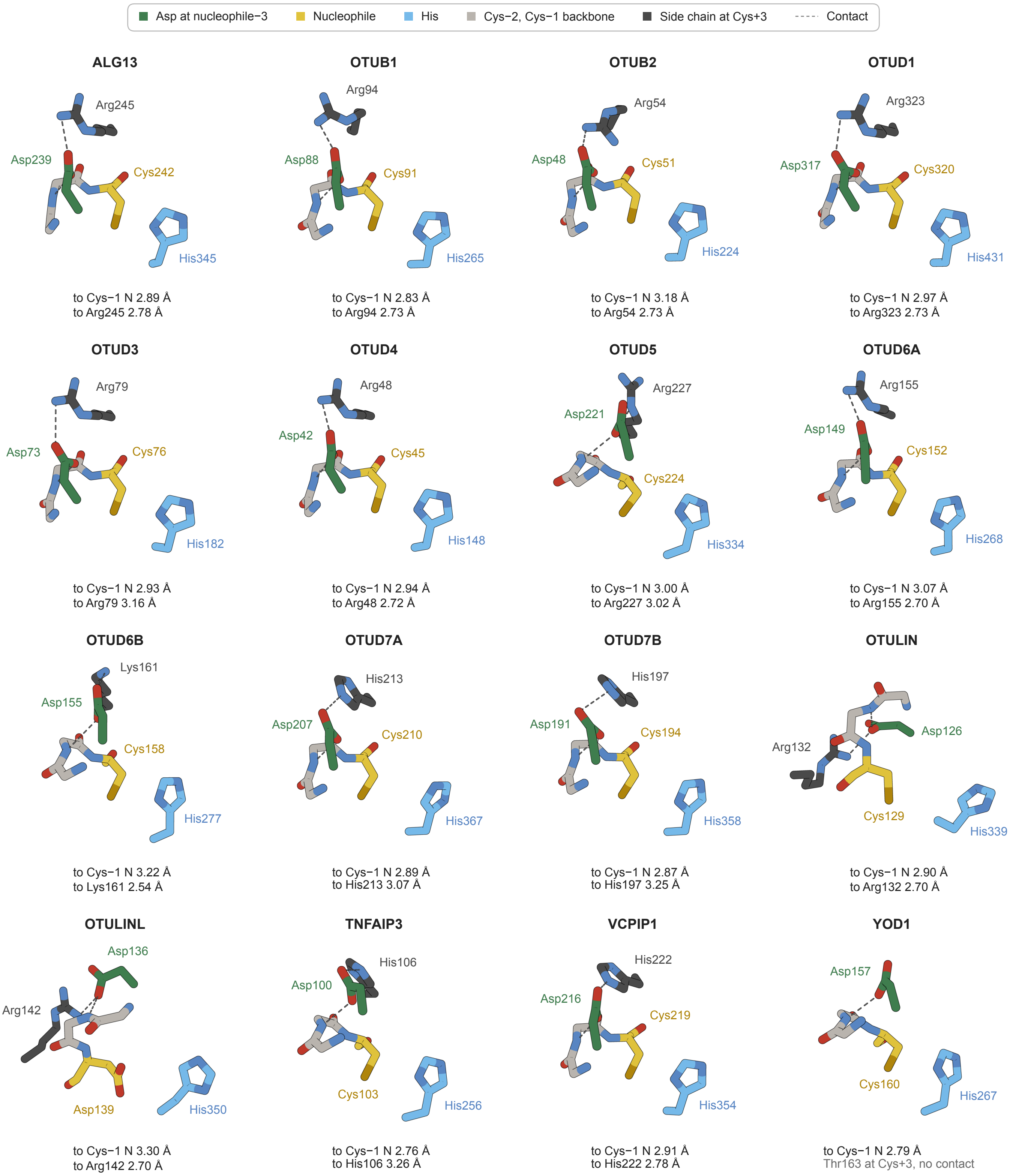


Asp at nucleophile−3
Nucleophile
His
Cys−2, Cys−1 backbone
Side chain at Cys+3
Contact

ALG13
Arg245
Asp239
Cys242
His345
to Cys−1 N 2.89 Å
to Arg245 2.78 Å

OTUB1
Arg94
Asp88
Cys91
His265
to Cys−1 N 2.83 Å
to Arg94 2.73 Å

OTUB2
Arg54
Asp48
Cys51
His224
to Cys−1 N 3.18 Å
to Arg54 2.73 Å

OTUD1
Arg323
Asp317
Cys320
His431
to Cys−1 N 2.97 Å
to Arg323 2.73 Å

OTUD3
Arg79
Asp73
Cys76
His182
to Cys−1 N 2.93 Å
to Arg79 3.16 Å

OTUD4
Arg48
Asp42
Cys45
His148
to Cys−1 N 2.94 Å
to Arg48 2.72 Å

OTUD5
Arg227
Asp221
Cys224
His334
to Cys−1 N 3.00 Å
to Arg227 3.02 Å

OTUD6A
Arg155
Asp149
Cys152
His268
to Cys−1 N 3.07 Å
to Arg155 2.70 Å

OTUD6B
Lys161
Asp155
Cys158
His277
to Cys−1 N 3.22 Å
to Lys161 2.54 Å

OTUD7A
His213
Asp207
Cys210
His367
to Cys−1 N 2.89 Å
to His213 3.07 Å

OTUD7B
His197
Asp191
Cys194
His358
to Cys−1 N 2.87 Å
to His197 3.25 Å

OTULIN
Asp126
Arg132
Cys129
His339
to Cys−1 N 2.90 Å
to Arg132 2.70 Å

OTULINL
Asp136
Arg142
Asp139
His350
to Cys−1 N 3.30 Å
to Arg142 2.70 Å

TNFAIP3
His106
Asp100
Cys103
His256
to Cys−1 N 2.76 Å
to His106 3.26 Å

VCPIP1
His222
Asp216
Cys219
His354
to Cys−1 N 2.91 Å
to His222 2.78 Å

YOD1
Asp157
Cys160
His267
to Cys−1 N 2.79 Å
Thr163 at Cys+3, no contact

### Figure S18

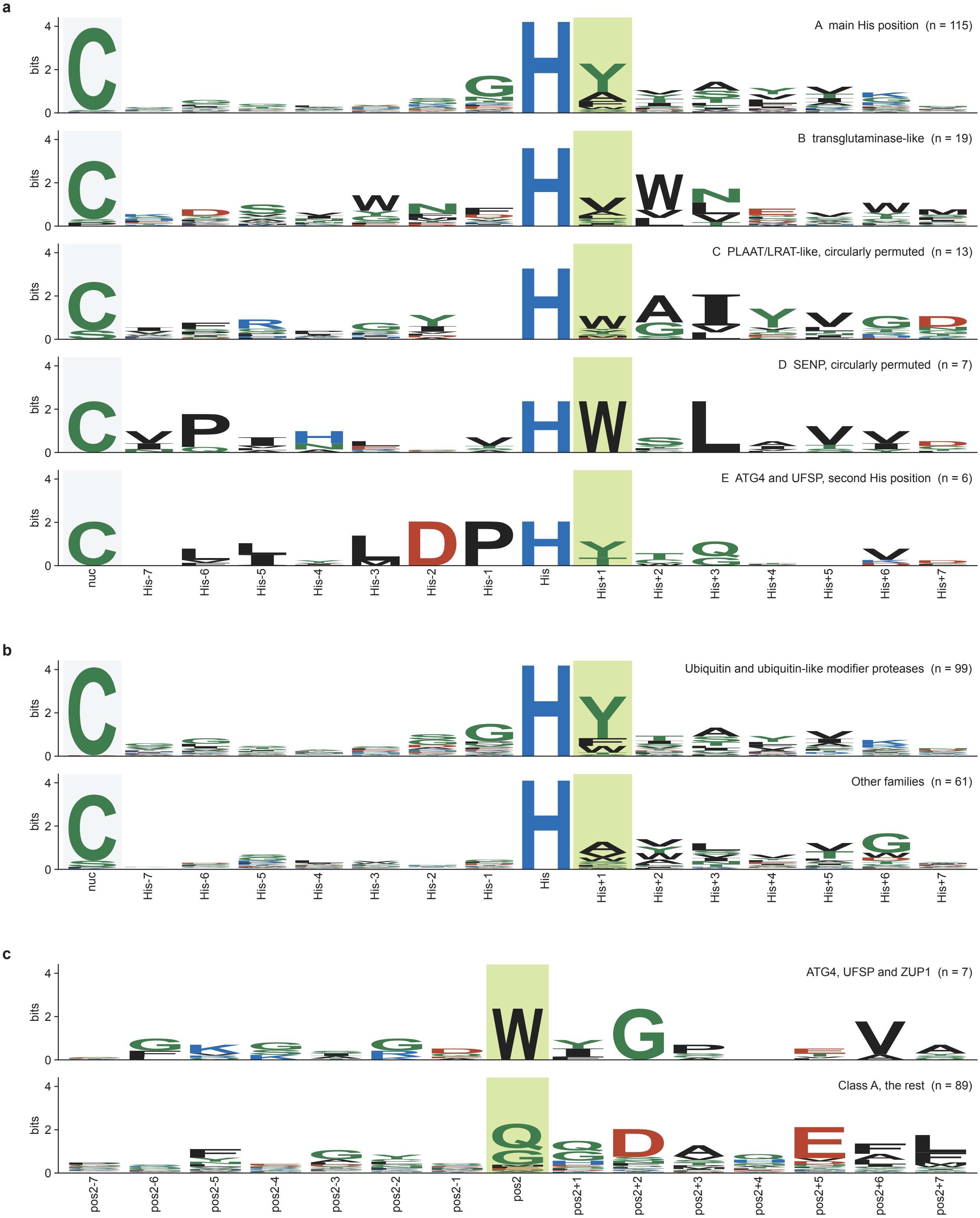


a
A main His position (n = 115)
B transglutaminase-like (n = 19)
C PLAAT/LRAT-like, circularly permuted (n = 13)
D SENP, circularly permuted (n = 7)
E ATG4 and UFSP, second His position (n = 6)
bits
0 2 4
nuc
His-7
His-6
His-5
His-4
His-3
His-2
His-1
His
His+1
His+2
His+3
His+4
His+5
His+6
His+7
b
Ubiquitin and ubiquitin-like modifier proteases (n = 99)
Other families (n = 61)
bits
0 2 4
nuc
His-7
His-6
His-5
His-4
His-3
His-2
His-1
His
His+1
His+2
His+3
His+4
His+5
His+6
His+7
c
ATG4, UFSP and ZUP1 (n = 7)
Class A, the rest (n = 89)
bits
0 2 4
pos2-7
pos2-6
pos2-5
pos2-4
pos2-3
pos2-2
pos2-1
pos2
pos2+1
pos2+2
pos2+3
pos2+4
pos2+5
pos2+6
pos2+7

### Figure S19

| Family | | Gatekeeper position 1 | Gatekeeper position 2 | Cleaves Ub or Ub-like modifier |
|---|---|---|---|---|
| | | -4 … +4 | -4 … +4 | |
| USP<br>pos 1 56/56<br>pos 2 55/56 | | 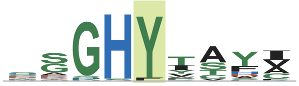  | 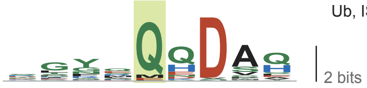  | Ub, ISG15 (Gly-Gly) |
| OTU<br>pos 1 18/18<br>pos 2 1/18 + 17 2nd step | ALG13 | S S G H Y D S V Y | D P K E S A G Q L | Ub (Gly-Gly) |
| | OTUB1 | R P G H Y D I L Y | P M C K E S D H I | |
| | OTUB2 | K T S H Y N I L Y | P M A T E C D H I | |
| | OTUD1 | S N G H Y D A V F | Q D G A W A G Y P | |
| | OTUD3 | Y G E H Y D S V R | K P G T F A G N D | |
| | OTUD4 | N G N H Y D I V Y | N P Q E W V G Q V | |
| | OTUD5 | R N I H Y N S V V | K N N C H G N H I | |
| | OTUD6A | L G E H Y N S V T | R T T A W G G Q L | |
| | OTUD6B | L G E H Y N S V T | N T A A W G G Q L | |
| | OTUD7A | D Q A H F S A L V | P V Y E S L E E F | |
| | OTUD7B | D Q A H F S A L V | P V Y E S L E E F | |
| | OTULIN | D D R H Y N I P V | G H T G G L E Q V | |
| | OTULINL | N D R H Y H I P V | G D T C G L E Q I | |
| | TNFAIP3 | D S H H F V P L V | L Q Y N S L E E I | |
| | VCPIP1 | G R N H Y I P L V | G V P L G L R N I | |
| | VRTN | R H Q Y F A P V V | F P S S F S N V W | |
| | YOD1 | D G I H Y D P L Q | R D D T W G G A I | |
| | ZRANB1 | T R G H F S A L V | Q P G A S L E Q T | |
| Josephin<br>pos 1 4/4<br>pos 2 4/4 | ATXN3 | Y K E H W F T V R | D D S G F F S I Q | Ub (Gly-Gly) |
| | ATXN3L | Y K Q H W F T I R | D D T G F F S I Q | |
| | JOSD1 | K R Q H W I C V R | L G N G N Y D V N | |
| | JOSD2 | R R R H W V A L R | L G T G N Y D V N | |
| UCH<br>pos 1 4/4<br>pos 2 not placed | BAP1 | E A F H F V S Y V | not placed | Ub (Gly-Gly) |
| | UCHL1 | V N F H F I L F N | | |
| | UCHL3 | V D L H F I A L V | | |
| | UCHL5 | D A F H F V S Y V | | |
| MINDY1/2<br>pos 1 2/2<br>pos 2 2/2 | MINDY1 | R N N H F S T M T | K L A T G L D V N | Ub (Gly-Gly) |
| | MINDY2 | R N N H F S T M T | K L Q T G L D V N | |
| MINDY3/4<br>pos 1 3/3<br>pos 2 2/3 2nd step | MINDY3 | S E T H L T V F F | P V Y G H G S Q S | Ub (Gly-Gly) |
| | MINDY4 | S E S H F S I L F | G A H G Y C T Q E | |
| | MINDY4B | I N G N Y S I L F | | |
| C39-like<br>pos 1 3/3<br>pos 2 3/3 | ACTMAP | H K A H W A V S A | T A Q G E M F S V | no (ACTMAP: actin Ac-Met1) |
| | BIVM | C Q N H Y F C P I | D I R F G P F T G | |
| | GUCD1 | Y Q G H F I V L R | Q L T R S I W T I | |
| ZUP1<br>pos 1 1/1<br>pos 2 1/1 | ZUP1 | H Q G H S R T V I | G T K A W I G A C | Ub (Gly-Gly) |
| UFSP<br>pos 1 2/2<br>pos 2 2/2 | UFSP1 | A D A R S K A L L | G S R D W I G C V | UFM1 (Val-Gly) |
| | UFSP2 | G G V L A H T I L | G S R Q W I G S I | |
| ATG4<br>pos 1 4/4<br>pos 2 4/4 | ATG4A | K P N N A Y Y F I | S I G E W F G P N | LC3B (Phe-Gly) |
| | ATG4B | K P N S A H Y F I | S I G Q W Y G P N | |
| | ATG4C | K P K Q S Y Y F A | K A G D W Y G P A | |
| | ATG4D | K P R H S L Y F I | K A G D W Y G P S | |
| SENP<br>pos 1 7/7 by His+1<br>pos 2 not placed | SENP1 | L G V H W C L A V | not placed | SUMO, NEDD8 (Gly-Gly) |
| | SENP2 | R K V H W S L V V | | |
| | SENP3 | L E V H W S L I S | | |
| | SENP5 | L E V H W S L I T | | |
| | SENP6 | E A A H W F L A V | | |
| | SENP7 | E S S H W Y L A V | | |
| | SENP8 | G G T H W S L L V | | |
| PLAAT/LRAT<br>pos 1 8/8 by His+1<br>pos 2 not placed | | 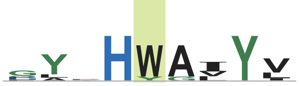  | not placed | no (not a protease) |

### Figure S20

| **Family** | | **Gatekeeper position 1** | | | | | | | | | **Gatekeeper position 2** | **Cleaves Ub or<br>Ub-like modifier** |
|---|---|---|---|---|---|---|---|---|---|---|---|---|
| | | -4 | | | | | | | | +4 | -4 +4 | |
| Calpain<br>pos 1 14/15<br>pos 2 14/15 | | 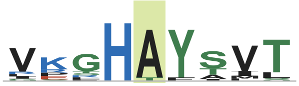 | | | | | | | | | 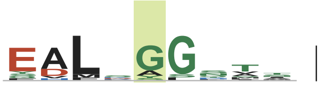 | no (diverse) |
| Cathepsin<br>pos 1 14/14<br>pos 2 14/14 | | 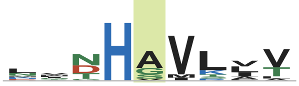 | | | | | | | | | 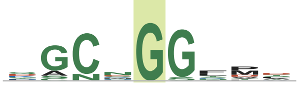 | no (diverse) |
| DESI<br>pos 1 2/2 by His+1<br>pos 2 not placed | DESI1 | G | I | W | H | T | S | I | V | V | not placed | DESI1 Ub (Gly-Gly); DESI2 ? |
| | DESI2 | G | V | F | H | S | G | I | E | V | | |
| Transglutaminase<br>pos 1 9/11 by His+1<br>pos 2 not placed | | 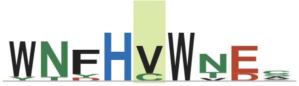 | | | | | | | | | not placed | no (not a protease) |
| NAT<br>pos 1 2/2 by His+1<br>pos 2 not placed | NAT1 | G | M | I | H | L | L | L | Q | V | not placed | no (not a protease) |
| | NAT2 | G | M | V | H | L | L | L | Q | V | | |
| VASH<br>pos 1 2/2 by His+1<br>pos 2 not placed | VASH1 | Y | F | R | H | I | V | L | G | V | not placed | no (tubulin C-terminal Tyr) |
| | VASH2 | Y | F | H | H | V | V | L | G | I | | |
| MKRN2OS/TMEM222<br>pos 1 2/2 by His+1<br>pos 2 not placed | MKRN2OS | S | D | L | H | V | G | I | T | N | not placed | none known |
| | TMEM222 | I | I | G | H | M | G | I | C | T | | |
| CDCC<br>pos 1 2/4 by His+1<br>pos 2 not placed | CEP76 | G | V | P | H | A | W | V | M | T | not placed | none known |
| | DRC7 | | | V | H | S | W | V | L | V | | |
| Other<br>pos 1 4/4 by His+1<br>pos 2 not placed | CLN5 | K | I | M | H | D | A | I | G | F | not placed | none known |
| | KY | E | F | D | H | A | W | N | A | V | | |
| | MEN1 | S | E | D | H | A | W | V | V | F | | |
| | NTAQ1 | W | D | Y | H | V | V | L | L | H | | |
| Unassigned<br>pos 1 1/2 by His+1<br>pos 2 not placed | FBXO21 | F | P | S | H | F | L | L | R | W | not placed | none known |

No catalytic His, placed at neither position: ADGB (Calpain), ARMC3 (Unassigned), CC2D2A (CDCC), CC2D2B (CDCC), EPB42 (Transglutaminase), XPC (Transglutaminase)

### Figure S21

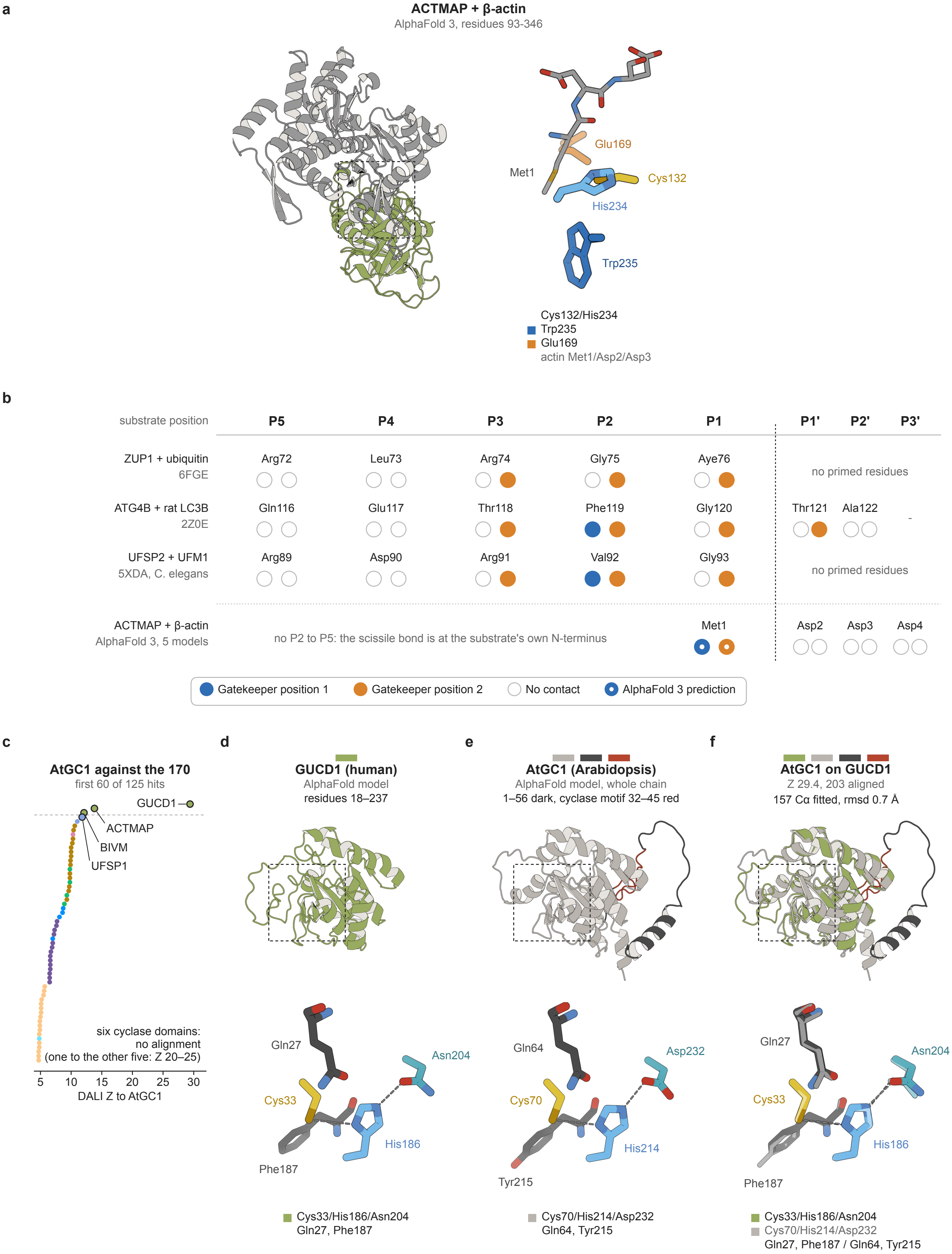

a
ACTMAP + β-actin
AlphaFold 3, residues 93-346
Glu169
Met1
Cys132
His234
Trp235
Cys132/His234
Trp235
Glu169
actin Met1/Asp2/Asp3
b
substrate position
P5
P4
P3
P2
P1
P1'
P2'
P3'
ZUP1 + ubiquitin
6FGE
Arg72
Leu73
Arg74
Gly75
Aye76
no primed residues
ATG4B + rat LC3B
2Z0E
Gln116
Glu117
Thr118
Phe119
Gly120
Thr121
Ala122
-
UFSP2 + UFM1
5XDA, C. elegans
Arg89
Asp90
Arg91
Val92
Gly93
no primed residues
ACTMAP + β-actin
AlphaFold 3, 5 models
no P2 to P5: the scissile bond is at the substrate's own N-terminus
Met1
Asp2
Asp3
Asp4
Gatekeeper position 1
Gatekeeper position 2
No contact
AlphaFold 3 prediction
c
AtGC1 against the 170
first 60 of 125 hits
GUCD1
ACTMAP
BIVM
UFSP1
six cyclase domains:
no alignment
(one to the other five: Z 20–25)
5 10 15 20 25 30
DALI Z to AtGC1
d
GUCD1 (human)
AlphaFold model
residues 18–237
Gln27
Asn204
Cys33
His186
Phe187
Cys33/His186/Asn204
Gln27, Phe187
e
AtGC1 (Arabidopsis)
AlphaFold model, whole chain
1–56 dark, cyclase motif 32–45 red
Gln64
Asp232
Cys70
His214
Tyr215
Cys70/His214/Asp232
Gln64, Tyr215
f
AtGC1 on GUCD1
Z 29.4, 203 aligned
157 Cα fitted, rmsd 0.7 Å
Gln27
Asn204
Cys33
His186
Phe187
Cys33/His186/Asn204
Cys70/His214/Asp232
Gln27, Phe187 / Gln64, Tyr215

### Figure S22

#### Histidine at the base position

4 domains

**CAPN6**
on CAPN5, Z 38.3
293 aligned

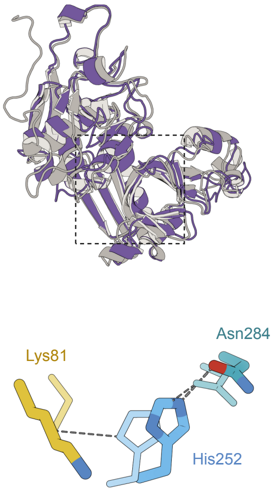


Lys81/His252/Asn284
CAPN5 Cys81/His252/Asn284
nearest Cys 11.7 Å

**OTULINL**
on OTULIN, Z 35.5
262 aligned

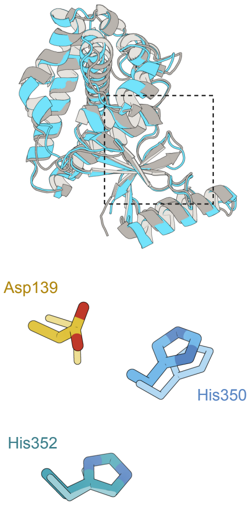


Asp139/His350/His352
OTULIN Cys129/His339/Asn341
nearest Cys 11.6 Å

**FBXO21**
on KY, Z 8.9
120 aligned

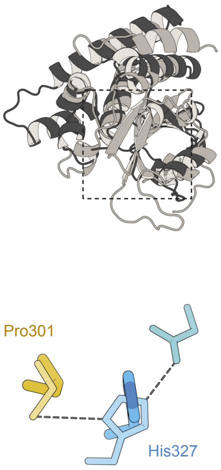


Pro301/His327/–
KY Cys225/His267/Asp282
nearest Cys 12.9 Å

**MEN1**
on KY, Z 6.4
123 aligned

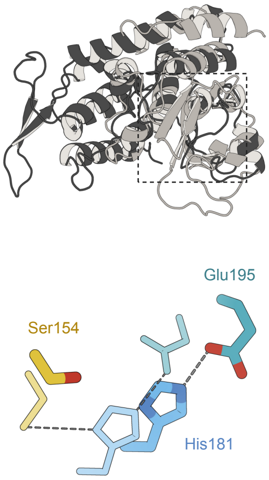


Ser154/His181/Glu195
KY Cys225/His267/Asp282
nearest Cys 14.8 Å

#### Ser or Thr at the base position

3 domains

**USP39**
on USP4, Z 35.5
301 aligned

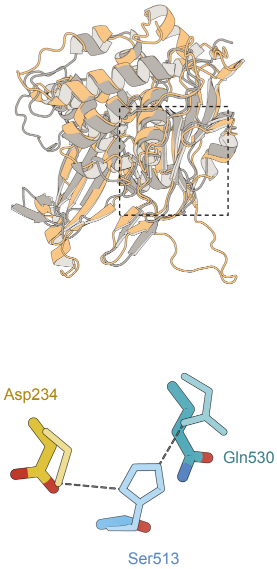


Asp234/Ser513/Gln530
USP4 Cys311/His881/Asp898
nearest Cys 16.1 Å

**PAN2**
on USP18, Z 26.5
272 aligned

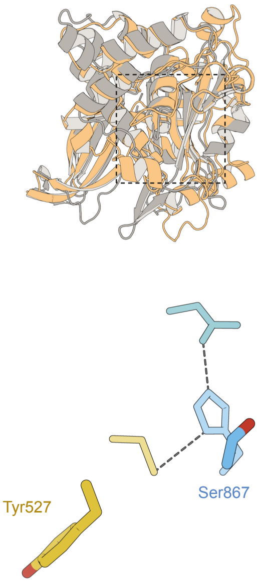


Tyr527/Ser867/–
USP18 Cys64/His318/Asn335
nearest Cys 5.0 Å

**CC2D2A**
on KY, Z 9.7
122 aligned

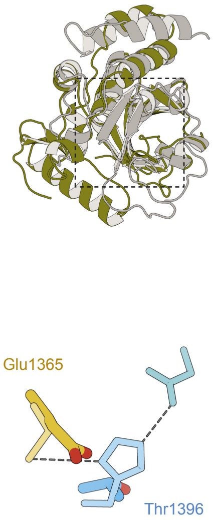


Glu1365/Thr1396/–
KY Cys225/His267/Asp282
nearest Cys 3.8 Å

### Figure S23

#### No His, Ser or Thr at the base position

6 domains

**MINDY4B**
on MINDY4, Z 47.9
341 aligned

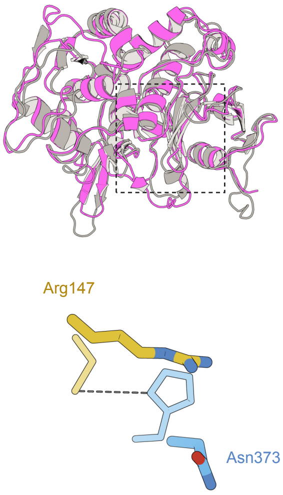


Arg147/Asn373/–
MINDY4 Cys456/His677[†]
nearest Cys 7.4 Å

**EPB42**
on TGM5, Z 32.7
288 aligned

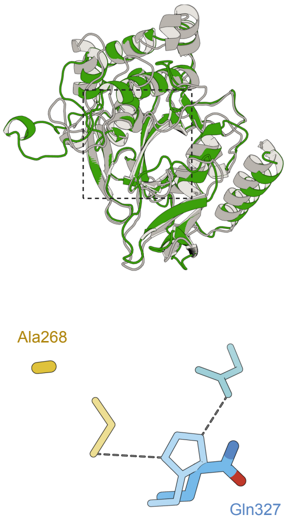


Ala268/Gln327/–
TGM5 Cys278/His337/Asp360
nearest Cys 15.4 Å

**XPC**
on NGLY1, Z 19.9
201 aligned

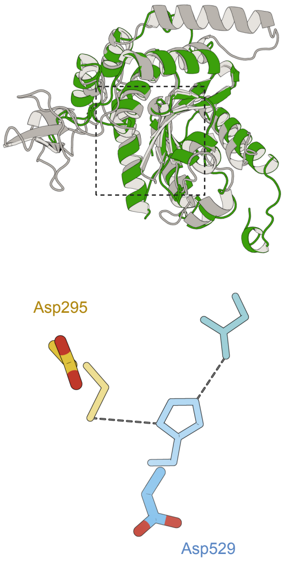


Asp295/Asp529/–
NGLY1 Cys309/His336/Asp353
nearest Cys 7.5 Å

**VRTN**
on TNFAIP3, Z 15.3
172 aligned

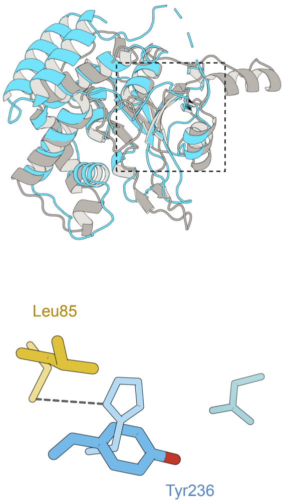


Leu85/Tyr236/–
TNFAIP3 Cys103/His256/Asp70
nearest Cys 5.8 Å

**CC2D2B**
on KY, Z 9.4
126 aligned

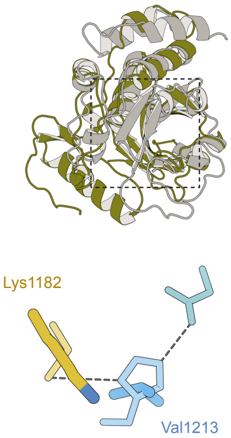


Lys1182/Val1213/–
KY Cys225/His267/Asp282
nearest Cys 8.8 Å

**ARMC3**
on KY, Z 8.8
112 aligned

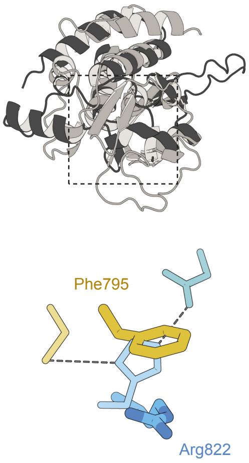


Phe795/Arg822/–
KY Cys225/His267/Asp282
nearest Cys 13.7 Å

### Figure S24

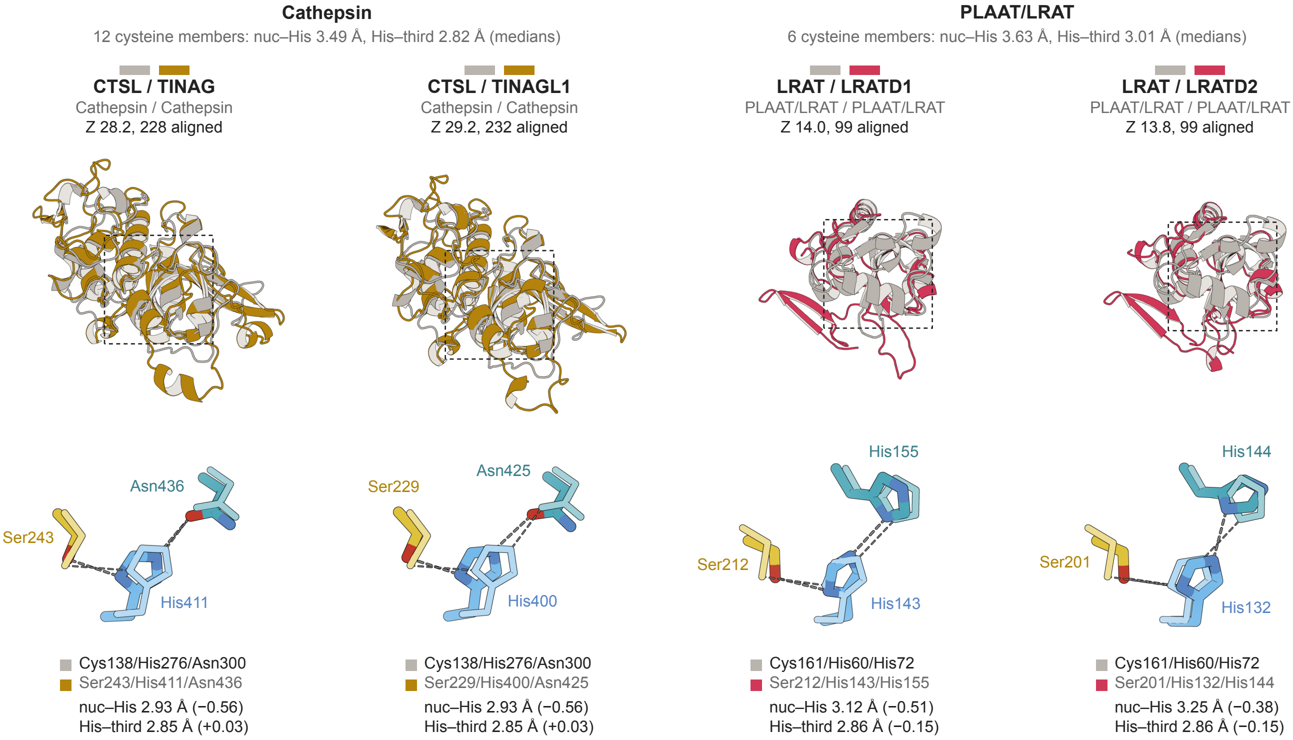

Cathepsin
12 cysteine members: nuc–His 3.49 Å, His–third 2.82 Å (medians)
CTSL / TINAG
Cathepsin / Cathepsin
Z 28.2, 228 aligned
Asn436
Ser243
His411
Cys138/His276/Asn300
Ser243/His411/Asn436
nuc–His 2.93 Å (−0.56)
His–third 2.85 Å (+0.03)
CTSL / TINAGL1
Cathepsin / Cathepsin
Z 29.2, 232 aligned
Asn425
Ser229
His400
Cys138/His276/Asn300
Ser229/His400/Asn425
nuc–His 2.93 Å (−0.56)
His–third 2.85 Å (+0.03)
PLAAT/LRAT
6 cysteine members: nuc–His 3.63 Å, His–third 3.01 Å (medians)
LRAT / LRATD1
PLAAT/LRAT / PLAAT/LRAT
Z 14.0, 99 aligned
His155
Ser212
His143
Cys161/His60/His72
Ser212/His143/His155
nuc–His 3.12 Å (−0.51)
His–third 2.86 Å (−0.15)
LRAT / LRATD2
PLAAT/LRAT / PLAAT/LRAT
Z 13.8, 99 aligned
His144
Ser201
His132
Cys161/His60/His72
Ser201/His132/His144
nuc–His 3.25 Å (−0.38)
His–third 2.86 Å (−0.15)

### Figure S25

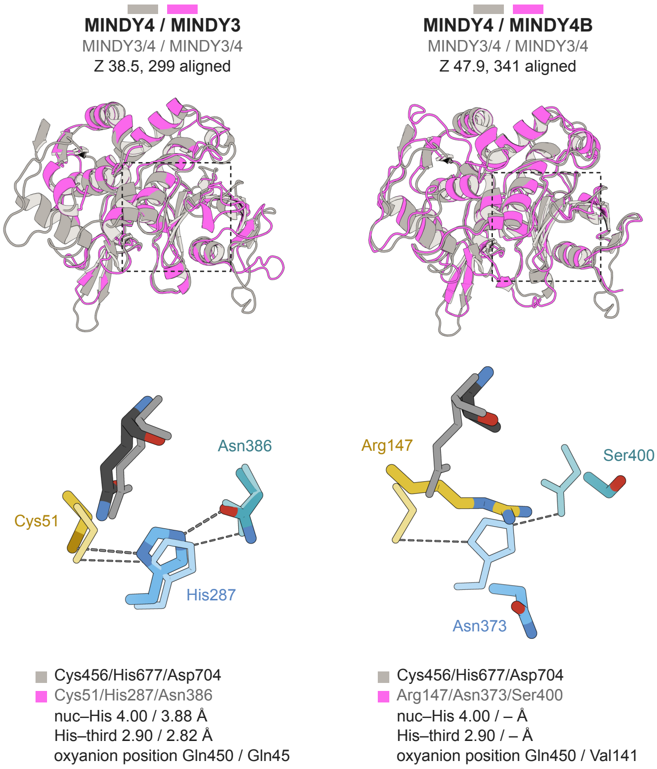

MINDY4 / MINDY3
MINDY3/4 / MINDY3/4
Z 38.5, 299 aligned
Cys51
Asn386
His287
Cys456/His677/Asp704
Cys51/His287/Asn386
nuc–His 4.00 / 3.88 Å
His–third 2.90 / 2.82 Å
oxyanion position Gln450 / Gln45
MINDY4 / MINDY4B
MINDY3/4 / MINDY3/4
Z 47.9, 341 aligned
Arg147
Ser400
Asn373
Cys456/His677/Asp704
Arg147/Asn373/Ser400
nuc–His 4.00 / – Å
His–third 2.90 / – Å
oxyanion position Gln450 / Val141

### Figure S26

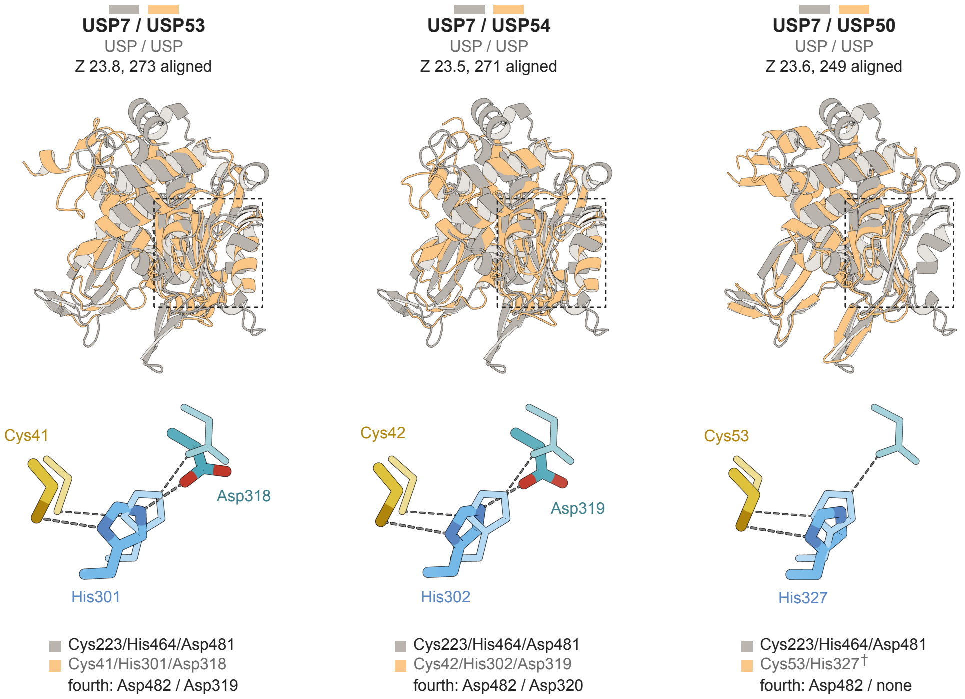


USP7 / USP53
USP / USP
Z 23.8, 273 aligned
Cys41
Asp318
His301
Cys223/His464/Asp481
Cys41/His301/Asp318
fourth: Asp482 / Asp319
USP7 / USP54
USP / USP
Z 23.5, 271 aligned
Cys42
Asp319
His302
Cys223/His464/Asp481
Cys42/His302/Asp319
fourth: Asp482 / Asp320
USP7 / USP50
USP / USP
Z 23.6, 249 aligned
Cys53
His327
Cys223/His464/Asp481
Cys53/His327†
fourth: Asp482 / none

### Figure S27

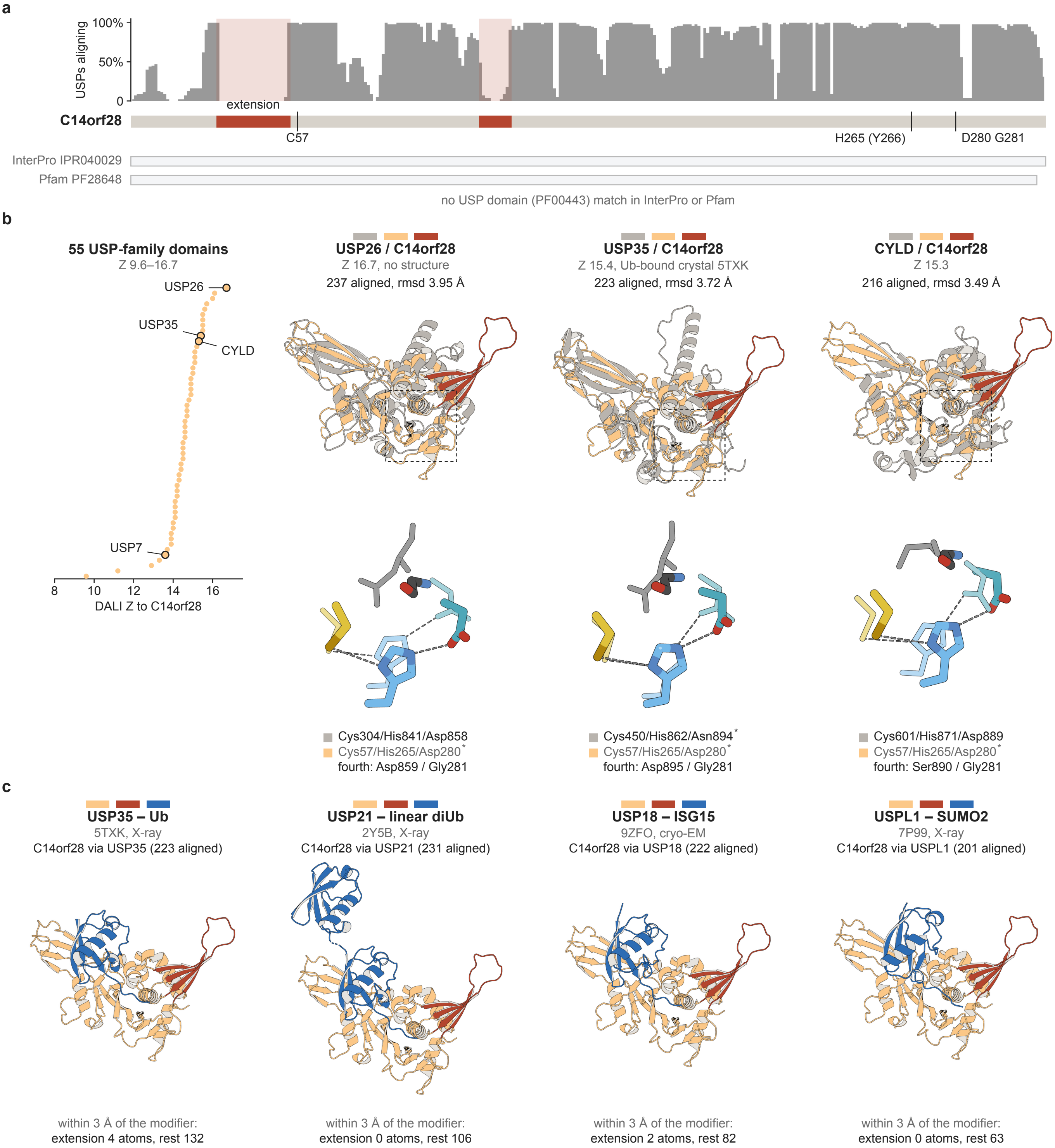


a
USPs aligning
100%
50%
0
extension
C14orf28
C57
H265 (Y266)
D280 G281
InterPro IPR040029
Pfam PF28648
no USP domain (PF00443) match in InterPro or Pfam
b
55 USP-family domains
Z 9.6–16.7
USP26
USP35
CYLD
USP7
8 10 12 14 16
DALI Z to C14orf28
USP26 / C14orf28
Z 16.7, no structure
237 aligned, rmsd 3.95 Å
Cys304/His841/Asp858
Cys57/His265/Asp280*
fourth: Asp859 / Gly281
USP35 / C14orf28
Z 15.4, Ub-bound crystal 5TXK
223 aligned, rmsd 3.72 Å
Cys450/His862/Asn894*
Cys57/His265/Asp280*
fourth: Asp895 / Gly281
CYLD / C14orf28
Z 15.3
216 aligned, rmsd 3.49 Å
Cys601/His871/Asp889
Cys57/His265/Asp280*
fourth: Ser890 / Gly281
c
USP35 – Ub
5TXK, X-ray
C14orf28 via USP35 (223 aligned)
within 3 Å of the modifier:
extension 4 atoms, rest 132
USP21 – linear diUb
2Y5B, X-ray
C14orf28 via USP21 (231 aligned)
within 3 Å of the modifier:
extension 0 atoms, rest 106
USP18 – ISG15
9ZFO, cryo-EM
C14orf28 via USP18 (222 aligned)
within 3 Å of the modifier:
extension 2 atoms, rest 82
USPL1 – SUMO2
7P99, X-ray
C14orf28 via USPL1 (201 aligned)
within 3 Å of the modifier:
extension 0 atoms, rest 63

### Figure S28

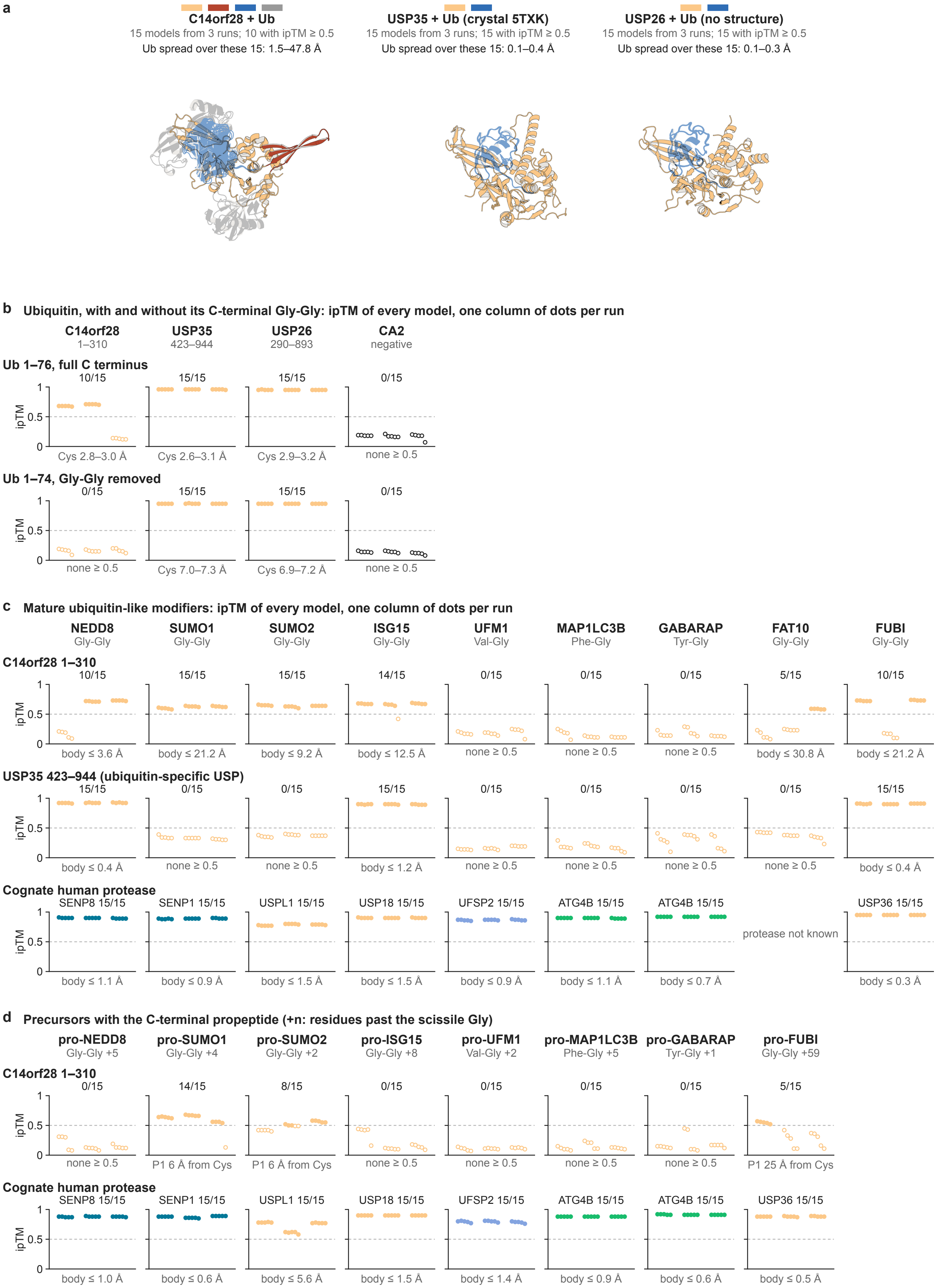

a
C14orf28 + Ub
15 models from 3 runs; 10 with ipTM ≥ 0.5
Ub spread over these 15: 1.5–47.8 Å
USP35 + Ub (crystal 5TXK)
15 models from 3 runs; 15 with ipTM ≥ 0.5
Ub spread over these 15: 0.1–0.4 Å
USP26 + Ub (no structure)
15 models from 3 runs; 15 with ipTM ≥ 0.5
Ub spread over these 15: 0.1–0.3 Å

b Ubiquitin, with and without its C-terminal Gly-Gly: ipTM of every model, one column of dots per run
C14orf28 1–310
USP35 423–944
USP26 290–893
CA2 negative
Ub 1–76, full C terminus
ipTM
1
0.5
0
10/15 Cys 2.8–3.0 Å
15/15 Cys 2.6–3.1 Å
15/15 Cys 2.9–3.2 Å
0/15 none ≥ 0.5
Ub 1–74, Gly-Gly removed
ipTM
1
0.5
0
0/15 none ≥ 0.5
15/15 Cys 7.0–7.3 Å
15/15 Cys 6.9–7.2 Å
0/15 none ≥ 0.5

c Mature ubiquitin-like modifiers: ipTM of every model, one column of dots per run
NEDD8 Gly-Gly
SUMO1 Gly-Gly
SUMO2 Gly-Gly
ISG15 Gly-Gly
UFM1 Val-Gly
MAP1LC3B Phe-Gly
GABARAP Tyr-Gly
FAT10 Gly-Gly
FUBI Gly-Gly
C14orf28 1–310
ipTM
1
0.5
0
10/15 body ≤ 3.6 Å
15/15 body ≤ 21.2 Å
15/15 body ≤ 9.2 Å
14/15 body ≤ 12.5 Å
0/15 none ≥ 0.5
0/15 none ≥ 0.5
0/15 none ≥ 0.5
5/15 body ≤ 30.8 Å
10/15 body ≤ 21.2 Å
USP35 423–944 (ubiquitin-specific USP)
ipTM
1
0.5
0
15/15 body ≤ 0.4 Å
0/15 none ≥ 0.5
0/15 none ≥ 0.5
15/15 body ≤ 1.2 Å
0/15 none ≥ 0.5
0/15 none ≥ 0.5
0/15 none ≥ 0.5
0/15 none ≥ 0.5
15/15 body ≤ 0.4 Å
Cognate human protease
ipTM
1
0.5
0
SENP8 15/15 body ≤ 1.1 Å
SENP1 15/15 body ≤ 0.9 Å
USPL1 15/15 body ≤ 1.5 Å
USP18 15/15 body ≤ 1.5 Å
UFSP2 15/15 body ≤ 0.9 Å
ATG4B 15/15 body ≤ 1.1 Å
ATG4B 15/15 body ≤ 0.7 Å
protease not known
USP36 15/15 body ≤ 0.3 Å

d Precursors with the C-terminal propeptide (+n: residues past the scissile Gly)
pro-NEDD8 Gly-Gly +5
pro-SUMO1 Gly-Gly +4
pro-SUMO2 Gly-Gly +2
pro-ISG15 Gly-Gly +8
pro-UFM1 Val-Gly +2
pro-MAP1LC3B Phe-Gly +5
pro-GABARAP Tyr-Gly +1
pro-FUBI Gly-Gly +59
C14orf28 1–310
ipTM
1
0.5
0
0/15 none ≥ 0.5
14/15 P1 6 Å from Cys
8/15 P1 6 Å from Cys
0/15 none ≥ 0.5
0/15 none ≥ 0.5
0/15 none ≥ 0.5
0/15 none ≥ 0.5
5/15 P1 25 Å from Cys
Cognate human protease
ipTM
1
0.5
0
SENP8 15/15 body ≤ 1.0 Å
SENP1 15/15 body ≤ 0.6 Å
USPL1 15/15 body ≤ 5.6 Å
USP18 15/15 body ≤ 1.5 Å
UFSP2 15/15 body ≤ 1.4 Å
ATG4B 15/15 body ≤ 0.9 Å
ATG4B 15/15 body ≤ 0.6 Å
USP36 15/15 body ≤ 0.5 Å

### Figure S29

**a** **Human proteins whose mature chain ends Gly-Gly: outside the ubiquitin fold (first three) and beta-grasp sulfur carriers**

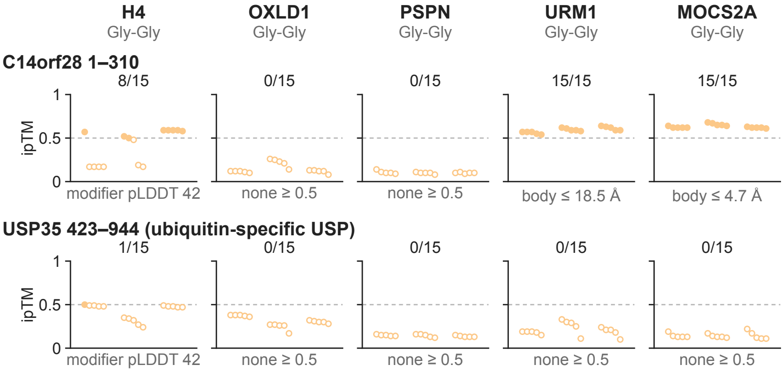

### Figure S30

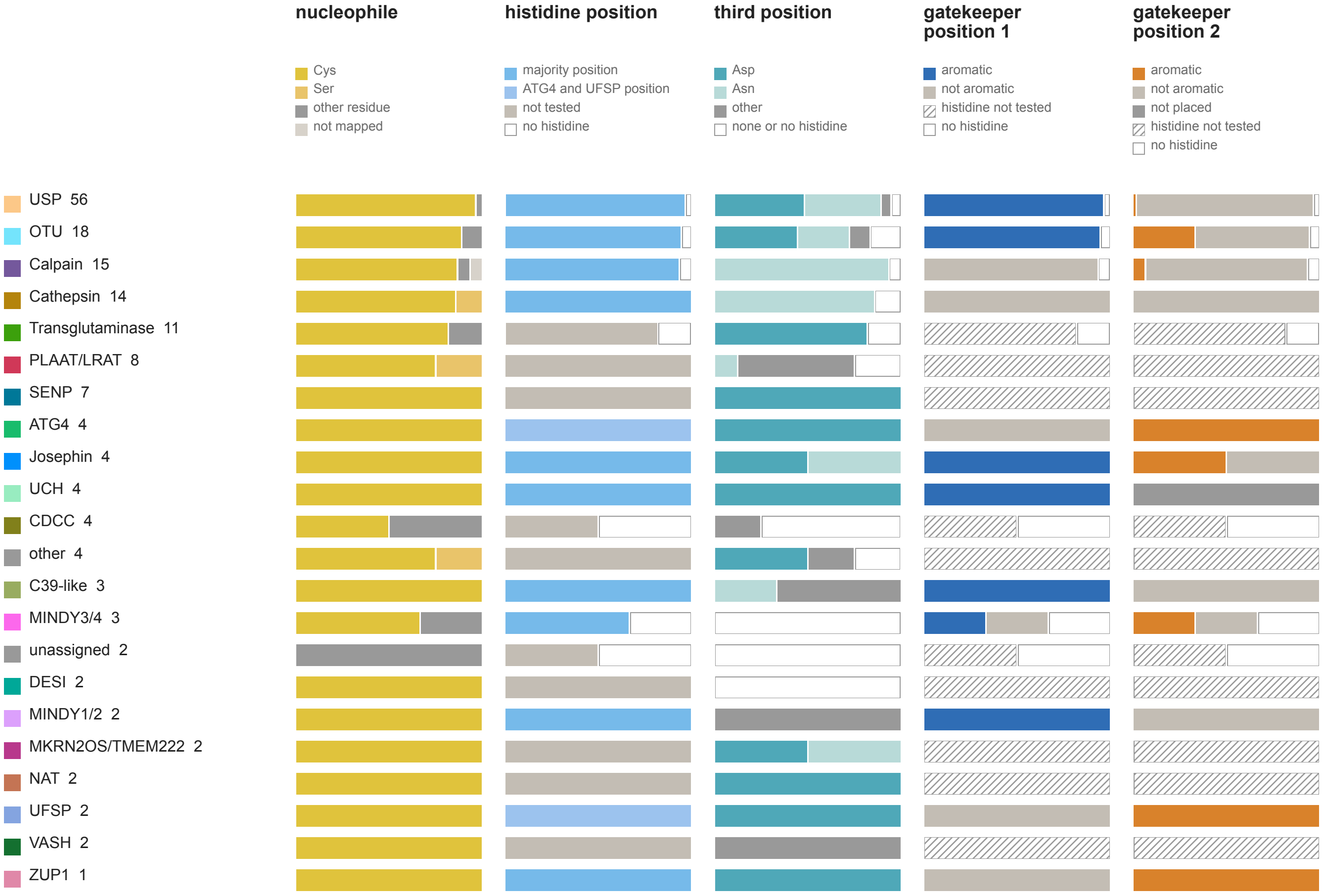

nucleophile
Cys
Ser
other residue
not mapped
histidine position
majority position
ATG4 and UFSP position
not tested
no histidine
third position
Asp
Asn
other
none or no histidine
gatekeeper position 1
aromatic
not aromatic
histidine not tested
no histidine
gatekeeper position 2
aromatic
not aromatic
not placed
histidine not tested
no histidine
USP 56
OTU 18
Calpain 15
Cathepsin 14
Transglutaminase 11
PLAAT/LRAT 8
SENP 7
ATG4 4
Josephin 4
UCH 4
CDCC 4
other 4
C39-like 3
MINDY3/4 3
unassigned 2
DESI 2
MINDY1/2 2
MKRN2OS/TMEM222 2
NAT 2
UFSP 2
VASH 2
ZUP1 1
